# L++: A Language for Programming Life

**DOI:** 10.64898/2026.11.25.769129

**Authors:** Donghoon M. Lee, Chanhee Park, Ronnin Padilla, Daehwan Kim

## Abstract

Living systems run on a code written in DNA or RNA, but expressing that code as a model that scientists can write, run and read remains difficult. We present L++, a holistic programming language in which life can be described, simulated and, beyond that, designed; its nouns are biological, and people and AI systems can both write it. Molecules, reactions, compartments, cells, organs and populations are written directly and nest by containment, so one grammar spans a reaction and the population around it. Quantities carry units, objects take places in space, and values can be set in time. Named kinetic parameters select one family of rate laws, from mass action to cooperative enzyme kinetics, and a few operators write complexes, states and gene products in one line. Modules compose by import, and a process can be written by its inputs, outputs and rate before its mechanism is known; the aim is that one description can model an organism or design one. `lppc` compiles a program and `lpps` runs it, and a run repeats exactly with the same build, options and seed. Ten programs written with an AI assistant, from an enzyme in a tube to a lake ecosystem and a drug therapy from molecule to patient, show the language across levels of biological organization, and a genome-scale virtual *Escherichia coli*, reported separately, shows it holds a whole organism. Our ultimate goal is the Human Code: the human, from molecules to the whole body, written in L++ as a mechanistic model that runs.

## Introduction

Every living system runs on a code. The information that builds and operates a cell is written in DNA, transcribed and translated, and executed by the chemistry of the cell. Biology has read that code at genome scale for two decades; writing it as a model that runs, and reading back what the living system does, is still difficult. A biologist reasons in species, reactions, compartments and organisms; a simulator consumes coupled rate equations. Bridging the two by hand is slow and error-prone, and the mapping is usually discarded once the equations are written, leaving models that are hard to read, review or reuse.

If a living system can be written down faithfully and run forward in time, then in principle its behavior can be predicted: how it grows, how it responds to a mutation, a drug or a changed environment, and where it fails. Prediction of this kind is what a language for life would provide, in the way that writing a circuit in Verilog lets an engineer simulate it before any silicon is cut.

Every mature engineering discipline rests on a language tuned to its domain: programmers use C and Python, circuit designers use Verilog. Biology has partial analogues. Rule-based modeling languages such as BioNetGen [1, 2] and Kappa [3], and process algebras such as Bio-PEPA [4], describe how molecular agents interact; Python- and text-based tools such as PySB [5], Antimony [6], libRoadRunner [7] and Tellurium [8] make biochemical models easier to write and run; and genetic-circuit compilers such as Cello [9] translate logic into DNA. Community standards support tool-independent exchange: the Systems Biology Markup Language (SBML) [10] and CellML [11] of models, the Systems Biology Graphical Notation [12] of network diagrams, and BioPAX [13] of pathway data. These tools are valuable, yet they either borrow syntax from other disciplines, which keeps them out of reach of biologists without programming experience, or, like SBML, are written by software and hard for people to read.

At the other extreme, whole-cell models such as the *Mycoplasma genitalium* reconstruction [14, 15], a large-scale mechanistic *E. coli* model [16] and the JCVI-syn3A minimal cell [17], itself built on chemically synthesized and minimized bacterial genomes [18, 19], showed that integrated, multi-process simulation of a cell is feasible, a long-standing goal of systems biology [20]; multicellular efforts such as the OpenWorm [21] and Blue Brain [22, 23] projects have worked toward the same for an animal and for brain tissue. General simulation environments (E-CELL [24], the Virtual Cell [25], COPASI [26] and spatial simulators such as Smoldyn [27] and MCell [28]) supply much of the numerical machinery, and the principles, methods and uses of whole-cell modeling are increasingly set out [29, 30, 31]. Each of these models still required a team to write both the biology and the simulation software largely from scratch, in a format where biological content is intermingled with computation, so the result was slow to build, hard to scale and modifiable by few.

Two developments make a biology-native language timely. Regulators and funders are moving toward human-relevant, non-animal methods: after the FDA Modernization Act 2.0 [32], the U.S. Food and Drug Administration published a roadmap to reduce animal testing in 2025 [33], the National Institutes of Health announced that it would prioritize human-based research technologies [34], and the UK government released a strategy to replace animals in science [35], each of which lists computational (*in silico*) models among the non-animal methods it promotes. At the same time machine learning has advanced from deep learning [36] and protein-structure prediction [37, 38, 39] to genome-scale sequence models [40] and single-cell foundation models [41, 42], and proposals to build AI virtual cells and atlas-based foundation models of biology have followed [43, 44]. Data-driven models remain hard to validate: in one benchmark, seven deep-learning models for predicting the transcriptional effects of genetic perturbations did not outperform deliberately simple linear baselines [45]. A dynamic, mechanistic model of a living system gives such models a standard to be compared with.

Software offers an analogy. A network trained only on a program’s inputs and outputs can approximate the program, but it is hard to make it reproduce the program’s behavior in every case, and it cannot be read or edited as the program can. An AI system that writes the program’s code, which a compiler checks and a computer runs, yields a program that can be read, tested and changed. Living systems may allow the same choice. A virtual organism can be learned from biological inputs and outputs, or an AI system can write the organism’s mechanism as code, compile it and compare its runs with measurements; the second may prove the more reliable and efficient strategy, and it needs a language in which that code can be written.

We present L++, a programming language for living systems. Its primitives are biological: molecules, reactions, compartments, cells, organs and populations are first-class constructs, written in a hierarchical form that people and AI systems can both read and write, and compiled to an executable model. The name follows C++, with the L for life. L++ is meant to be written once and used in three ways on the same description (Figure 1). An existing organism is modeled: its molecules, reactions and compartments are written in L++ and compiled to a virtual organism that runs *in silico* and reproduces how the real organism grows and responds. A new organism is programmed: the same constructs express a design that does not yet exist, and the virtual world becomes a test bench where an edit, a dose or a condition is tried before any bench work. A design that passes those tests is then to be realized in a living cell by compiling the same description to DNA (Life Realization in Figure 1). This paper describes the first branch, Life Virtualization: the language, its compiler `lppc` and its simulator `lpps`.

**Figure 1.**
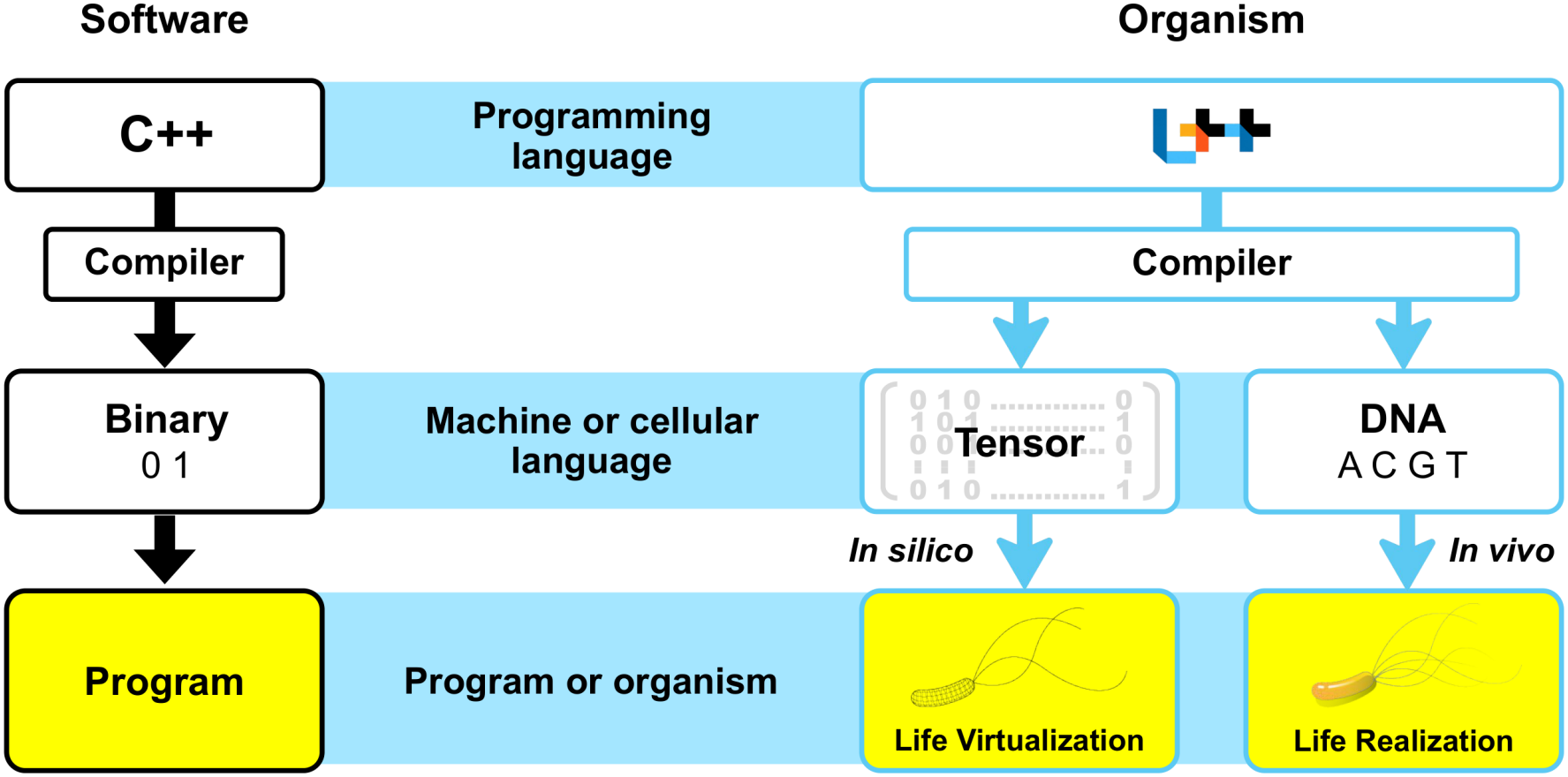
Biology as programming. Just as C++ is compiled to binary that runs as a program, L++ is compiled for *in silico* simulation (Life Virtualization), drawn here as a tensor: `lppc` 1.0.0 emits generated C++ and data files, which the simulator `lpps` runs. Compiling L++ to DNA for *in vivo* construction (Life Realization) is a goal of the design, and the Life Design Platform is to be the union of the two, sharing one source language. This paper describes the virtualization branch.

L++ addresses the levels at which life is organized and engineered, from molecules to populations and ecosystems, and builds on established physical law below them without re-deriving it (Figure 2). Many notations focus on one or two of these levels and describe chemistry, in which a cell, an organ or a population enters a model as one more species. We show that L++ writes each level with its own objects, in ten programs that run from an enzyme in a tube to a lake ecosystem and a drug therapy that spans molecule to patient, and that the same language holds a genome-scale virtual *Escherichia coli*, reported in a companion manuscript [46].

**Figure 2.**
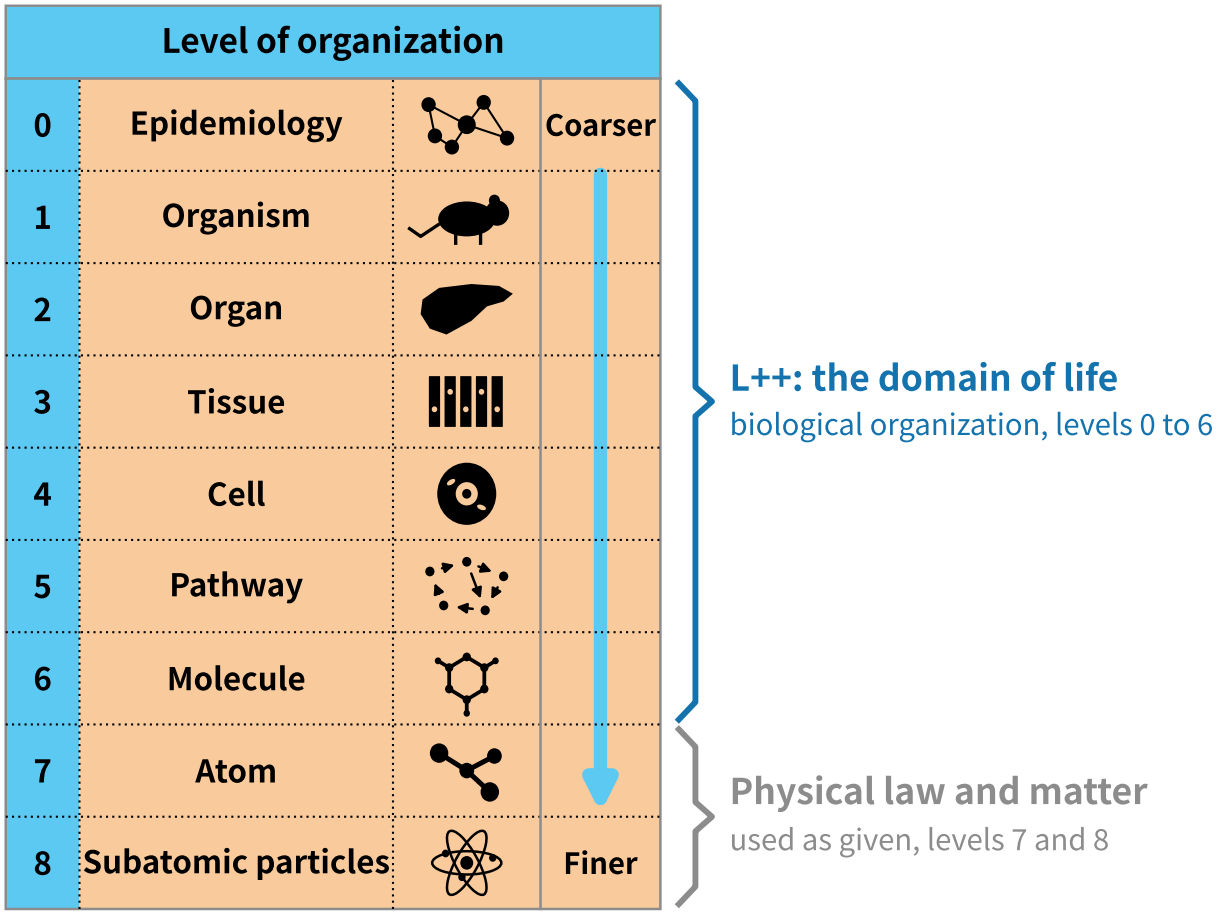
Levels of organization of a virtual organism, and where L++ sits. L++ expresses the levels at which life is organized and engineered: epidemiology (level 0), organism, organ, tissue, cell, pathway and molecule (level 6). Atoms and subatomic particles (levels 7 and 8) are governed by established physical law; L++ uses that law and matter as given and describes life on top of them, and is meant to design it there. The arrow runs from coarser to finer organization; these levels are distinct from the resolution level that sets the tick of `lpps`. Our virtual organisms are built at the molecular level (6) and resolve upward as a question requires.

## Results

### A language whose nouns are biological

Living systems share three structural properties with engineered ones that make a programming language a good fit: modularity (reusable building blocks), orthogonality (independent processes that combine) and hierarchy (organization across nested scales). These recur in biological circuits, which are built from a few recurring network motifs [47], and in the engineering of biology, which builds on standard parts and an abstraction hierarchy [48], and they shape four commitments in L++.

#### Decouple biology from engineering

L++ exposes one biology-centered interface and keeps simulation mechanics separate: a biologist defines and refines a model directly, while the toolchain owns integration, performance and hardware. A model then grows by tested additions, with new rules added, unit-tested layer by layer and reused across applications.

#### Interface before implementation

A good programming language lets one complete the system one means to build concisely, clearly, unambiguously and efficiently. It does so by keeping the interface, what a part does, apart from the implementation, how the part does it (Figure 3). A remote control exposes buttons and hides its circuitry, and a programmer writes `int a = 101 + 3;` while an adder circuit carries out the binary arithmetic. In L++ a modeler states a behavior without prescribing its mechanism: one line states that carbonic anhydrase converts CO_2_ to bicarbonate with a turnover `k`, and the enzyme’s amino acid sequence, structure, gene and promoter, its implementation, are added when a question needs them.

**Figure 3.**
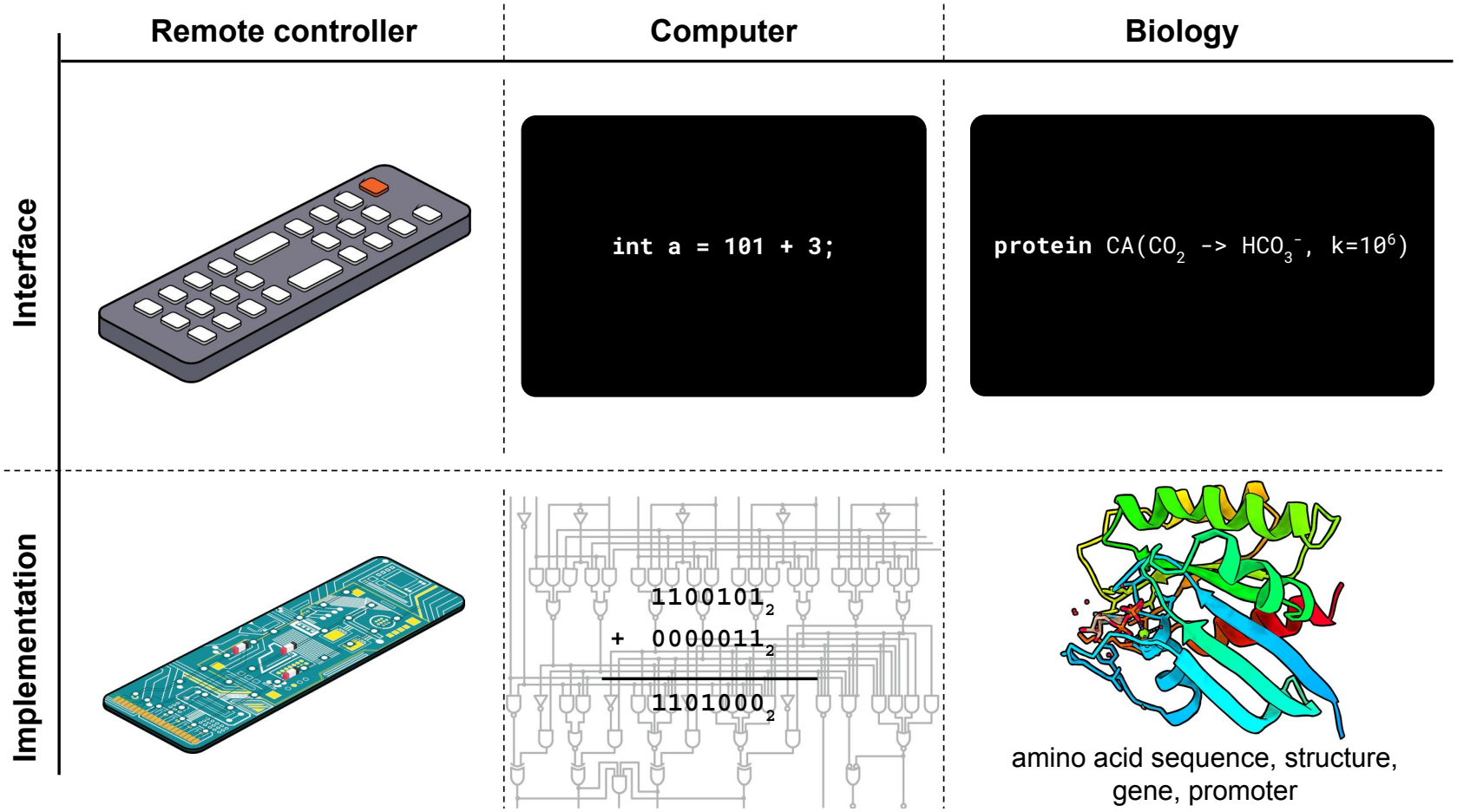
Interface and implementation. A remote control, a computer and a cell each keep what a user presses or writes (top) apart from what carries it out (bottom): buttons and the circuit board behind them; the line `int a = 101 + 3;` and the adder that computes it in binary; and an L++ line stating that carbonic anhydrase (CA) converts CO_2_ to bicarbonate with a turnover `k`, carried out by the enzyme’s amino acid sequence, structure, gene and promoter. The equation is written at the level of the interface, with water and the proton left out.

Interactions in space are written the same way: one line can state a step of transcription elongation, in which the polymerase adds to the transcript the nucleotide that pairs with the template and moves one position on, while the binding sites, positions, orientations and distances that carry the step out stay below that line.

#### Specification before implementation

Because much of biology is unknown, a system can be specified by its inputs and outputs before it is fully implemented. An engine is specified by its torque and power over engine speed, and a timer circuit by the waveforms it produces, before either is built (Figure 4). Glycolysis can likewise be written as `C6H12O6 + 2 ADP + 2 NAD -> 2 pyruvate + 2 ATP + 2 NADH`, with the rate at which it makes ATP, and its intermediate steps written later, so that a model behaves correctly at the level written while gaps remain below it. In `lppc` 1.0.0 such a line is written as one reaction whose rate a rate function returns (below); the `specification` block of Figure 4 is a goal of the design.

**Figure 4.**
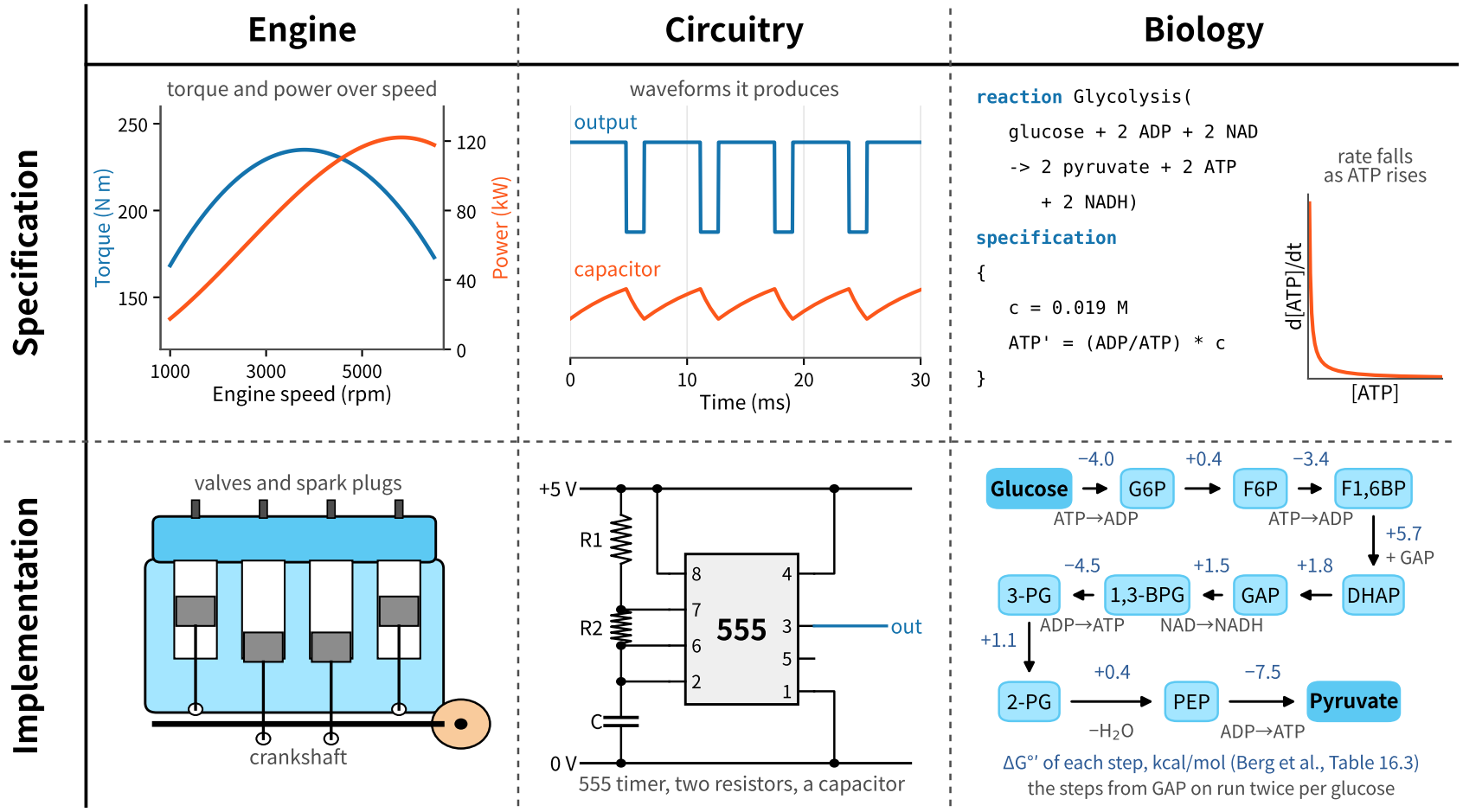
Specification and implementation. An engine is specified by its torque and power over engine speed, a 555 timer circuit by the waveforms it produces, and glycolysis by what it converts and by how fast it makes ATP as ATP rises (top); each is implemented by parts the specification does not name (bottom). The `specification` block is a notation of the 2025 design that the language as built does not accept; there such a rate is written in a rate function. The glycolysis diagram gives the standard free-energy change, Δ*G*°′ in kcal/mol, for each of its ten steps, as Berg *et al*. tabulate it (their Table 16.3) [49].

#### Compose like an Internet of models

Shared conventions let independently written modules combine by containment into larger virtual organisms. L++ records the biological mechanism that generates data, so heterogeneous measurements are linked through one executable medium, and the code grows with the mechanism it describes more than with the volume of data behind it.

### Objects, units, space and time

The unit of an L++ program is the *object*, written as a name optionally followed by a brace block. A definition derives a new object from an existing one; an assignment instantiates it with a quantity or edits its properties. Objects nest to build compartments, and an object placed with no quantity defaults to one (Listing 1). Kind keywords such as `cell`, `petridish` and `bacterium` open built-in compartment kinds; a compartment’s volume follows its shape and dimension, and one that declares no dimension takes the geometry of the nearest enclosing compartment that does. The volume of a compartment, organ or tissue placed inside another compartment, times its number of instances, is subtracted from the volume of the compartment that holds it; cells, bacteria and organisms placed inside are not subtracted. In the examples E05 and E10 the patient is a 5.0 L box of blood that holds an organ, so the free volume of the blood is 3.4 L around the 1.6 L liver of E05 and 4.0 L around the 1 L lung of E10. Names accept an extended character set (Greek letters, charges, brackets, primes and full SMILES strings), so chemistry is written in its natural form (`NAD+`, *α*-ketoglutarate, `C1=NC2=C(N1)C(=O)NC(=N2)N`). By convention system-defined objects are lowercase (`cell`, `protein`) and user-defined objects use CamelCase (`Ecoli`, `NewCell`).

**Listing 1.**
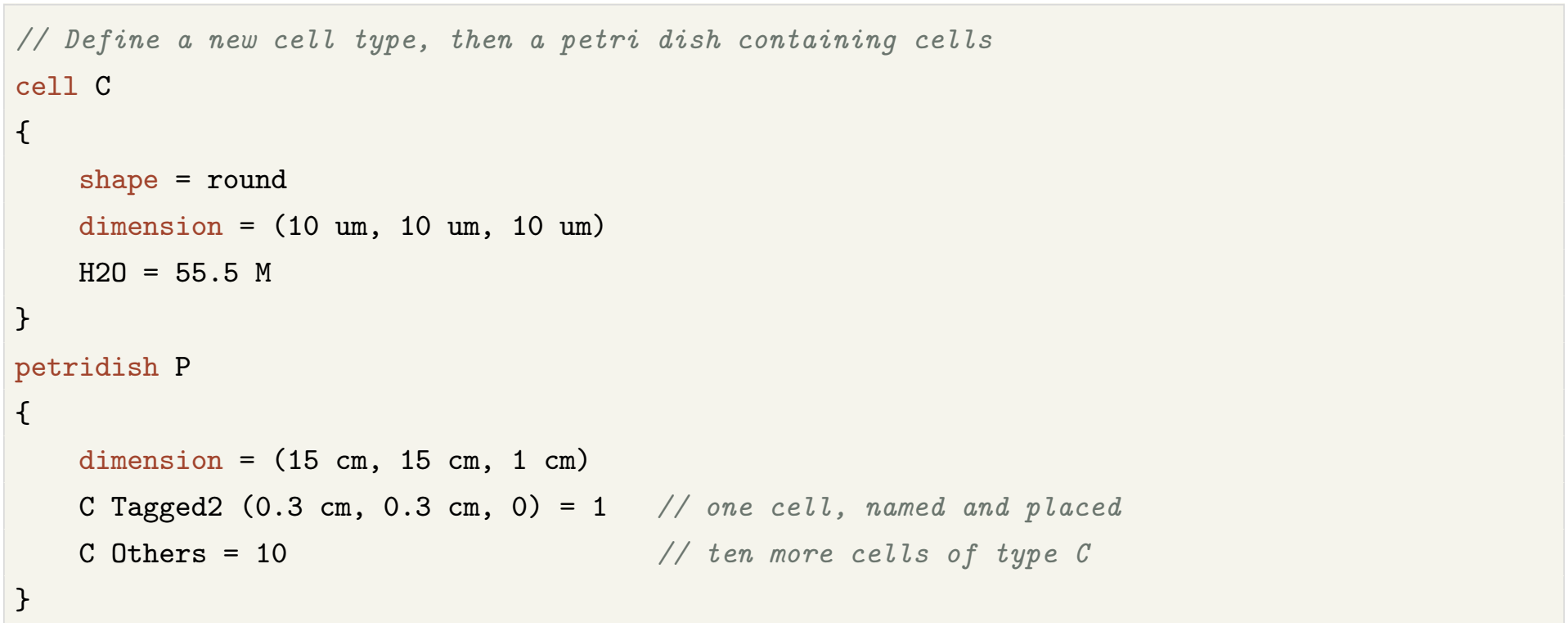
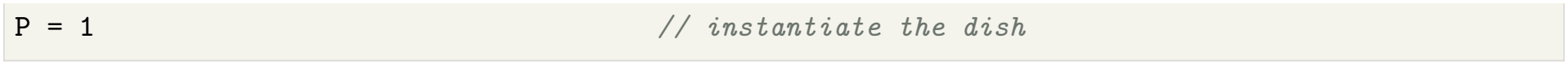
Definition, instantiation and spatial placement. When run, the dish holds the placed cell and ten more.

Quantities carry units. L++ supports the seven SI base units and common derived units (liter, molar) and infers units from context: `H2O = 55.5 M`, `ATP = 2 mM`, a rod cell’s `dimension = (2 um, 1 um, 1 um)`, an elongation velocity `v = 2 nm`, read as 2 nm per second because rates in L++ are per second. `lppc` reads the unit spellings it knows and folds constant arithmetic on them; it does not check that a value has the dimension its role expects, and a value with a unit it does not know, such as `5 J`, can drop its line without a message. Integers denote countable amounts and decimals denote concentrations (molar by default), so `ThyA.gene = 1` is a single gene copy whereas `ThyA = 0.75 uM` is a concentration. **Space** is set by placement inside a container. A position written with lengths, as `C Tagged2 (0.3 cm, 0.3 cm, 0) = 1` in Listing 1, places an object at that point; a trailing `rel`, as in `Ecoli E(0.5, 0.5, 0) rel = 10`, reads the coordinates as fractions of the container’s dimensions, so the placement keeps its relative position when the container grows. Positions are recorded with the model; they do not yet enter its dynamics, and each compartment is well mixed. **Time** is addressed with brackets: `X[100]` sets a value at *t* = 100 s, `X[a:b]` over a range and `X[:]` at all times. `H+[:] = 1.2 mM` holds H^+^ constant throughout, while `glucose[100] = 0` drops glucose to zero at *t* = 100 s to model exhaustion. The language keeps simulated space and time distinct from the space and wall-clock time of the computer that runs it.

### Reactions and one family of rate laws

The `reaction` construct describes how objects interact. Reactants and products are joined by `->`, and kinetics are set by named parameters (Table 1) in place of hand-written equations. The reverse direction is either a second reaction or a `kr` on the same line (Listing 2).

**Table 1.** Core rate-law parameters. v, vc and k are mutually exclusive; vc overrides v, and either replaces k.

| Parameter | Role |
|---|---|
| k | Forward rate constant in SI units with concentrations in M, so per second at first order (with km, read as *k*<sub>cat</sub>) |
| kr | Reverse rate constant; makes the reaction reversible |
| km | Michaelis constant; each entry names a species and its *K<sub>m</sub>*, with an optional Hill exponent *n* as a third element |
| ks | Activation constant: multiplies the rate by 1 + ([*A*]/*K<sub>s</sub>*)<sup>*n*</sup> |
| ki | Inhibition constant: divides the rate by 1 + ([*I*]/*K<sub>i</sub>*)<sup>*n*</sup> |
| v | Fixed flux in M/s, independent of concentration and multiplied by the count of a catalyst written on both sides |
| vc | Forward rate in molecules per second per catalyst copy; extendable by vc_function |

Each reaction maps to a closed-form rate law. A catalyzing `protein` *E* multiplies the whole rate and defaults to 1 when omitted; `v`, `vc` and `k` are mutually exclusive, and when more than one is set `vc` overrides `v` and either replaces `k`. A fixed flux is rate = *Ev*, and `vc` gives a forward rate in molecules per second per catalyst copy. Reversible mass action is

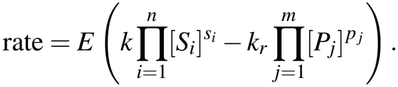

Adding `km`, `ks` and `ki`, each with a Hill exponent, promotes the reaction to the general enzyme law

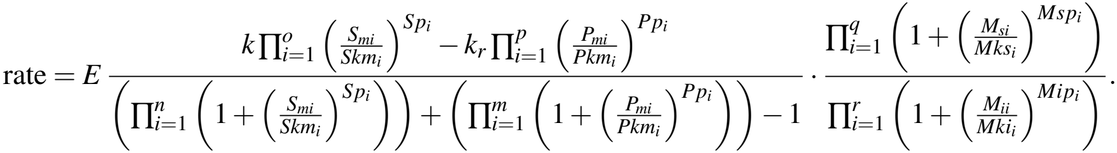

Only the species listed in `km` enter the saturating terms, and once a reaction carries any `km` entry, a direction with no `km` entry contributes nothing. For a single substrate with no products, activators or inhibitors the law collapses to the Michaelis–Menten form rate = *Ek*[*S*]*/*(*K*_*m*_ +[*S*]) = *V*_max_[*S*]*/*(*K*_*m*_ +[*S*]), with *V*_max_ = *Ek* and *k* the catalytic constant *k*_cat_, whose measured values span a well-characterized range across enzymes [50]. One rate-law family thus spans constant flux, mass action, Michaelis–Menten kinetics and cooperative activation and inhibition, selected by which parameters a modeler supplies (Listing 2). Such laws reproduce the switch-like, oscillatory and adaptive dynamics of regulatory and signaling networks [51, 52, 53, 54], which may be written in quantitative or, more coarsely, logic form [55]. Larger cascades are grouped as a reusable `pathway`.

**Listing 2.**
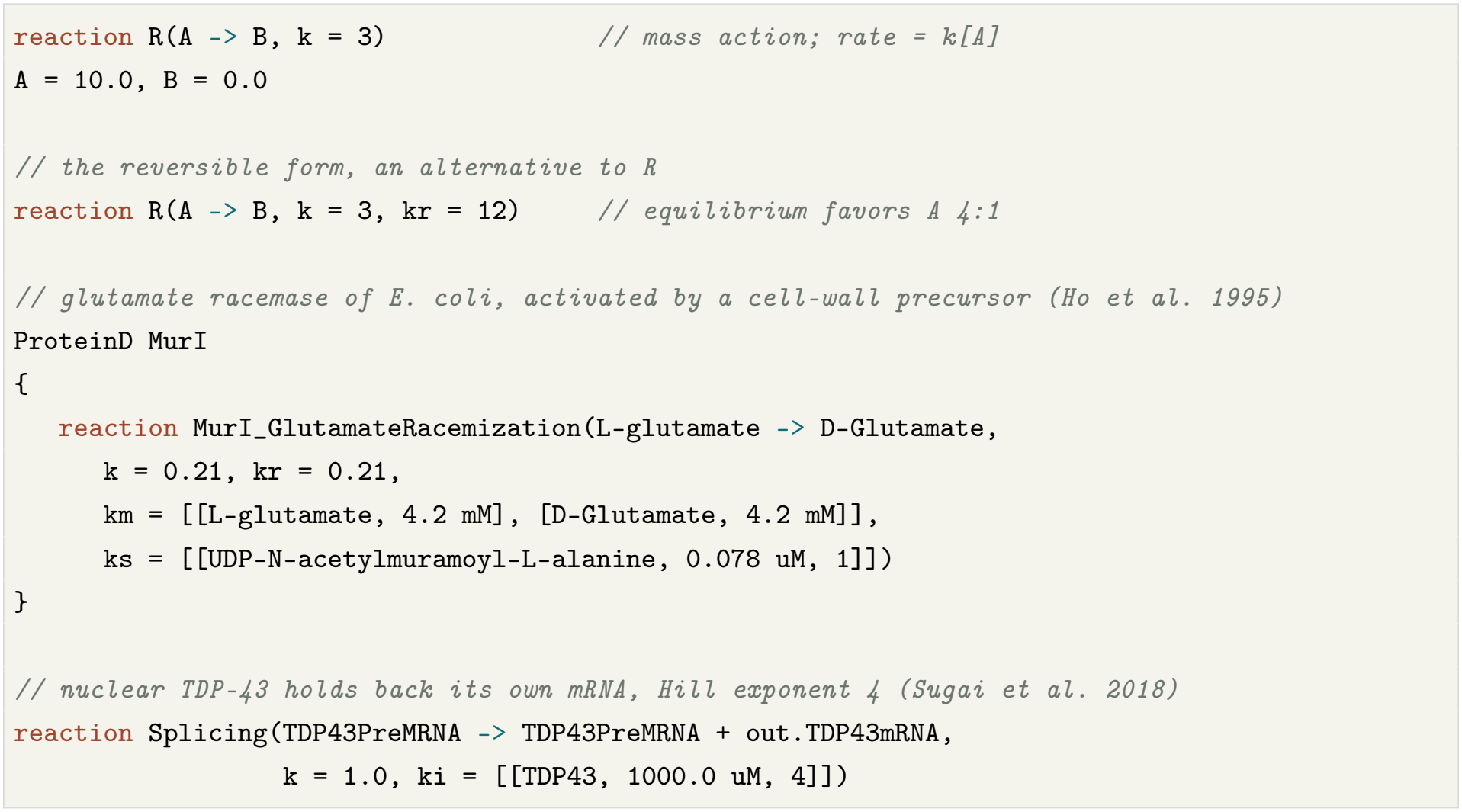
One family of rate laws, selected by the parameters a reaction carries (excerpts of larger programs). A mass-action reaction and, as an alternative model to use in its place, its reversible form: with `k = 3`, 1 M of A converts at 3 M/s at that instant, and with `kr = 12` equilibrium settles at 8.0 M of A and 2.0 M of B. Glutamate racemase (MurI) of the virtual *E. coli* [46] takes its constants from Ho *et al*. [56]: alone the enzyme turned over 0.4 *µ*mol/min/mg of D-glutamate (`k = 0.21` per second), and 6.5 *µ*M UDP-*N*-acetylmuramoyl-L-alanine, to which the next enzyme of the cell-wall pathway adds D-glutamate, raised its *V*_max_ 85-fold, which `ks = 0.078 uM` reproduces (1 + 6.5*/*0.078 = 84); `km` is the activated enzyme’s *K*_*m*_, 4.2 mM for D-glutamate and similar for L-glutamate. `ProteinD` declares MurI as a protein whose gene the *σ* ^70^ holoenzyme transcribes, and the block makes it the catalyst. In a neuron model ported from Sugai *et al*. [57], nuclear TDP-43 holds back the canonical mRNA made from its own pre-mRNA, by promoting an alternative splicing that leads to nonsense-mediated decay, at a rate of *k* times pre-mRNA over 1 + (TDP-43/*K*_nar_)^4^, with *K*_nar_ = 1,000 and Hill exponent 4 in the paper’s relative units (its Supplementary Tables 1 and 3; written here as *µ*M), and `out.` places the mRNA in the cytoplasm around the nucleus.

Chemicals are native objects, written by name or as SMILES. The compiler does not check elemental or charge balance, so keeping an equation balanced is the modeler’s task, and during a run `lpps` counts and reports any amount driven below zero (Methods).

#### Kinetic constants as a protein specification

A design in L++ is written protein by protein, so a reaction line with its constants states what one protein has to do: the substrates it converts and the products it yields, the turnover it reaches (`k`, read as *k*_cat_), the substrate level at which it runs at half rate (`km`), the activators and inhibitors it answers to (`ks` and `ki`, each entry with an optional Hill exponent), and any flux it holds regardless of substrate (`v`, `vc`). When an existing organism is modeled, these constants are measured values and the model reproduces what the cell does. When a new organism is designed, the same line is written before any protein is in hand, as the specification the protein must meet; building the organism then means obtaining a protein whose measured constants come close enough to that specification, by choosing a homolog, by directed evolution or by design. One notation covers both directions, which lets a model of a cell and a design for a cell be written in one language.

### Operators, modules and control flow

Beyond the grammar, a small set of symbols carries most of the biological meaning (Table 2). The tilde `~` denotes a *has-a* relationship, a physical complex such as `RNAP~RpoD` (a sigma factor bound to RNA polymerase), whereas the colon : denotes an *is-a* relationship, a state subtype that inherits the parent’s identity, as in `protein:misfolded`. The dot names attributes of a species, so the DNA, transcript and folded product of one gene are `OmpF.gene`, `OmpF.mRNA` and `OmpF`; the prefix `out.` names the enclosing compartment, and through it a sibling (`out.GI.Drug` in E06), and a reaction with an `out.` term moves matter across that boundary: a count crosses one for one, and a concentration crosses as an amount, so that *n* identical inner compartments draw on the outer one *n* times as fast as one; the loaded-pool form [:] holds an external reservoir constant; and the flat-merge import `.*` composes a module’s contents and `.+` does the same without its `main` block. The language also defines genome positions, which `lppc` 1.0.0 does not yet accept: a genome position `genome{k}` names a chromosomal site, and in a reaction `genome{n:lo:hi}` binds `n` over the positions lo to hi, with arithmetic such as `genome{n+1}` for an adjacent site, expanding one written reaction into one per coordinate. A bare `genome{n}` takes its range from the positions declared before it and stays a single species when there are none; the insertion-sequence module `ISElements` of the model library is written to use that species as a target that is always present, and the simulator’s genome-mutation hook disrupts one random gene per transposition event. Together the operators that `lppc` accepts let a single line express binding, state change, per-gene regulation and transport across a boundary (Listing 3).

**Table 2.** Operators and sigils. A small symbol set expresses complexes, state, attributes, the enclosing compartment, external pools, module composition and genome templating; lppc 1.0.0 does not yet accept the genome forms.

| Token | Reads as | Example |
|---|---|---|
| -> | reactants yield products | A + B -> C |
| ~ | has-a: a bound complex | RNAP~RpoD |
| : | is-a: a state subtype | protein:misfolded |
| . | attribute of a species | OmpF.gene |
| out. | the enclosing compartment; a reaction term with it crosses the boundary | out.Glucose -> Glucose |
| [:] | external or loaded pool | glucose[:] = 3.5 mM |
| .* .+ | flat-merge import | Chemotaxis.* |
| genome{n} | genome position; {n:lo:hi} expands a reaction over po-sitions lo to hi; not yet accepted by lppc 1.0.0 | genome{n:1:50} |

**Table 3.** A summary of the core L++ grammar in EBNF, with an example of each production. ::= defines a production, | is choice, [] marks an optional part, {} marks repetition, and quoted tokens are terminals.

| Production | Example |
|---|---|
| statement ::= [type] name [reaction-body] [ "{" {statement} "}" ] [space] [time] [ "=" value ] | bacterium Ecoli { dimension = (2 um, 1 um, 1 um) } = 1 |
| type ::= tangible \| process \| defined | cell, reaction, Ecoli |
| tangible ::= compartment \| solution | cytosol Cytosol { ... } |
| compartment ::= "cell" \| "bacterium" \| "protein" \| "tissue" \| "organ" \| ... | bacterium Ecoli { shape = rod } |
| process ::= "reaction" \| "pathway" | pathway OxidativePhosphorylation { ... } |
| name ::= classic-name \| chemical-name \| smiles-name | Ecoli, NAD+, ubiquinone-10 |
| reaction-body ::= "(" reaction-equation { "," parameter } ")" | (Imipenem ->, k = 100.0, km = 1.0) |
| reaction-equation ::= [species-list] "->" [species-list] | dUMP + 5,10-methylenetetrahydrofolate -> dTMP + 7,8-dihydrofolate |
| species-list ::= [coeff] object { "+" [coeff] object } | 2 acetyl-CoA + H2O |
| parameter ::= ( "k" \| "kr" \| "km" \| "ks" \| "ki" \| "v" \| "vc" ) "=" ( number \| list ) | k = 1e3, km = [[dUMP, 2.4112 uM]] |
| space ::= "(" value "," value "," value ")" ["rel"] | C Tagged2 (0.3 cm, 0.3 cm, 0) = 1 |
| time ::= "[" [number] [ ":" [number] ] "]" | H+[:] = 1.2 mM, glucose[100] = 0 |
| value ::= number [unit] | H2O = 55.5 M, length = 2 um |

**Listing 3.**
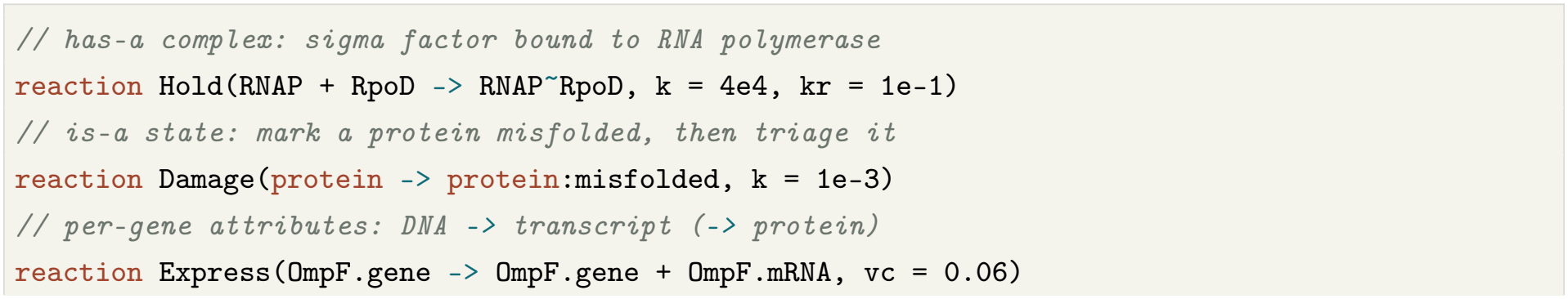
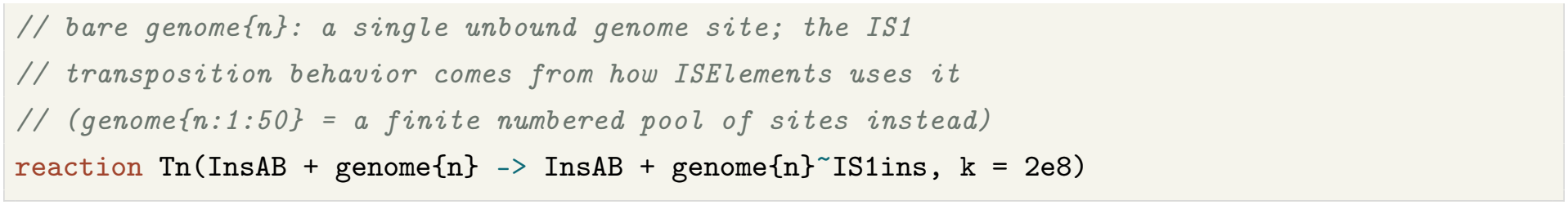
Operators expressing complex biology in a few lines (excerpts of larger programs): a bound complex (~), a state subtype (:), per-gene attributes (.), and a bare genome position used, with a simulator hook, to model transposition, a form that `lppc` 1.0.0 does not yet accept.

A full organism spans hundreds of metabolites and thousands of reactions, so L++ supports modular files with an import-and-namespace system. Namespaces are hierarchical, like folders: the same species can hold different values per organism (`Ecoli.G6P` and `Vcholerae.G6P`). Alongside biological constructs L++ provides `if`/`else`, `for` loops and functions, written with C++-style parentheses and Python-style newline termination; a local variable needs no declaration, and a value may be a string, such as a database identifier. Loops generate experiments programmatically (Listing 4). Inheritance and composition map onto biology: a derived cell inherits its parent’s properties unless overridden, as evolution reuses and adapts machinery. A process of life can be written in several ways, and when its details are unknown it can first be simulated at low resolution and later at high resolution, as measurements reveal its mechanism. For a process that mass action does not describe, or one only partly understood, `vc` and a user-defined `vc_function` specify a directed flow by any expression of the model’s state: Listing 5 writes infection in a city and the replication of a genome this way, the latter as one flow that a model of the replisome can later replace. A module’s own `main` block runs such a process in isolation for testing.

**Listing 4.**
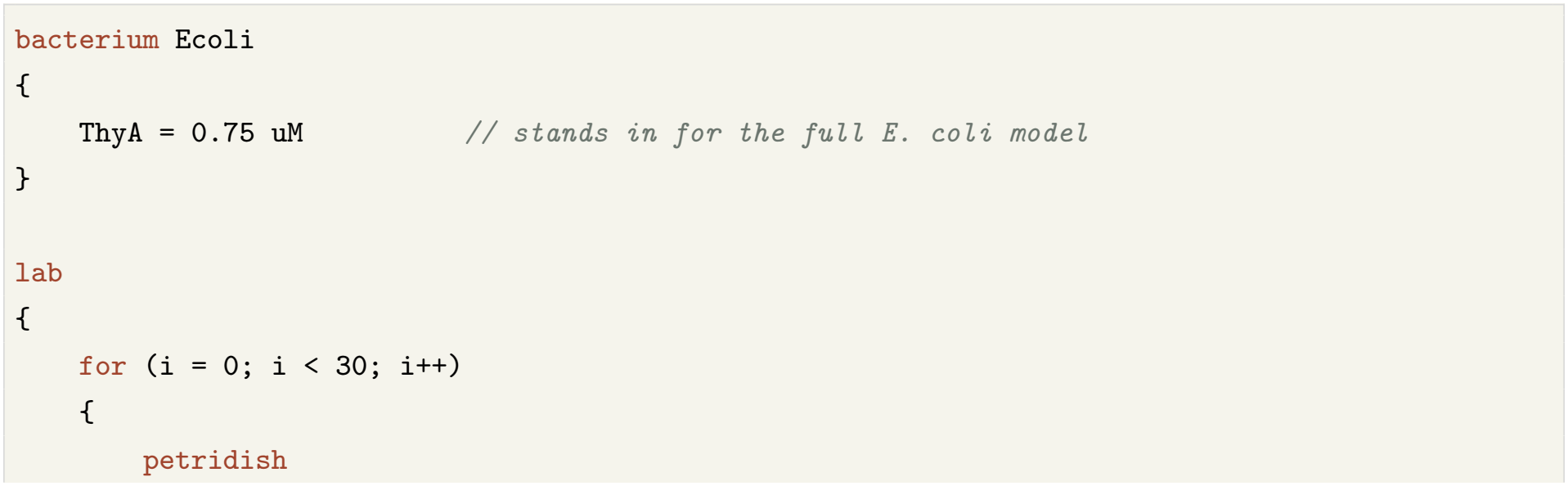
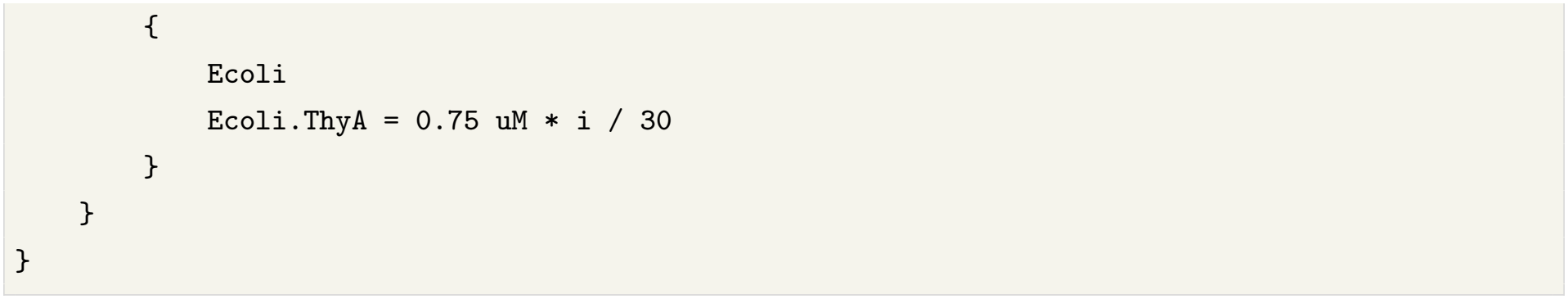
Thirty petri dishes of *E. coli* with a titrated ThyA level, from 0 to 725 nM in steps of 25 nM, written as a loop.

**Listing 5.**
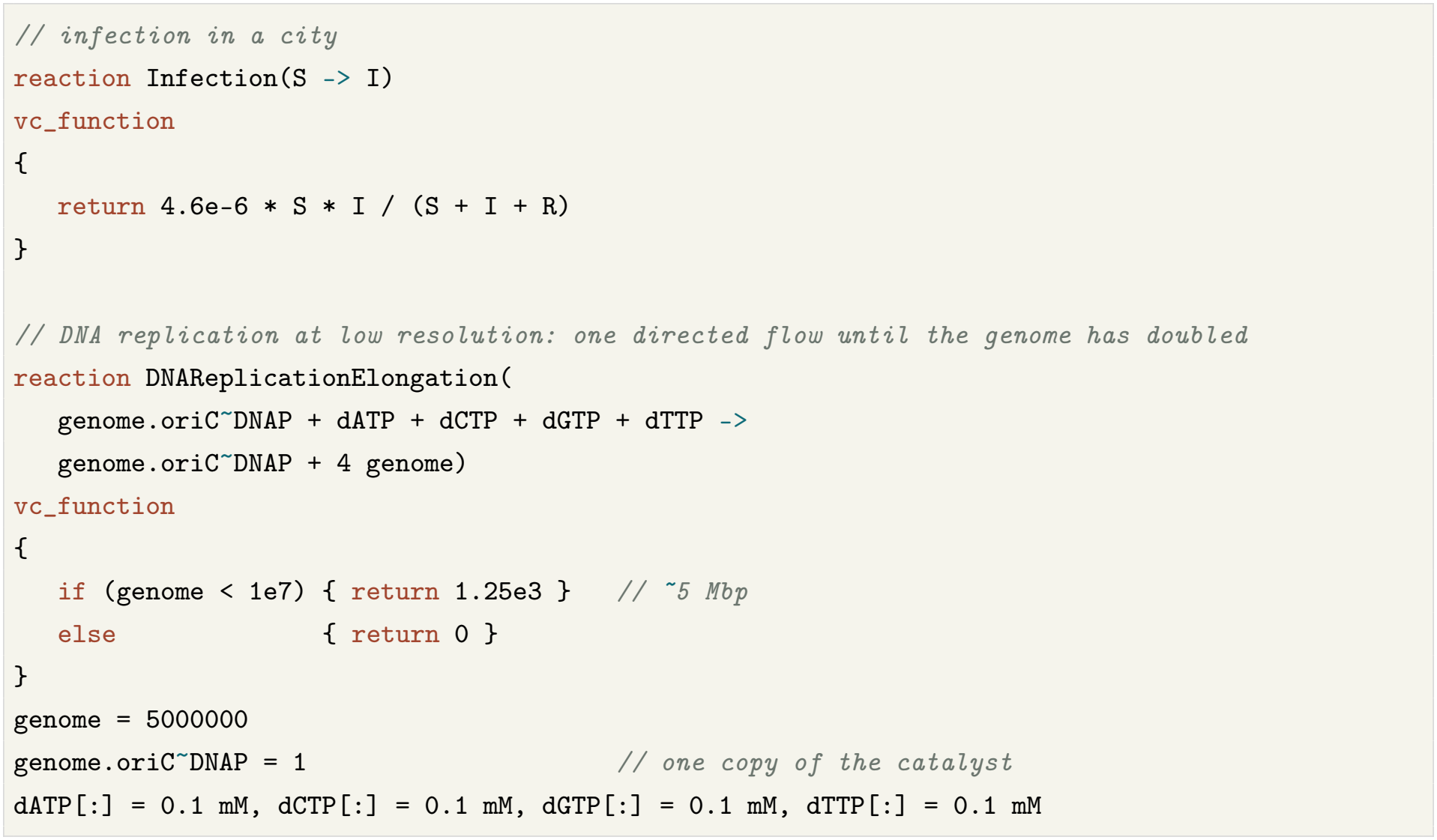
Rate functions for processes that mass action does not describe (excerpts of larger programs). Infection, from the example program E07 (Table 4), which declares S, I and R, follows the frequency-dependent rate *β SI/N*, with *β* 0.4 per day, returned in people per second. DNA replication is written at low resolution, as one directed flow: the dNTPs are held in excess with [:], and `vc_function` fires 1,250 elongation steps per second per copy of the catalyst `genome.oriC~DNAP`, each adding 4 to the genome count, until the genome has doubled. With one copy the genome grows by 5,000 bp per second and doubles from 5 to 10 Mbp in 1,000 s, with no amount driven below zero. The same process can later be written at high resolution, with the replisome’s proteins and steps, in place of these lines.

**Table 4.** Ten L++ programs across the levels of organization of Figure 2, each compiled with lppc and run with lpps 1.0.0; the numbers come from full-precision output of the runs (Methods). Supplementary Note 1 gives each program in full with what its run printed, and Figure 6 plots each run.

| Level of organization | Program | What the run shows |
|---|---|---|
| 6, molecule | E01. An enzyme in a tube: the carbapenemase OXA-23 and imipenem in 1 mL | Half of the drug is gone after 1,692 s; the integrated Michaelis–Menten equation gives 1,693 s |
| 5, pathway | E02. Upper glycolysis in two cells with different adenylate pools; ATP inhibits and AMP activates phosphofructokinase | In 60 s the working cell makes 25 times as much DHAP as the resting cell |
| 4, cell | E03. A reporter gene in a bacterium that grows in length and divides | A division every 1,000 s and 16 cells at 5,000 s, each with one copy of the gene; from the second division on, the reporter cycles between about 1,300 and 3,200 copies per cell, halving at each division |
| 3, tissue | E04. Glucose uptake by an intestinal villus: one enterocyte written once and placed many times | With 100 times the cells the lumen empties 100 times faster, a half-life of 28 s against 46 min (extrapolated) |
| 2, organ | E05. Hepatic clearance of a drug: perfusion, uptake by hepatocytes and CYP3A4 | After the first hour the liver removes the drug with a half-life of about 6.2 h, limited by uptake into the hepatocytes |
| 1, organism | E06. A daily tablet: gut, blood, liver and kidneys | The trough before each morning’s dose rises by smaller steps each day toward a steady state |
| 0, epidemiology | E07. An outbreak in a city with a hospital as a building | With seed 1, infections peak at about 12,400 on day 51 and the hospital census at about 1,470 on day 57; over seeds 1 to 10 the peak days vary by about nine days |
| 0, microbiome | E08. *Bacteroides* and a butyrate producer that lives on its acetate, and an antibiotic course | The antibiotic holds *Bacteroides* for two days, and acetate falls 81-fold and butyrate 40-fold; after the course *Bacteroides* regrows and acetate returns |
| 0, ecosystem | E09. Algae in a 1 m<sup>3</sup> lake mesocosm with phosphate runoff every week | Each runoff is used up faster than the one before, as the algae that take it up have grown |
| 6 to 1 | E10. Meropenem therapy from molecule to patient, for a strain carrying OXA-23 and a susceptible one | OXA-23 keeps the drug in the resistant cell about 500 times lower, so it grows 16,000-fold in a day; the susceptible strain does not divide and lengthens to about 23 *µ*m |

The core grammar is compact (Table 3, a grammar summary): a statement is an optional type, a name, an optional reaction body and brace block, and an optional space, time and value, so a bare species assignment and a fully specified compartment share one production. A fuller grammar summary, the operator catalog and the compiler are documented in Supplementary Note 1.

### The Life Operating System compiles and runs a program

L++ is one layer of the Life Operating System (Life OS), the toolchain that turns source into running virtual organisms. Its compiler, `lppc`, checks a program and generates an executable model, and its simulator, `lpps`, advances that model through time (Figure 5). `lppc` is a C++20 program with a hand-written tokenizer and a recursive-descent parser. It reads an entry `.lpp` file and the modules it imports and writes a simulation module: a data file with the model’s objects and reactions, a JSON file describing the world the simulator builds from them, and a shared library compiled from generated C++ that carries the model’s function blocks. `lpps` loads these files and runs the model without the source. A model is thus checked structurally before any run: an error in tokenizing, parsing or resolving names stops the compile, with the module, line and column where `lppc` can give them (Methods).

**Figure 5.**
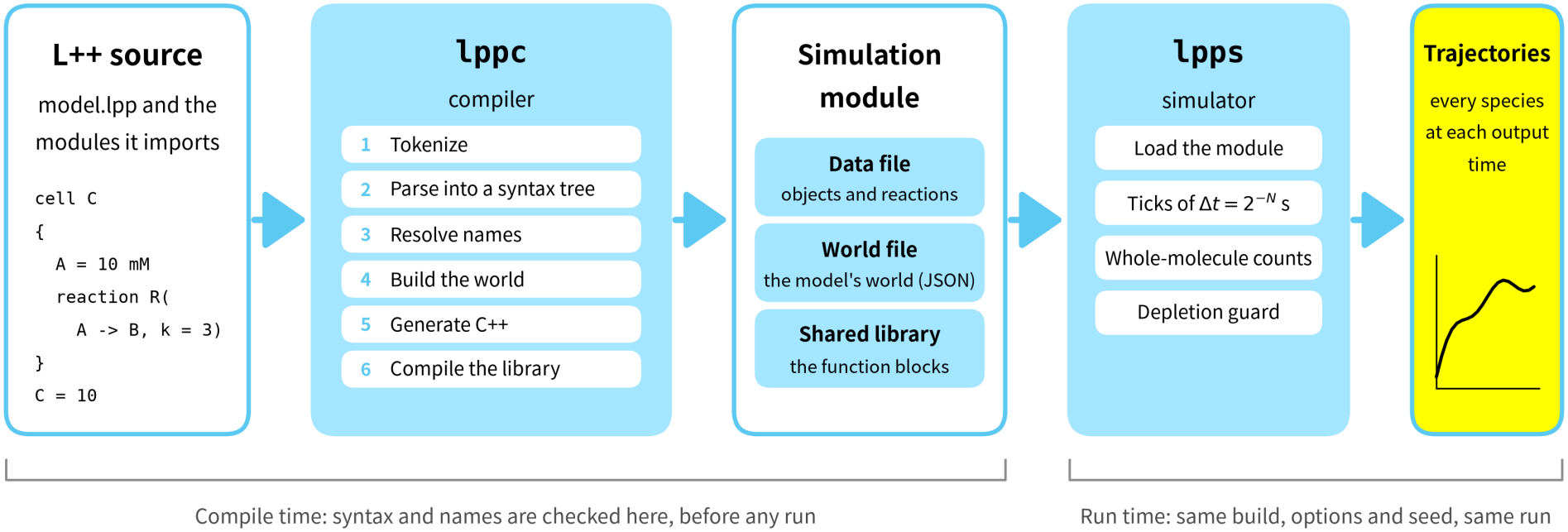
The compile-then-simulate pipeline. `lppc` tokenizes and parses an `.lpp` program and the modules it imports, resolves names, builds the model’s world, generates C++ and compiles it into a simulation module: a data file, a world file and a shared library. `lpps` loads the module, advances it in ticks of Δ*t* = 2^*−N*^ s with count-typed species changed in whole molecules and a depletion guard, and writes every species at each output time. Syntax and names are checked at compile time, before any run; units are read there by their spelling, and their dimensions are not checked. A run repeats exactly with the same build, options and seed.

`lpps` advances each compartment with explicit ticks of Δ*t* = 2^*−N*^ s, at a resolution level *N* that it detects for the compartment from a probe step at the start of the run, up to a cap set for the run (level 6, a tick of 1/64 s, for the whole *E. coli* cell). Count-typed species such as genes, transcripts and low-copy proteins change in whole molecules, with a fractional number of firings rounded stochastically from a seeded generator, so a run repeats exactly with the same build, options and seed. Rounding keeps the mean number of firings in each tick, but the firings of a reaction in one tick differ from that mean by less than one. The variance of a count therefore matches that of the chemical master equation only when each reaction fires much less than once per tick, and it shrinks toward zero at coarse ticks. Exact stochastic algorithms [58, 59, 60] follow low copy numbers event by event, and their approximations leap over many events per step [61, 62] or replace fast reactions with continuous deterministic or Langevin terms [63, 64]; `lpps` gives up exactness to advance tens of thousands of reactions with one tick.

Because the biology is separate from the numerical method, the same model runs under reductions without being rewritten. Quasi-steady-state approximation [65] relaxes fast species by a damped Newton solve, and an opt-in switch rescales each relaxed group to its starting total so that conserved quantities stay exact. Lumping folds a fast pass-through intermediate into its producer, and module folding merges the producer and consumer of each module-internal intermediate into one mass-conserving reaction that keeps the producer’s rate law, reading the source module that `lppc` records for every reaction. In a preliminary measurement on a model not released with this paper, a dish holding the whole antibiotic-responsive *E. coli*, module folding ran 3.9-fold faster than the full model, with ATP within 1% of the full run and phosphoenolpyruvate 36% off at 400 s. These reductions are options of `lpps`, off by default, and the regression suite does not yet exercise them.

For the whole-cell *E. coli* model, `lppc` compiled the model in 27 to 40 s at a peak memory of 2,145 MiB and wrote a 24.6 MB world file, which `lpps` loaded in 1.7 to 3.3 s (Methods). Models are recompiled often while they are written, so `lppc` caches work: in a preliminary measurement on a human-cell model not released with this paper, an unchanged recompile took 1.0 s against 11.1 s for a full one.

### Ten programs across the levels of biological organization

To test one language across the levels of organization of Figure 2, we wrote ten programs with an AI assistant (Methods), from an enzyme in a tube to a lake mesocosm, compiled each with `lppc` and ran it with `lpps` 1.0.0 (Table 4, Figure 6; each program in full, with its output, in Supplementary Note 1). Their constants are illustrative values chosen to show a mechanism, and none was fitted to data. All ten compiled and ran with no amount driven below zero.

**Figure 6.**
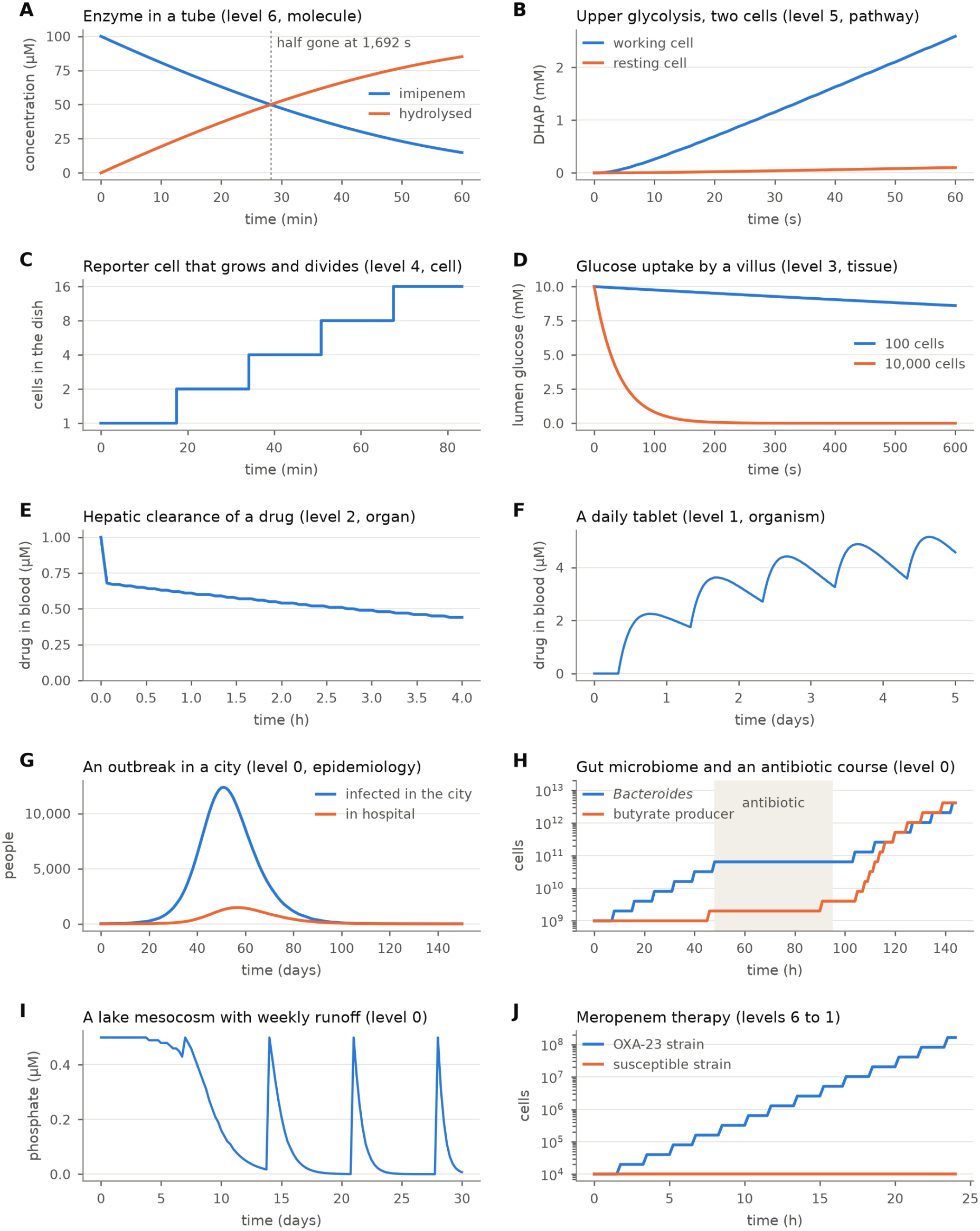
The ten programs of Table 4 as `lpps` ran them. Each program was compiled with `lppc` and run with `lpps` 1.0.0; each panel plots values as `lpps` printed them to its text log, so the small steps in E and I are its rounding to two decimals. (A) E01, imipenem and its hydrolyzed product; the dotted line marks half conversion. (B) E02, dihydroxyacetone phosphate in the working and the resting cell. (C) E03, cells in the dish. (D) E04, lumen glucose over a villus of 100 or 10,000 cells. (E) E05, the drug in blood. (F) E06, the drug in blood under a daily tablet. (G) E07, people infected in the city and in the hospital. (H) E08, *Bacteroides* and butyrate-producer cells; the shaded band is the antibiotic course. (I) E09, phosphate in the mesocosm. (J) E10, cells of the OXA-23 strain and of the susceptible strain. Output intervals and the scripts that drew the figure are in Methods and Supplementary File 1.

The smallest program has an analytic answer. In example E01 the carbapenemase OXA-23 (10 nM, *k*_cat_ 5 s^*−*1^, *K*_*m*_ 50 *µ*M) hydrolyzes 100 *µ*M imipenem in 1 mL; `lpps` halves the drug in 1,692 s, and the integrated Michaelis–Menten equation gives 1,693 s for the same constants (Figure 6A). E02 places upper glycolysis in two cells that differ only in their adenylate pools: with ATP inhibiting and AMP activating phosphofructokinase, the working cell makes 25 times as much dihydroxyacetone phosphate (DHAP) as the resting cell in 60 s (Figure 6B). E03 grows a bacterium in length until it divides, every 1,000 s, and each daughter keeps one copy of the reporter gene (Figure 6C); `lpps` simulates identical instances of a compartment once and scales their exchange with the compartment around them by their number, so the cells of E03 hold the same amounts and divide together. E04 writes an enterocyte once and places it 100 or 10,000 times on an intestinal villus; with 100 times the cells, lumen glucose falls with a half-life of 28 s against an extrapolated 46 min (Figure 6D; Methods). E05 to E07 move up through an organ, an organism and a city: hepatic clearance with a half-life of about 6.2 h after the first hour, limited by uptake into hepatocytes; a daily tablet whose morning trough rises by smaller steps each day; and an outbreak whose infections peak at about 12,400 on day 51 while the hospital census peaks at about 1,470 on day 57 (Figure 6E–G). These peaks come from one stochastic run, with seed 1: over seeds 1 to 10 their heights varied by about 1% and their days by about nine days. E08 and E09 are communities: *Bacteroides* with a butyrate producer that lives on its acetate under a two-day antibiotic course, and algae in a 1 m^3^ lake mesocosm that receives phosphate every week (Figure 6H, I).

E10 carries four levels in one run, from the molecule to the patient. Meropenem dosed into the blood crosses into the cells of two strains in the lung and binds penicillin-binding protein. The susceptible strain stops dividing and lengthens to about 23 *µ*m, while OXA-23 keeps the drug about 500 times lower inside the resistant strain, which grows 16,000-fold in a day (Figure 6J). L++ writes each level as its own objects and nests them by containment, so one model can run the chain at once: an ecosystem holds organisms, an organism holds organs, an organ holds cells, and a cell holds proteins and small molecules, which rest on the atoms where molecular dynamics and physical law take over. Because the levels nest, a change at one reaches the others through the mechanism that links them. Many modeling notations resolve one level and enter the levels above it as a single quantity, so a cell becomes one species in a tissue and a population one number in an epidemic; in E10 a drug in the blood crosses into a cell, binds a protein and halts its division, and the susceptible population stops growing, in one run.

### A genome-scale virtual *Escherichia coli*

A virtual organism is a model that predicts how a living system grows, adapts and responds to genetic edits, drugs and environments, and it links naturally to physiologically based pharmacokinetic models of drug exposure [66] and quantitative systems pharmacology models of drug response [67]. To test whether the language holds an organism at genome scale, we wrote version 1.0 of a virtual *Escherichia coli*, based on the K-12 MG1655 reference genome [68] in its 2013 GenBank revision, U00096.3. One cell definition imports the modules of twelve subsystems, eight of which run in version 1.0 while four are placeholders, and compiles to 33,246 species and 41,649 reactions over 4,484 gene loci, advanced in ticks of 1/64 s. Every gene’s transcription, translation and decay are written out, for 4,196 of the 4,374 transcribed genes with the gene’s own nucleotide and residue counts, with seven sigma factors competing for one limiting RNA polymerase pool, and the promoter constants of 2,016 genes are set toward measured protein abundances [69]. Within that envelope roughly 500 metabolites and about 1,000 genes carry enzyme kinetics (*k*_cat_, *K*_*m*_, copy number), measured where the model files record a source and model values elsewhere, building on genome-scale reconstructions [70, 71, 72, 73, 74, 75] recast as explicit kinetic reactions, with parameters and network structure from enzyme-kinetics [76, 77], quantitative-biology [78], pathway [79, 80], regulation [81] and sequence [82] knowledge bases. Because expression and catalysis for a gene merge by name, one declaration serves both. Written out, the model is roughly 300 pages of L++ over more than 100 pathways. Its growth in a modified rich medium and its comparison with measured metabolite pools and genome-wide essentiality screens are reported in the companion manuscript [46]; here it shows that an organism of this size can be written, compiled and run in L++.

## Discussion

L++ takes the position that the right abstraction for biological simulation is a language whose nouns are biological. A model becomes readable, since a reaction looks like a reaction; composable, since nesting lets subsystems combine by containment; and reproducible, since a run repeats exactly with the same build, options and seed. The ten programs show the same constructs carrying a reaction, a pathway, a dividing cell, a tissue, an organ, an organism, a city, a microbial community and an ecosystem, and E10 runs four of these levels together in one model. The central tension is fidelity against cost: the resolution level of a run and the reductions of `lpps` move a model between the two without rewriting it.

The current toolchain has limits that matter for users. Version 1.0.0 reads the units it knows and folds constants on them but checks no dimensions, and it has no elemental or charge balance check; the reductions are not yet covered by the regression suite; and a complete formal grammar is still being written. `lpps` advances the reactions of each compartment with one fixed tick by default, which gives up the exactness of event-by-event stochastic algorithms for scale. Example E01 agrees with its analytic solution, and a systematic comparison of `lpps` trajectories with the same models run in established simulators such as COPASI [26] or libRoadRunner [7] remains to be done; it would show where the fixed tick limits accuracy. Where mechanism is unknown, we expect machine learning to fill gaps and what it learns to be written back into explicit organism code as understanding grows. Because an L++ program reads as biology, a virtual organism can be built, refined and debugged by writing code directly and through a conversational AI interface over the same model.

### An ecosystem of virtual organisms

Writing an organism at genome scale is beyond any one group. Three things are needed at every step, and none scales with a single team: the domain expertise to write a mechanism correctly, the experimental data to set its parameters, and the experimental validation to confirm that the running model matches life. About a third of *E. coli* genes are still poorly characterized, and for 15.5% very little is known about their function [83, 84], so even one of the best-studied organisms leaves gaps that only many hands and new measurements can close. To meet this need we built a collaborative modeling and simulation platform for L++. A scientist describes a biological system or question, and the platform assembles a mechanistic model that runs and returns a simulation-backed answer, inspectable down to each reaction. Researchers contribute domain expertise directly in L++, filling in mechanisms, adding data-derived parameters and validating them, while contribution tracking with clear authorship, ownership and licensing keeps participation attributable. The shared corpus is stewarded as a common library, with the virtual *E. coli* as a baseline that others can extend and benchmark.

### The Human Code Project

The same language and the same way of working extend in principle to the human. The Human Genome Project read the sequence of the human genome. A mechanistic, running model of the human, which we call the Human Code Project, would write down the machinery that sequence specifies, as cells, tissues and organs that grow, signal and respond, coupled to whole-body pharmacokinetics so that a drug can be followed from dose to effect *in silico*. Such a model needs the expertise of scientists across every subsystem of human biology, data from clinics and laboratories worldwide, and validation against measurement at every scale, and it raises ethical and biosecurity questions, from the handling of personal health data to the dual-use nature of life design, that have to be addressed openly as the technology matures.

## Methods

### Software

Every run in this paper used `lppc` and `lpps` 1.0.0 on Linux (aarch64), and the build in Supplementary File 1 gives logs of the ten programs identical to those of the paper. `lppc` writes each model as C++ and compiles it against the simulator’s headers with the system’s C++ compiler. Builds made with different C++ standard libraries can draw different random numbers at division, so exact repetition of a run holds within one build.

### The compiler

`lppc` runs its stages in order: it preprocesses and tokenizes the entry file; finds and tokenizes every module the file imports; parses each module into an abstract syntax tree and a scope tree; resolves names across scopes; builds the compartment tree, instantiating modules and derived instances, applying parameter overrides and expanding genome index templates in builds that accept them (`lppc` 1.0.0 does not); writes the initial data; runs the simulator’s world-building code over it; emits the generated C++, in which each object a function reads becomes an array index; and compiles the shared library. Options stop the pipeline after a stage: `--emit-deps` writes the module dependency graph, `--parse-only` stops once names resolve, and `--simulation-only` stops once the model is built. Diagnostics take four forms. An error in tokenizing, parsing or resolving names stops the compile with a message that gives the module, line and column, which a name-resolution error can leave blank; a build-stage error, such as a function that reads a name that some compartment running it lacks, stops it with a message; a warning lets it continue, for an unrecognized parameter, a statement with no equation or a `.*` or `.+` reference that matches nothing in its module; and a note reports how a function’s read of a type name was resolved. A dotted name that matches no module loads nothing, without a message. `--module-cache` stores each module’s tokens against a content hash and skips tokenizing a file that has not changed, and `--reuse-unchanged` fingerprints the whole model and keeps the previous outputs when the fingerprint matches.

### The simulator

`lpps` sums each reaction’s contribution into a buffer and applies it at once, and membrane transport is written as `channel` reactions. A depletion guard scales the reactions that would drive a species negative, and `lpps` counts any amount that still goes below zero and prints the total at the end of the run; an opt-in scheme, which the ten example runs did not use, carries species that can cross zero within one tick, such as free and charged tRNAs, as a visible and a hidden value. A multi-rate mode can give each reaction its own power-of-two tick. The options `-t` (simulated time), `-i` (output interval) and `-r` (the highest resolution level a compartment may use; each compartment’s starting level is detected from a probe step) set a run, `--seed` sets the seed of the random generator (1 by default), and `lpps` writes every species of every compartment at each output time to a text log, or with `--tsv` to a table with ten significant digits.

### The ten example programs

Each program is a single `.lpp` file with no import from the model library (Supplementary Note 1 and Supplementary File 1). Each was compiled with `lppc` and run with `lpps` for the simulated time given in Supplementary File 1, with the default seed, 1, and the default step selection, which detects each compartment’s level and caps it at level 7 (a tick of 1/128 s); E07 was run with the cap at level *−*8, so its city stepped in ticks of 256 s and its hospital, whose detected level was *−*12, in ticks of 4,096 s. `lpps` warned that E02, E07 and E10 required finer levels than their caps (10, 55 and 8). E02 rerun at levels 10 and 14 and E10 at level 8 gave the same numbers, while the infection peak of E07 moved from day 51 to days 56 and 45 with caps of *−*4 and 0. For Figure 6 and Table 4 the programs were run with output intervals of 60 s (E01), 1 s (E02), 50 s (E03), 5 s (E04), 4 min (E05), 30 min (E06), one day (E07), 1 h (E08), 6 h (E09) and 15 min (E10). Figure 6 was plotted with Matplotlib from the `lpps` text logs, which print two decimals in each value’s display unit; the numbers in the text and Table 4 were computed from the same runs repeated with `--tsv`, which prints ten significant digits. The half-times of E01 and of the dense villus of E04 were found by linear interpolation between output points. The sparse villus of E04 still held 8.6 mM of its 10 mM glucose at 600 s, so its half-life of 46 min is extrapolated from the first-order rate of its log-linear decline, and the half-life of E05 is computed from the log-linear slope of the blood concentration between 1 and 4 h. For E01 the analytic half-time follows from the integrated Michaelis–Menten equation, *t*_1*/*2_ = (*K*_*m*_ ln 2 + *S*_0_*/*2)*/*(*k*_cat_*E*) = (50 *µ*M *×* ln 2 + 50 *µ*M)*/*(5 s^*−*1^ *×* 10 nM) = 1,693 s.

### The virtual *E. coli*

The counts of species, reactions and gene loci are those `lppc` reported when compiling version 1.0 of the model from the Life Code library with `lppc` 1.0.0. The compile time, peak memory, world-file size and load time were measured on the whole-cell model, three compiles and three loads each, on a workstation shared with other simulation jobs, so times vary by up to 30%. The unchanged recompile was measured on a human-cell model with `--reuse-unchanged`. For module folding, the antibiotic-responsive *E. coli* dish was run for 400 s of simulated time with and without folding and its pools compared at 400 s.

### Use of AI tools

The authors used Claude (Anthropic), through Claude Code, to draft and revise the text, to write the ten example programs, to write and run the scripts that compiled and ran them and drew Figure 6, and to check statements about the compiler and simulator against their source code. The authors directed this work, checked the scientific content, including every reference, every numerical result and every parameter taken from the literature, against its source, and take responsibility for the paper. Figures 1 and 3 were drawn by the authors, Figures 2 and 4 redraw the content of the authors’ slides in code, Figure 5 is a diagram of the compiler pipeline drawn in code, and Figure 6 was plotted by code from the simulation output. An AI tool is not an author of this work.

## Data availability

The ten example programs of Table 4, the shell script that compiled and ran them, the `lpps` logs behind Figure 6 and the Python scripts that read the logs and drew the figure are provided as Supplementary File 1. It also carries `lppc` and `lpps` 1.0.0 for Linux on 64-bit ARM (aarch64), with a README on installing and running them; with this build the ten programs give logs identical to those of the paper. Supplementary Note 1 gives the L++ language, the compiler and the simulator in detail, with each example and what `lpps` printed for it. The virtual *E. coli* and its validation are described in the companion manuscript [46].

## Acknowledgements

We thank the University of Texas Southwestern Medical Center, where D.K., D.M.L. and C.P. began the development of L++.

## Author contributions

D.M.L., C.P. and D.K. designed L++. R.P. developed `lppc` and `lpps`. D.M.L. and D.K. prepared the manuscript. Omphalos Lifesciences Inc improved the L++ language and developed the whole Life Operating System, including `lppc` and `lpps`, from scratch.

## Supplementary material

**Supplementary Note 1**. The L++ language, the compiler `lppc` and the simulator `lpps`, and the ten example programs with what `lpps` printed for each.

**Supplementary File 1**. The ten programs, the script that ran them, the `lpps` logs and the scripts that drew Figure 6, with `lppc` and `lpps` 1.0.0 for Linux (aarch64) and their README.

