## Supplementary Information for "L++: A Language for Programming Life"


### Supplementary Note 1. The L++ language, the compiler lppc, the simulator lpps, and ten worked examples

L++ is a declarative programming language for describing living systems. A model names molecules, complexes, compartments, cells and the containers that hold them, and states how they react, grow and divide, with native syntax for chemistry, units, space and time. LifeOS is the toolchain that turns L++ into simulations. It has two programs: `lppc`, the L++ compiler, which reads a model and every module the model refers to and builds a simulation module from them (a shared library of generated C++ code plus data files that list the compartments, species and reaction rows); and `lpps`, the L++ simulator, which loads that module, builds the compartment tree and advances it over simulated time. Sections S1.1 to S1.13 document the language as the current `lppc` accepts it, Section S1.14 the compiler, Section S1.15 summarises the grammar, and Sections S1.16 to S1.25 document the simulator.

The note describes the LifeOS source whose newest engine changelog entry (`LifeOS/Docs/CHANGELOG.md`, called CHANGELOG below) is dated 10 November 2026, and the Release builds of that date, `lppc` 1.0.0 and `lpps` 1.0.0, which were run on the files cited here; `lpps --version` prints `lpps (1.0.0 [Release, unknown, 2026-11-10T10:56:33])`, the commit field reading `unknown` because that build was made outside git. Every L++ listing is copied from a file in Life Code, the shared library of L++ models (repository `LifeCode`, revision 9fb99b7), from the LifeOS test folder or from the grammar reference (`LifeOS/Docs/LPP_Grammar`), and its caption gives the path; lines left out are marked `...`. Listings from Life Code unit tests keep their `// { lcctest-... }` comment lines, which `lppc` ignores and the LifeOS test runner (`LifeOS/Test/LPPTest.py`) reads as the test's expected result. Constructs that a design document describes and the source does not build are left out. Concentrations are molar (M), volumes are in litres, lengths in metres and times in seconds of simulated time.

#### The build in Supplementary File 1

Supplementary File 1 holds `lppc` and `lpps` for Linux on aarch64, built on 23 November 2026; `lppc --version` prints `lppc (1.0.0 [Release, unknown, 2026-11-23T02:54:37])`. The runs of Sections S1.27 to S1.36 used the build of 13 November 2026 (`1.0.0 [Release, unknown, 2026-11-13T13:02:36]`), and the shipped build gives the same ten logs byte for byte. All three builds report version 1.0.0. The shipped build differs from what this note describes in these points:

- Braces right after a name are not accepted: `genome{1}`, `genome{n}` and `genome{n:1:3}` stop the compile with `'genome{1}': lppc reads no braces written right after a name.` and the note that such a name, the Nth object of a composite, is not implemented yet. The genome positions and index templating of Section S1.11.2 and Listing S1.12 are therefore not available.

- `protein X` creates neither `X.gene` nor `X.mRNA`, and a line `X.gene = 1` gives the gene its copy (Section S1.7). Listing S1.8 as printed makes no transcript and no protein; with

`Insulin.gene = 1` added it makes the 3 transcripts and 13 proteins at 1,000 s that its test line expects.

- For a base type T that nothing declares (Section S1.10), `T X` and a block `T X { ... }` inside a compartment make X a member of a new type T that has no kind, and a block `T X { ... }` at the top of a file makes X a compartment derived from T; neither makes X a protein.

- A line that ends with an operator stops the compile with `'*' has no operand on its right: ...` (Section S1.1).

- A `.*` or `.+` reference whose module path matches no file stops the compile with `Module '<path>' not found: ...`; one whose module exists but holds no such name still draws the warning of Section S1.8.2.

- `lppc` builds a model's module with no CMake or Ninja (Table S1.9). It runs the C++ compiler that `CXX` names, else `c++` (`clang++` with `--toolchain=clang`), once on the generated C++, which includes only the header `lpp_module.h` that `lppc` writes beside it, and it records the command in `lpp_module_build.json`. `--sim-module-src-dir` and `--simulation-library-dir` are accepted and unused.

The sections named in these points describe the build of 10 November 2026 and say where the shipped build differs.

#### S1.1 Lexical structure and comments

A model is a set of UTF-8 text files with the extension `.lpp`, and each file is a module (Section S1.8). `lppc` reads a file in three steps before parsing it. A preprocessor expands the repetition shorthand `~Species_{N}` into N copies of `~Species` (Section S1.6.1), then finds chemical names, both common names and SMILES strings, and replaces each with a placeholder so that the tokeniser treats it as one token. A hand-written character-class scanner then splits the text into tokens, and a final pass restores the chemical names.

Statements end at the end of a line, and no semicolon is needed. Inside parentheses a statement may run over several lines, so a long reaction can put each term on its own line. An expression cannot be wrapped after a trailing operator: if the continuation line starts with `(`, `lppc` stops (Table S1.10), and if it starts with a name, `lppc` keeps only the first line and reports nothing. The build in Supplementary File 1 stops at the trailing operator itself, with `'*' has no operand on its right: an expression ends at the end of its line, ...`. Several statements of the same kind may share a line when commas separate them, as in `protein ProteinD, ProteinS` or `Ribosome = 6000, 100S = 1000`. A comment runs from `//` to the end of the line, or from `/*` to the matching close of a block comment (star followed by slash); block comments nest, and one still open at the end of a file stops the compile.

Names follow chemistry. Besides letters, digits and `_`, a chemical name may hold `-`, `+`, `'`, `,`, a leading digit, and the parentheses and brackets of a systematic name, so metabolites are written as databases print them: `5,10-methylenetetrahydrofolate`, `(R)-pantoate`, `D-4'-phosphopantothenate`, `N-((R)-4-phosphopantothenoyl)-L-cysteine`, `NAD+`, `Cl-`, `Mg2+`. A dot joins the parts of a qualified name (`TreeOfLife.Bacteria.Ecoli`, `PanB.gene`) and a tilde joins the parts of a complex (`RNAP~RpoD`); both are operators (Section S1.6). A species name that is also a unit spelling with a power digit (`A2`, `m2`) reads as a unit right after a number, and `lppc` retypes it as a species when it follows a stoichiometric coefficient in a reaction, except as the last product of a reaction that has no parameters; a name that is also a unit symbol (`C`, `L`, `V`) as the last operand after `/` reads as that unit.

The token classes are identifiers, chemical names, the nucleotide bases `A`, `G`, `C`, `T`, `U` and `N`, keywords (the object kinds of Table S1.1, parameter names such as `k` and `km`, `if`, `else`, `for`, `return` and the type names `int`, `float`, `double`, `bool` and `string`), integers (`100`), floats (`3.14`, `1e-6`, `0.3e-1`), units (`nM`, `um`, `min`, `h`, `mmHg`), strings in double or single quotes, symbols (`+`, `->`, `~`, `**`, `&&`, `[`, `{`) and the newline that ends a statement. Integer and floating-point literals differ in meaning (Section S1.3). The words `import` and `from` are reserved, and no statement uses them.

#### S1.2 Objects, definition and instantiation

Everything a model names is an object: a molecule, a complex, a compartment, a cell, a reaction, a pathway, a dish. A statement names an object, optionally after a kind keyword that says what the object is, and may add a block `{ ... }` of nested statements, a parenthesised list (for reactions and other processes), a position, a time window and a value. Nesting is scope: an object declared inside a block belongs to that block, and statements at the top of a file belong to a root compartment that the compiler calls `global`. The usual hierarchy is a lab holding dishes, a dish holding cells, a cell holding a cytoplasm, periplasm or membrane, and those holding proteins, reactions, pathways, DNA and RNA.

A block statement with a compartment kind defines a compartment type at the place where it is written, as in `bacterium Ecoli { ... }`. The type gets instances when a container gives it a count (`Ecoli = 100`), when its name stands alone inside a container (`Liver` inside `Human`), or when the block itself is followed by `= n`, which defines and places in one statement (Listing S1.1). A kind keyword without a name opens an anonymous compartment (`petridish { ... }`), and a plain name followed by a block opens a nested compartment with that name. The simulator names each compartment by its path, and its output columns name each species the same way: `petridish.Cell.cytoplasm.A` is species `A` in the cytoplasm of `Cell` in the dish. A `medium` block lists the composition of a growth medium, and a `reference` block records the publication a block rests on (`title`, `doi`, `date`, `doi_url`). Table S1.1 groups the kind keywords; each keyword maps to a block type that decides which statements and parameters the block accepts.

| Group | Keywords |
| --- | --- |
| containers and places | `lab`, `petridish`, `experiment`, `medium`, `container`, `country`, `city`, `building`, `house` |
| organisms, cells and tissues | `organism`, `human`, `hsapiens`, `animal`, `dog`, `virus`, `bacterium`, `cell`, `vesicle`, `organ`, `tissue` |
| parts of a cell | `compartment`, `cytoplasm`, `cytosol`, `periplasm`, `membrane`, `organelle`, `plasm` |
| molecules and their parts | `protein`, `complex`, `RNA` (`rna` is a deprecated spelling), `tRNA`, `DNA`, `gene`, `genome`, `chromosome`, `plasmid`, `operon`, `molecule`, `metabolite`, `glucose`, `domain`, `motif`, `lesion`, `polymerase`, `sigmafactor`, `receptor`, `object`, `atom` |
| processes | `reaction`, `pathway`, `process`, `channel`, `growth`, `division`, `fusion`, `function`, `group` |
| program structure | `main`, `fba`, `reference` |

Table S1.1. Kind keywords.

Besides the keywords, `lppc` starts every compile from a built-in tree of object types: `object` splits into `tangible` (`bounded`, which holds `compartment` and `chemical`, and `boundless`) and `process` (`reaction`, `pathway`, `channel`, `growth`, `group`, `main`, `test`). `compartment` has the children `organism`, `organ`, `tissue`, `cell`, `organelle`, `system`, `skeleton`, `bone`, `vertebra`, `human`, `vesicle`, `bacterium`, `cytoplasm`, `periplasm`, `planet`, `country`, `city`, `building`, `house` and `lab`, which is why `system`, `skeleton`, `bone` and `vertebra`, which are not keywords, declare compartments. `chemical` holds `atom`, `ion`, `solute` and `molecule`, and `molecule` holds `small_molecule` (`H2O`, `NTP`, `adenylate`, `ADP`, `amino_acid`), `macro_molecule` (`DNA`, `mRNA`, `protein`, `rna`) and `gene`. The molecule entries can appear in reactions: two channels written on `ion` and `small_molecule` move a medium's chloride into the cells of `UnitTests/Crossing/Homeostasis.lpp` until dish and cells hold equal concentrations.

```
sun
{
   dimension = (1.4e9, 1.4e9, 1.4e9)
} = 1

earth
{
   dimension = (1.276e7, 1.25e7, 1.25e7)
} = 1
```

Listing S1.1. Two blocks without a kind keyword, each defined and placed with `= 1`. Source: `LifeCode/UnitTests/LPPBookCh1/Code1.15.Unverse.lpp`.

##### S1.2.1 Geometry and placement

A compartment's geometry comes from two properties, `shape` and `dimension`. `lppc` recognises the shape names `rod`, `round`, `sphere`, `ellipsoid` and `box` (with the synonyms `cube` and `cuboid`); a name `lppc` does not know is a box, and so is a compartment that declares no shape, except a `cell`, `bacterium`, `vesicle` or `organelle`, which is then the ellipsoid inscribed in its dimension box. `dimension` is a 3-tuple `(x, y, z)`, the bounding box of the shape; its first component, D0, is the cell length, along which a rod or a box grows. A compartment that declares `dimension` gets `length`, `height` and `depth` objects, with `length` equal to D0, which a reaction or a condition may read and change. The volume follows from shape and dimension (Table S1.2); a line such as `volume = 80 L` compiles, and the compartment volume still comes from `dimension` and `shape` alone. A nested compartment that declares no dimension takes the shape, dimensions, length and volume of its geometry owner, the nearest enclosing compartment that declares one, and a write to its `length` goes to the owner in the same tick; a compartment with no positive dimensions and no owner has a volume of 1 L. A sub-compartment may carry `axial`, a 2-tuple `(a, b)` with `0 <= a < b <= 1` that gives its range along the parent's main axis.

| `shape` value | Volume | Length change at a division with volume fraction f |
| --- | --- | --- |
| `round`, `sphere` | (4/3) pi $(D0/2)^3$, D0 the diameter | times $f^{1/3}$ |
| `rod`, `capsule`, `cylinder` | pi $(D1/2)^2$ D0 | times f |
| `ellipsoid`; no shape on a `cell`, `bacterium`, `vesicle` or `organelle` | (4/3) pi (D0/2)(D1/2)(D2/2) | times f |
| `box`, `cube`, `cuboid`, an unknown name, no shape on any other kind | D0 D1 D2 | times f |

Table S1.2. Shape values as `lpps` reads them, with the volume and the change of `length` at a division (Section S1.12.1). Dimensions are in metres and volumes in litres (the factor 1e3 converts cubic metres to litres).

The species of a compartment fill its volume less the volume of its parts. A part is a child compartment that declares its own `dimension` and is of a kind in the row of Table S1.1 for parts of a cell, of kind `organ`, `tissue`, `system`, `skeleton`, `bone`, `vertebra` or `planet`, or written with no kind keyword: `lpps` takes its volume, times its instance count, out of the parent's volume, and stops with ERROR: the own-geometry parts of '<parent>' take <v> L of its <V> L; a compartment's parts must fit inside it. when the parts take all of it. A child of kind `cell`, `bacterium`, `vesicle`, `organism`, `human`, `hsapiens`, `animal` or `dog`, a place (`lab`, `petridish`, `experiment`, `country`, `city`, `building` or `house`) and a child that declares no dimension leave the parent's volume whole. In example E05 (Section S1.31) the 1.6 L liver is taken out of the 5 L patient, which leaves 3.4 L of blood, and the liver's $10^9$ hepatocytes leave its 1.6 L whole.

A declaration can carry a parenthesised position after its name, and `position` is a 3-tuple that places a compartment in the parent's frame: `L(0, 0, 0, 5 mm) = 0.2 nmol` places a molecule source with a radius and `LabCell(1 mm, 2 mm, 0) = 1` places one cell in a dish. These arguments only place the objects: the dish volume stays whole, so `L` reads 0.2 uM (0.2 nmol in a 1 cm cube), and `LabCell` stays a single instance.

#### S1.3 Species, units and quantities

A species is an object that holds an amount: a small molecule, an ion, a protein, a complex, a gene copy, a transcript. It comes into existence through a value line (`ATP = 2 mM`), a kind declaration (`protein ThyA = 0.0`, `DNA genome`) or its first appearance in a reaction. The form of the number on a value line decides how the amount is stored (Table S1.3). An integer without a unit is a count of molecules and a floating-point number without a unit is a concentration in mol/L, so `A = 1` is one molecule and `A = 1.0` is 1 M. A count cannot become negative, so a value that may go below zero needs a decimal point.

| Written | Stored as | Example |
| --- | --- | --- |
| integer, no unit | a count of molecules | `RpoD = 1077`, `rRNA16S.gene = 7` |
| float, no unit | a concentration in M | `A = 1.0` is 1 M, `molecule_5 = 1e2` is 100 M |
| number with a concentration unit | a concentration | `ATP = 2 mM`, `PanE = 23.2 nM` |
| number with an amount unit | an amount, read as a concentration over the compartment volume | `L(0, 0, 0, 5 mm) = 0.2 nmol` reads 0.2 uM in a 1 mL dish |
| number with another unit | that quantity | `dimension = (2 um, 1 um, 1 um)`, `v = 2 nm`, `body_temperature = 37.0 C` |

Table S1.3. How a value line stores its number.

A unit is an optional SI prefix followed by a unit name and, for squares and cubes, a trailing `2` or `3` (`m2`, `cm3`), written after the number with a space; `42C`, with no space, stores 0. The seven SI base quantities are present, with the gram as the mass unit. Time is in seconds unless a unit says otherwise, and rate constants are per second. The spellings by quantity are: concentration `M`; amount of substance `mol`; length `m`; mass `g`; time `s`, `sec`, `min`, `h`, `day`, `month` (`mon`) and `year` (`yr`); volume `L`; temperature `K`, `C` (Celsius) and `F` (Fahrenheit); electric current and voltage `A` and `V`; luminous intensity `cd`; rotation and centrifugal force `rpm` and `G`; pressure `mmHg`; heartbeats `beat`; fraction `%`; and the clinical concentrations `mmol/L` and `mg/dL`. The prefixes are `Y`, `Z`, `E`, `P`, `T`, `G`, `M`, `k`, `h`, `da`, `d`, `c`, `m`, `u`, `n`, `p`, `f`, `a`, `z` and `y`, so `uM` is micromolar, `um` micrometre, `nmol` nanomole and `mL` millilitre.

A quantity has one unit. When a constant expression multiplies or divides a quantity by plain numbers, `lppc` folds it at compile time and keeps the unit: `2 * 5 uM` is 10 uM, and `vc = 600 / 2 min / 5` is a rate of one per second. A product or a quotient of two real units does not fit one unit, apart from `mmol/L` and `mg/dL`. `lppc` has no dimensional analysis beyond this folding. It reads the number of a kinetic parameter as its SI value and does not check that the value has the dimension the parameter's role expects.

#### S1.4 Assignments, initial values and time windows

A value line `Name = expression` sets the starting amount of a species or the value of a property. The expression may use numbers, units, other names that hold constants, and arithmetic. When several value lines set the same object, the one applied last wins. A line `X.volume_invariant` keeps `X` out of the dilution that follows cell growth while reactions still consume and produce it (Section S1.21). A value line can also hold text, as in `RplA.UniProt = "P0A7L0"`. A value line whose right side reads another declared object is a live formula: `lppc` compiles every place that reads the name into a read of the expression's current value. The inline parameters of a reaction must be constants: a `k =` or `v =` that names a live formula, or a species that has time windows, stops the compile with a message that suggests a parameter function, while a name that holds a plain constant folds. A primed name on the left of a value line sets a constant rate of change: `lppc` turns `X' = c` into a reaction named `X'` that consumes `X` with `v = -c`, so `V' = -1.0 / (1.0 year)` lowers `V`, declared as 1.0 M, by 1 M per year, and the right side must fold to a constant.

Brackets after a name schedule a value in simulated time (Table S1.4). Every bound is a number, with or without a unit; a name in a bound is not read as a time. A holding window pins the value at every step, so reactions cannot move it while the window is open. When a window closes, the species is free again and keeps its last value until reactions or another assignment change it, except that a species with a `[:]` line returns to that value (with `IP3[:]  = 0.0 uM` and `IP3[20:60] = 0.7 uM`, `IP3` drops back to 0 after its window, while `CO2`, which has no `[:]` line, keeps the 5 uM of `CO2[30:50] = 5.0 uM`). Listing S1.2 shows three of the forms. A periodic form sets the value at each period and leaves the species free between settings, which is how a repeated dose is written: `[2::5]` sets the value at t = 2, 7 and 12 s and `[2:9:3]` at t = 2, 5 and 8 s.

| Form | Effect |
| --- | --- |
| `X[t] = v` | sets X to v once, at time t |
| `X[a:b] = v` | holds X at v at every step from a until b |
| `X[a:] = v` | holds X at v from a to the end of the run |
| `X[:b] = v` | holds X at v from the start until b |
| `X[:] = v` | holds X at v for the whole run (a boundary condition) |
| `X[a::p] = v` | sets X to v at a and again every p after |
| `X[a:b:p] = v` | sets X to v at a, a + p, a + 2p and so on while the time is at most b |

Table S1.4. Time-window assignments.

```
L[:60] = 40 nM
L[20:40] = 20 nM
L[0::7] = 80 nM

reaction R(L -> L2, k = 0.01)

// { lcctest-simulation-time 100 }
```

Listing S1.2. An open-start window, a closed window and a periodic setting every 7 s on one species. Source: `LifeCode/UnitTests/Basic/TimedObjects.lpp`.

`lppc` writes each assignment as an entry with a start time (0 when omitted), an end time (-1, meaning none, when omitted; equal to the start for a single time `[t]`), a repeat period (0 when omitted) and a value with its unit. At load, `lpps` groups the entries into checkpoints keyed by start time. At a checkpoint, every entry due there sets its object in the declared unit (a counted protein receives whole molecules by random rounding); when two entries for one object fall on one checkpoint, the one later in the list wins. When the compartment chooses its next tick, each entry of the current checkpoint whose end time lies beyond that tick is carried to the next checkpoint, at the end of the tick for a window or one repeat period later for a repeating entry, and the tick is shortened to land on the next checkpoint. A window is therefore re-pinned at every tick boundary from its start until its end, and a repeating entry is set once per period. Values are applied after each tick, at the tick's end time, before the next tick and its output; the initial checkpoint is applied at load. A clamp without an end still feeds the compartment throttle (Section S1.19).

#### S1.5 Reactions and rate laws

A reaction is written `reaction Name(left -> right, parameter = value, ...)`. The keyword `reaction` is required, and a bare `Name(A -> B, k = 0.1)` does not compile. The arrow `->` is the only arrow: reversibility comes from a reverse rate constant, and `B <-> C` stops the compile (Table S1.10). Each side is a sum of terms, each term an optional stoichiometric coefficient and a species (`2 ATP + NADH`, `0.5 A`); coefficients default to 1 and may be fractional. A side may be empty, which writes a source (`-> X`) or a sink (`X ->`). A species that appears on both sides with the same coefficient is a catalyst or a template: the reaction does not change it, and it sets the number of copies that fire for a fixed-velocity reaction (Section S1.5.1). The name of a reaction may repeat in one compartment, and `lppc` keeps every copy. When the world build expands a compartment's reactions, a row with the same name, the same terms and coefficients, the same `km`, `ki` and `ks` entries and the same enzyme as a later row is dropped, so the later declaration stays.

```
// Kinetic parameters (manually added)
reaction R1(A -> B, k = 0.1)
reaction R2(A + B -> C, k = 1e-3, kr = 1e-5)
reaction R3(E + S -> P, k = 100, km = [[S, 0.5 mM, 1]])
...
reaction R_biomass_sink(M_biomass -> , v = 0.0088)
reaction R_glucose_source( -> M_glc, v = 0.05)
```

Listing S1.3. Reactions with rate parameters, and a sink and a source. Source: `LifeOS/Docs/LPP_Grammar/02-constructs.md`.

Table S1.5 lists the rate parameters. A `reaction` and a reaction inside a `protein` or `RNA` block accept all of them; `growth` accepts `v` and `k`; `channel` accepts the equation alone; `division` and `fusion` accept a condition or an equation and no rate parameter. A known parameter outside its block's set stops the compile, and an unknown name draws a warning and is skipped (Table S1.10). A Hill exponent is written as the third element of a `km`, `ks` or `ki` entry; `n = 2` written as a parameter of a reaction draws `WARNING: Unsupported parameter n` and is skipped. When nothing sets them, `k`, `kr`, `v`, `vc`, `kir` and `kd` are 0 and `g` is 1. Two consequences follow: a reaction with `km`, `ki` or `ks` but neither `k` nor a fixed velocity never fires, and a reaction with no reactants never fires under `k`, because its mass-action product is empty, so a source needs `v`, `vc` or a function.

| Parameter | Value | Role |
| --- | --- | --- |
| `k` | number | forward rate constant; with `km` entries, the catalytic constant |
| `kr` | number | reverse rate constant |
| `km` | `[S, Km]`, `[S, Km, h]`, or a list of such entries; a plain number applies to the first reactant | Michaelis constant of species S, with Hill exponent h as the third element (default 1) |
| `ks` | entries `[A, Ks]` or `[A, Ks, h]`, as for `km` | activation: the rate is multiplied by $1 + (\mathrm{A}/\mathrm{Ks})^{\mathrm{h}}$ |
| `ki` | entries `[I, Ki]` or `[I, Ki, h]`, as for `km` | inhibition: the rate is divided by $1 + (\mathrm{I}/\mathrm{Ki})^{\mathrm{h}}$ |
| `g` | number | multiplies every stoichiometric exponent of the mass-action products |
| `kir` | number | irreversibility: a net reverse rate is multiplied by $10^{-\mathrm{kir}}$, and `kir >= 5` stops it |
| `v` | number, M/s | fixed velocity |
| `vc` | number, molecules per second | fixed velocity in whole events, per copy of the catalyst; takes precedence over `v` |

| Parameter | Value | Role |
| --- | --- | --- |
| `kd` | number | recorded by `lppc` in a table for reactions of the form `A + B -> C`; the rate law does not read it |

Table S1.5. Reaction parameters.

##### S1.5.1 The rate law

`lppc` records the parameters of each reaction, and `lpps` assembles one rate law, shared by all rows, from whichever parameters the reaction carries (Listing S1.4). Each `km`, `ki` or `ks` entry is a triple of species, constant and Hill exponent h; `km` entries whose species is a reactant act on the forward rate, and those whose species is a product act on the reverse rate.

```
net rate   r  = (Vf - Vb) / D_km / P_ki * P_ks                             (M/s)

forward    Vf = k * [E] * prod_i [X_i]^(g * n_i)      mass-action row, no km entries
           Vf = k * [E] * prod_j ([S_j]/Km_j)^h_j     km entries on reactants
           Vf = vc (if set, else v) * [E] * count(C)  fixed-velocity row, C its catalyst
           Vf = 0                                     km entries on products only
reverse    Vb = kr * [E] * prod_i [Y_i]^(g * m_i)     mass-action row, no km entries
           Vb = kr * [E] * prod_l ([P_l]/Km_l)^h_l    km entries on products
           Vb = 0                                     every other row

D_km = prod_j (1 + ([S_j]/Km_j)^h_j)                                  km on reactants
D_km = prod_j (1 + ([S_j]/Km_j)^h_j) + prod_l (1 + ([P_l]/Km_l)^h_l) - 1   km on both sides
P_ki = prod (1 + ([I]/Ki)^h)        P_ks = prod (1 + ([A]/Ks)^h)

if r < 0 and kir > 0:  r = r * 0.1^kir,  and r = 0 when kir >= 5
```

Listing S1.4. The rate law of one row. [E] is the concentration of the row's enzyme when one is linked, else 1; n_i and m_i are stoichiometric coefficients; terms with no entries are omitted.

The enzyme of a reaction is the protein whose block holds it (`protein HL { reaction ...  }`, or `ProteinD PanB { reaction ...  }` for a member of a protein type), and the same holds for the protein-as-reaction form, where the parenthesised list belongs to the protein statement itself (Listing S1.5). With an enzyme, `k` is the catalytic constant and the maximal rate is k[E]; without one, nothing multiplies the rate and `k` acts as the maximal rate. The enzyme factor multiplies forward and reverse rates alike.

```
protein Enzyme1(glucose ->, k = 10, km = 1)
Enzyme1 = 1.0
glucose = 1.0
```

Listing S1.5. The protein-as-reaction form: `Enzyme1` catalyses the removal of glucose with Michaelis-Menten kinetics, `km = 1` applying to the first reactant. Source: `LifeCode/UnitTests/GeneralReactions/MichaelisMentenReactions.lpp`.

Mass action uses each reactant's concentration raised to its stoichiometric coefficient times `g`. When a reaction has `km` entries, only the listed species enter its rate: the mass-action product of the other operands is not formed. A species on both sides counts in both lists, and a direction with no entry contributes nothing. With h = 1, a single `km` entry on the substrate and no `ks` or `ki` entry give the Michaelis-Menten form k[E][S]/(Km + [S]), and several `km` entries multiply independent saturation terms. A `ki` entry is a non-competitive inhibition with Hill exponent h.

A catalyst is a species on both sides of a row with the same coefficient; it multiplies the `v` or `vc` of that row by its count, and enters a mass-action row through the concentration product like any reactant. A reaction with `v` or `vc` runs at that fixed velocity and has no reverse term, because the mass-action product is skipped and `k` and `kr` do not enter. `v` is a molar rate in M/s. `vc` counts events per second: in each tick `lpps` multiplies it by the tick length, by the catalyst's count and, when an enzyme is linked, by the enzyme's molecule count, rounds the result at random to whole firings and converts the firings to molar for the stoichiometric update, so a `vc` reaction fires vc times per second for each copy of its catalyst, whatever the reactant amounts, until a reactant runs out. A `km` entry on a fixed-velocity reaction divides the rate by D_km, so that by default it acts as an inhibition 1/(1 + [S]/Km); with the environment variable `LPPS_VC_KM` set when `lpps` runs, the numerator prod $([S]/Km)^h$ is included and the row saturates in each listed species. The variable is off by default, and any value, 0 included, turns it on.

A `channel` is a transport reaction between the enclosing compartment and the current one, written `channel Name(out.X -> X)` with no rate parameter. Its velocity is (C_out - C_in) / 100 M/s when the osmolarity difference between the outer and the inner compartment has the same sign as the concentration difference, and 0 otherwise; a compartment's osmolarity is the sum, in molar, of its COUNT and CONCENTRATION objects outside the `out.` mirrors. Each reaction model evaluates its rows once per tick: it runs its parameter functions, computes forward and reverse rates for every row, multiplies the net rates by the tick length and sets any NaN or positive infinite rate to 0; rounding and caps follow (Section S1.19), and the rows' changes go into the compartment's delta buffer.

##### S1.5.2 Parameter functions

When a rate must change during the run, a function block placed right after the reaction supplies it. The block's name is a parameter name followed by `_function`: a `k_function` or `kr_function` returns a rate constant and keeps the mass-action or `km` form around it, a `v_function` returns a velocity in M/s, and a `vc_function` a velocity in molecules per second, rounded to whole events; the last two give the row a fixed velocity for that step. The parser accepts any name of that form, but `lpps` applies only `k`, `kr`, `v` and `vc`, so a function named for any other parameter runs without effect on the rates. In every tick, before rates are computed, each such function runs and its return value replaces the parameter. A body can assign local variables (`k = 0.0`), branch with `if` and `else`, loop with `for` (Section S1.9), call the built-in functions of Table S1.6, and read any species or property in scope, including dotted names (`DnaA.gene.length`), species of a child compartment (`inside.K`) and species of other compartments through `out.` (Listing S1.6). Values read in a body are SI values: a concentration in M, a count in molecules. An assignment in a body to a declared species sets that species.

A `v_function` is kept for fluxes that no parameter combination expresses, such as a rate that reads another compartment. For a species declared as a count, `vc_function` is the matching block: a `v_function` returns M/s, so a body that returns a count-based value is off by Avogadro's number times the volume, and `lpps` prints a `[unit-hazard]` line once for a `v_function` on a row typed by a count species. A `v_function` must follow a reaction, a growth or a protein, and a read of a name that some compartment running the function lacks is a compile error. Inside a body, `time` is the simulated time in seconds, `clock` the time of day (`time` modulo 86,400 s) and `dt` the compartment's current step in seconds (Table S1.6); the engine applies rate times `dt` to each species at each step, so a body that returns `X / dt` applies exactly X per step at any step size.

| Name | Value |
| --- | --- |
| `time` | simulated time, s |
| `clock` | time of day: `time` modulo 86,400 s |
| `dt` | the compartment's current step, s (read only) |
| `pi` | the constant pi |
| `min(a, b)`, `max(a, b)` | the smaller, the larger |
| `pow(x, y)`, `exp(x)`, `sqrt(x)` | power, exponential, square root |
| `ln(x)`, `log(x)`, `log(x, b)` | natural logarithm, base-10 logarithm, base-b logarithm |
| `round(x)`, `floor(x)`, `ceiling(x)` | rounding |

| Name | Value |
| --- | --- |
| `sin`, `cos`, `tan`, `asin`, `acos`, `atan`, `atan2(y, x)`, `sinh`, `cosh`, `tanh` | trigonometric and hyperbolic functions, in radians |
| `rand(a, b)`, `random(a, b)` | a uniform random number between a and b |
| `normal(m, s)` | a normal random number with mean m and standard deviation s |
| `conc(X)`, `count(X)` | X as a concentration (M) or as a count, converted with the volume of the compartment that holds X |

Table S1.6. Built-in names and functions in function bodies.

```
reaction HepaticClearance(Drug ->)
v_function
{
    return 1.019e-2 * out.Blood.Drug   // cross-compartment coupling: no native param
    expresses this
}
```

Listing S1.6. A `v_function` coupled to a species of another compartment. Source: `LifeOS/Docs/LPP_Grammar/02-constructs.md`.

#### S1.6 Operators and sigils

A small set of symbols carries much of the biological meaning of a model. The tilde builds a complex (has-a, `RNAP~RpoD`, `PanB.gene~RNAP~RpoD`) and `~Species_{N}` repeats a partner (`RMF.mRNA~Ribosome_{10}~ppGpp`), the colon names a state (is-a, `protein:misfolded`), the dot a qualified name (`OmpF.gene`, `inside.K`, `Convert.Step.k`, `TreeOfLife.Bacteria.Ecoli`), and `out.` the enclosing compartment (`out.D-glucose`, `out.GI.statin`). Besides the arrow `->` and the `+` between reaction terms, brackets after a name give a time window (`H+[:] = 1.2 mM`, Section S1.4), braces after `genome` a position or an index binding (`genome{n:1:3}`, Section S1.11.2; the build in Supplementary File 1 rejects them), and a prime after a name a constant rate of change (`V' = -1.0 / (1.0 year)`, Section S1.4). The wildcard forms of module references, and the collective term and the named group of template reactions, are described with modules and templates (Sections S1.8.2 and S1.11.1).

##### S1.6.1 Complexes, repetition and states

`A~B` is a complex of the species `A` and `B`, a species of its own with its own amount. Its name lists its parts, and chains go to any depth (`gene~RNAP~RNAPAuxiliary`, `DnaX~DnaN~DnaE`). Parentheses may group the parts, as in `(Ga~GDP)~Gb = 10 nM`. A complex that holds a gene counts toward that gene: at division the free gene and every complex that contains it are pooled and halved together (Section S1.12.1). The parser also accepts the directional forms `~-`, `~@` and `~|` (left, anterior and superior association), which no Life Code model uses. The suffix `_{N}` after a partner repeats it: before tokenising, the preprocessor expands `mRNA~Ribosome_{10}` into `mRNA` followed by ten `~Ribosome` terms, which is how Life Code writes polysomes.

`X:tag` is the species X in the state `tag`. The tag is a literal and needs no declaration, states chain (`protein:misfolded:oxidized`), and each state gets its own pool. A reaction written on a type with a state, such as `protein -> protein:misfolded`, expands into one reaction per protein, so `RpoS:misfolded` and `FtsZ:misfolded` stay separate pools. The tilde and the colon answer different questions: `~` joins two species into a complex (has-a), and `:` names a form of one species (is-a). Written with a tilde, `protein -> protein~misfolded` would be a silent mass sink. Inside the braces of `genome{n:lo:hi}`, which the build of 10 November 2026 accepts and the build in Supplementary File 1 rejects (Section S1.11.2), the colons belong to the index, so only a colon after an object outside braces reads as a state.

##### S1.6.2 Qualified names and compartments

A dot joins the parts of a name. After a species it names an attribute that is itself an object: `X.gene` and `X.mRNA` (Section S1.7), the sequence-position properties `.distance`, `.length`, `.theta` and `.phi` (Section S1.11.3), or any name a model chooses, such as `IS1.copy` or `RplA.UniProt`. After a compartment it reaches a child (`inside.K` is the potassium of the child compartment `inside`), after a reaction a parameter (`Convert.Step.k`, Section S1.8.4), and in a module path it separates directories (Section S1.8.1). The prefix `out.` names the enclosing compartment: `out.D-glucose` in the cytoplasm is the glucose outside the cell, and through the enclosing compartment it reaches a sibling, so `out.GI.statin` in the blood is the drug in the gut. Reactions with an `out.` term move matter across the boundary between the two compartments, and a function body may read `out.` species as well.

##### S1.6.3 Arithmetic, comparison and precedence

Expressions use the arithmetic operators `+`, `-`, `/` and `%` (the floating-point remainder), multiplication and power, the comparisons `<`, `<=`, `>`, `>=` and `==`, the logical operators `&&` and `||`, and the bitwise `&` and `|`. Unary minus applies to any operand (`-a`, `-(a - b)`). The current `lppc` has no not-equal operator: in `if (X != 1)` the parser stops at the `!`. `lppc` builds every expression by precedence with a shunting-yard pass (Listing S1.7). All groups associate to the left except power and the assignments, so `a - b - c` is `(a - b) - c` and `2 ** 2 * 3 + 1` is 13.

```
tightest   .                      qualified names
           ~  ~-  ~@  ~|          association
           ++  --                 in a for header only (Section S1.9)
           **                     power, groups to the right
           *  /  %
           +  -
           <  <=  >  >=
           ==
           &
           |
           &&
           ||
           ->                     reaction arrow
loosest    =  +=  -=  *=  /=      assignment, groups to the right
```

Listing S1.7. Operator precedence, tightest first. Source: `LifeOS/Docs/LPP_Grammar/01-pipeline.md`.

#### S1.7 Proteins and the central dogma

A protein is declared with `protein X`, optionally with an amount (`protein ThyA = 0.0`) or a block of the reactions it catalyses (Section S1.5.1). In the build this note describes, every protein comes with two more species: its gene `X.gene`, with one copy, and its transcript `X.mRNA`, with none, unless the model sets them (Listing S1.8). The build in Supplementary File 1 creates neither for `protein X`, and a model gives the gene its copy with `X.gene = 1`. The three names follow one gene through the central dogma: `OmpF.gene` is the DNA, `OmpF.mRNA` the transcript and `OmpF` the folded product. `RNA X` declares a gene product that is an RNA, such as a ribosomal RNA (X is the RNA itself, `X.gene` its gene, and the model writes no translation for it), and `tRNA X` a transfer RNA in the same way. `complex X` declares an assembled complex, which has no gene and no transcript, and `DNA X` a DNA species; Life Code declares the chromosome as `DNA genome` so that a read of the `protein` type does not count it. A model seeds the products of a gene by naming them: `PanB.mRNA = 2` seeds two transcripts, `PanB.`

`mRNA~Ribosome_{10}~RibosomeAuxiliary = 4` four polysomes, and a gene with several copies gets `X.gene = n` (`rRNA16S.gene = 7`).

```
bacterium Ecoli
{
   shape = rod
   dimension = (2 um, 1 um, 1 um)

   reaction TranscriptionInitiation(RNAP + gene -> RNAP~gene, k = 2e6, kr = 1e-1)
   reaction Transcription(RNAP~gene + 1000 NTP -> RNAP~gene + mRNA, vc = 0.1)
   reaction RNADegradation(mRNA -> 1000 NTP, k = 1e-2)

   NTP = 100000
   RNAP = 50

   reaction TranslationInitiation(Ribosome + mRNA -> Ribosome~mRNA, k = 2e6, kr = 1e-1)
   reaction ProteinSynthesis(Ribosome~mRNA + 300 amino_acid -> Ribosome~mRNA + protein, vc =
    0.1)
   reaction ProteinDegradation(protein -> 300 amino_acid, k = 1.3e-1)

   amino_acid = 30000
   Ribosome = 300
   protein Insulin = 0 // default: Insulin.gene = 1 and Insulin.mRNA = 0
} = 1

// { lcctest-simulation-time 1000 }
...
// { lcctest-validate-result {"Ecoli.Insulin.mRNA": {1000: 3}, "Ecoli.Insulin": {1000: 13}} }
```

Listing S1.8. A complete central dogma written over the tokens `gene`, `mRNA` and `protein`. Each reaction expands for every gene, transcript or protein in the cell; here the only one is `Insulin`, whose gene and transcript the build of 10 November 2026 adds with one copy and none. The test expects about 3 transcripts and 13 proteins at 1,000 s. With the build in Supplementary File 1 the listing as printed makes no transcript and no protein, because `Insulin` has no gene; with the line `Insulin.gene = 1` added after `protein Insulin = 0`, it makes 3 transcripts and 13 proteins at 1,000 s. Source: `LifeCode/UnitTests/CentralDogma/CentralDogmaGene.lpp`.

A whole-genome model has thousands of genes, so it writes the reactions of transcription and translation once per class of gene. A class is a protein type (Section S1.10): `protein ProteinD` declares the type and `ProteinD PanB` makes PanB a member. Life Code's *E. coli* and *A. baumannii* models use seven classes, one for each sigma factor of RNA polymerase, named after the sigma that transcribes its genes: `ProteinD` for sigma-70 (RpoD), `ProteinS` for sigma-38 (RpoS), `ProteinH` for sigma-32, `ProteinE` for sigma-24, `ProteinN` for sigma-54, `ProteinA` for sigma-28 (FliA) and `ProteinI` for sigma-19 (FecI). These names belong to Life Code; `lppc` treats `ProteinD` like any other type. `ClosedComplex` written on `ProteinD.gene` expands into one reaction per member of `ProteinD` in the compartment: the sigma-70 holoenzyme `RNAP~RpoD` docks at that gene's promoter. `OpenComplex`, `RNAElongation`, `RNAPRelease` and `RNADegradation` follow, the last three written on the bare tokens `gene` and `mRNA`; in each expanded row the gene, its complexes and its transcript belong to the same protein, so the elongation complex of PanB makes `PanB.mRNA`. Translation follows the same pattern with `RibosomeBinding`, `ProteinSynthesis` and `ProteinDegradation`. All of these are reaction names chosen by Life Code, and the language gives them no special meaning.

#### S1.8 Modules, imports, scope and namespaces

##### S1.8.1 Module names and the search path

Every `.lpp` file is a module. Its name is its path relative to an include directory, with the separators replaced by dots and the extension dropped: under the root `LifeCode/`, `Reactions/BacterialChemotaxis.lpp` is the module `Reactions.BacterialChemotaxis`. A file that shares the name of its directory takes the directory's name, so `TreeOfLife/Bacteria/Ecoli/Ecoli.lpp` is the module `TreeOfLife.Bacteria.Ecoli`. `lppc` builds the list of include directories, removes duplicates, walks every directory recursively and records each `.lpp` file under its module name. The list holds, in this order, the directory of the entry file; `-p` / `--projectdir`, by default the directory of the first source file; `--lifecodedir`, by default `LIFECODE_DIR`, else the launch directory or its nearest ancestor named `LifeCode`, else the `LifeCode` tree of the LifeOS checkout `lppc` was built from; and each `-i` / `--moduledir`, in command-line order. The walk skips folders whose name starts with a dot and folders named `SimLogs` or `SimCompiled`. When two directories hold the same module name, the one later in the list wins, so a directory given with `-i` overrides the module of the same name under `--lifecodedir`.

##### S1.8.2 Referring to a module

L++ has no import statement. A module loads when its dotted name appears in one of four positions outside parentheses: as the first name on a line, as the first name after a comma, as the first name after `=`, or inside braces after `=`. Names inside parentheses, such as reaction terms and function arguments, never load a module. For each such name `lppc` finds the longest prefix that is a module, looking first relative to the directory of the current module and then from the include directories, and tokenises the module if it is new; the new module's names are processed the same way until no new module appears. Inside `TreeOfLife/Bacteria/Ecoli/Cytoplasm.lpp`, the line `CentralDogma.Transcription` therefore loads `TreeOfLife/Bacteria/Ecoli/CentralDogma/Transcription/Transcription.lpp`. A name that matches no module loads nothing and produces no message; only a `.*` or `.+` reference that resolves to nothing draws a warning (Table S1.10). In the build in Supplementary File 1, such a reference whose module path matches no file stops the compile.

What a reference does depends on its form (Table S1.7). A `pathway` referenced by name adds its objects and reactions to the compartment that names it, and its reactions carry the name of their source module as a tag. A named block that is not a pathway, such as Life Code's `Core { ... }`, is usually brought in with `.*`, which copies every definition in the block into the importing scope.

| Form | Effect | Example |
| --- | --- | --- |
| `Path.Name` on its own line | brings in the definition `Name` of the module; a pathway adds its reactions to the current compartment | `CentralDogma.Transcription` |
| `Path.Name.*` | copies every definition of `Name` (or of the module) into the current scope | `TreeOfLife.Bacteria.Ecoli.Cytoplasm.Core.*` |
| `Path.Name.+` | the same, leaving out the module's `main` block | `UnitTests.ModuleImport.Ecoli.+` |
| `Path.Name Alias` | makes the definition available under the local name `Alias`; a count line or a bare mention in a container places instances | `TreeOfLife.Bacteria.Ecoli Ecoli` |
| `Alias.Rest` after an alias line | expands `Alias` to the full path | `Metabolism.Glycolysis` after `TreeOfLife.Bacteria.Ecoli.Metabolism Metabolism` |

Table S1.7. Forms of a module reference.

##### S1.8.3 Scopes and name resolution

Every named block opens a scope with a symbol table, and a name declared twice in one scope keeps its first declaration, with no message. After all modules are parsed, `lppc` resolves each name by expanding an alias found up the scope chain, looking it up in the current scope and its ancestors (descending into children for a dotted name), and finally looking in the imported module whose name is the longest prefix of the full name, also trying the scope whose last part repeats (the `Ecoli/Ecoli.lpp` case).

##### S1.8.4 Instances, derivation and parameter overrides

A module path followed by a local name makes the module's definition available under that name, and a count places instances (Listing S1.9). Writing an existing instance's name as if it were a kind, `BaseCell FastCell { ...  }`, builds an independent copy of the same definition and applies the block's statements to the copy. Inside such a block, a dotted path to a reaction parameter, `Convert.Step.k = 1e-1`, overrides that parameter of the copy's compiled reaction; the path may be unqualified, fully qualified or computed from another instance's parameter. Overrides apply to `k`, `kr`, `kir`, `v` and `vc`; a path that names another parameter, or no parameter at all, is ignored with a warning (Table S1.10). The same override works inside a loop of a container, which gives each copy its own value.

```
UnitTests.InstanceDerivation.ConvertCell BaseCell

BaseCell FastCell
{
   Convert.Step.k = 1e-1
}

main
{
   BaseCell = 1
   FastCell = 1
}
```

Listing S1.9. Instantiation under a local name, derivation of a second instance with a hundredfold rate constant, and placement of both in `main`. `ConvertCell` is a cell whose pathway `Convert` holds `reaction Step(A -> B, k = 1e-3)`. Source: `LifeCode/UnitTests/InstanceDerivation/BasicDerive.lpp`.

#### S1.9 Control flow and loops

Function bodies (Section S1.5.2) and user functions use C-style control flow with Python-style line ends. The grammar reference gives the shapes of `if`, `else if`, `else` and `for` (Listing S1.10). A condition sits in parentheses and may combine comparisons with `&&` and `||`, with units on the literals (`clock <= 2 h || clock >= 23 h` is true between 23:00 and 02:00 of each simulated day). Each branch and loop body sits in braces. A `for` header has three clauses separated by semicolons, and its increment clause is the one place where `++` and `--` are accepted; anywhere else they stop the compile (Table S1.10). Local variables need no declaration: a bare assignment such as `s = 0` creates one. The body of a parameter function ends with `return` and a value; a user function needs no `return`.

```
if (condition) { ... }
else if (condition) { ... }
else { ... }

for (i = 0; i < 10; i++) { ... }
```

Listing S1.10. The shapes of conditionals and counted loops. Source: `LifeOS/Docs/LPP_Grammar/04-control-special.md`.

A `for` loop may also stand at compartment scope, where it repeats declarations, as in a `lab` that declares ten petri dishes in a loop, each holding an *E. coli* whose growth velocity depends on the loop variable (`Ecoli.CellGrowth.v = (10 - i) * 0.2 nm`, `LifeCode/Experiments/Microbiology/PopulationGrowth.lpp`). A `function Name() { ... }` block at compartment scope holds statements that set compartment variables (for example `speed = 0.25 um`); `lppc` compiles it as a classic function, which `lpps` runs at every step.

#### S1.10 Types and inheritance as built

A type is an object that other objects are declared under. The statement `T X` makes X a member of T, and so does a block statement `T X { ... }` or a list `T X, Y, Z`. T can be a kind keyword (`protein`, `DNA`, `gene`), a type a model declares (`protein ProteinD`, then `ProteinD PanB`), or any object that has members, so types nest: in Listing S1.11, `A` and `B` are members of `U`, and through `U` of `T`. A membership holds wherever X was first created and in every compartment, and an object can belong to several types when their kinds fit together; a DNA type and a protein type cannot share a member, which stops the compile. A reaction written on a type runs for every member present in its compartment: in Listing S1.11, the one reaction `Use(T -> , k = 0.01)` consumes both `A` and `B`, while `C`, which belongs to neither type, keeps its amount.

```
bacterium Cell
{
   shape = rod
   dimension = (1 um, 1 um, 1 um)

   cytoplasm
   {
      T = 0.0 uM
      T U = 0.0 uM
      U A = 100 uM
      U B = 100 uM
      C = 100 uM
      reaction Use(T ->, k = 0.01)
   }
}
```

Listing S1.11 (excerpt). Nested types and a reaction written on the outer one. At 50 s, `A` and `B` hold 60.50 uM and `C` 100 uM. Source: `LifeCode/UnitTests/Types/NestedTypes.lpp`.

A function that reads a type name reads the total of its members in the compartment that runs it, and so does a type named in a division or fusion condition. Free members and states count once, complexes once per position that holds a member, and `T.gene` reads the members' genes and the complexes that hold them. `conc(T)` and `count(T)` state the unit of the read. Without them, `lppc` takes the unit from what the read is combined with (a whole number makes it a count; a floating-point number, a number with an exponent or a concentration makes it a concentration; another object gives that object's unit), then from the members' shared unit, and stops with an error that asks for `count(T)` or `conc(T)` when neither decides. A function that writes to a type is a compile error.

A base that nothing declares gets a rule of its own. In the build this note describes, where `lppc` would otherwise create a missing base `T` for `T X`, it compiles X as `protein X` and warns (Table S1.10). This happens for a block statement `T X { ... }` when no T is visible where it is written, and for a block-less `T X` when T occurs nowhere else in the model; a block-less `T X` whose T occurs elsewhere stays a membership. The build in Supplementary File 1 makes no protein of X. A block-less `T X`, and a block `T X { ... }` inside a compartment, make T a type of its own with no kind and no quantity and X a member with its own amount, and the reactions of such a block run with X as their enzyme. A block `T X { ... }` at the top of a file makes X a compartment derived from T, which becomes an empty compartment type, so the block's reactions run inside X. Each case draws a warning that says what `lppc` made of T and X. Today a type keeps objects of its own: a line `T = 5` or `ProteinD.gene = 0` sets the type's own object and leaves the members alone, and a reaction written on a type also has a row on that object, which is why Life Code sets the gene of each class to zero. A built-in is-a map of kinds classifies them and grants nothing: gene, chromosome and plasmid are DNA, mRNA is RNA, and DNA, RNA and protein are molecular entities.

#### S1.11 Template reactions and genome index templating

##### S1.11.1 Template reactions

A reaction written on a token that stands for many objects is a template: a kind such as `gene`, `mRNA` or `protein`, a type such as `ProteinD.gene`, the subset tokens `protein.gene` and `protein.mRNA`, or a named group. `lppc` writes the template once into the initial data. It then runs the simulator's own world build, which expands each template in each compartment into one row per matching object of that compartment, and writes the expanded rows to the world file that `lpps` loads. An expanded row costs what a hand-written reaction would, so templates save source and compile size and leave simulation time unchanged. Within one expanded row, the terms that belong to the same declared protein go together, following the chain gene, mRNA, protein, so a row of `RNAElongation` written on `gene~RNAP~RNAPAuxiliary` produces the transcript of the same gene. Table S1.8 lists which objects each token reaches.

| Token | Reaches |
| --- | --- |
| `gene`, `gene~S` | every gene of the compartment, protein-linked (`ProteinA.gene`) and standalone (`gene GeneX`) |
| `protein.gene`, `protein.gene~S` | the genes of proteins only |
| `mRNA`, `protein.mRNA` | every transcript; the transcripts of proteins only |
| `protein` | every protein |
| `T`, `T.gene` (T a type) | the members of T; their genes |
| `G~S` (G a named group) | each member of G |
| `gene.*` | all genes together, as one collective term |

Table S1.8. Template tokens.

A named group lists objects that a model chooses: `MyGroup = {GeneA, GeneB}`. A reaction written on `MyGroup~S` expands once per member, and objects outside the group are untouched. Each member must be a declared object, and a group may mix kinds, such as a gene and a protein. The collective token `gene.*` expands into one reaction, and each firing adds one copy to every gene; the canonical use is division (Section S1.12.1). One reaction may use one wildcard base: with two distinct bases `lppc` warns and skips the whole reaction, and when the base matches no object in the compartment it warns and drops the reaction there. Written without the wildcard, `self -> 2 self + gene` is an ordinary template with one row per gene. A template whose product lies in another compartment, such as `mRNA -> out.mRNA`, is not supported.

##### S1.11.2 Genome positions and index templating

The build in Supplementary File 1 accepts none of the forms in this section: `genome{1}`, `genome{n}` and `genome{n:1:3}` each stop the compile with `'genome{1}': lppc reads no braces written right after a name.` and the note that such a name, the Nth object of a composite, is not implemented yet. The build of 10 November 2026 read them as follows. A genome coordinate was written `genome{k}`. Assigning a base to it created a count species, so `genome{1} = adenine` was `genome{1}.adenine = 1`, and a point mutation was the reaction `genome{1}.adenine -> genome{1}.guanine`, which could only fire while the position held adenine. A reaction term could bind a free index and expand into one reaction per position:

- `genome{n:lo:hi}` bound `n` over the closed range [lo, hi];
- `genome{n}`, with no range anywhere in the reaction, took its range from the positions `genome{k}` declared before the reaction in the same compartment;
- an index could carry an offset (`genome{n+1:lo:hi}`, `genome{n-1}`), and an instance whose offset position left the range was not emitted;
- each instance was named after the reaction and the position (`Tn_1`, `Tn_2`, ...).

```
bacterium Cell
{
   shape = rod
   dimension = (1 um, 1 um, 1 um)
   genome{1} = adenine
   genome{2} = adenine
   genome{3} = adenine

   reaction Mutate(genome{n:1:3}.adenine -> genome{n:1:3}.guanine, k = 1e-3)
   reaction Spread(genome{n:1:3}.adenine -> genome{n+1:1:3}.guanine, k = 1e-3)
}
```

Listing S1.12. Three positions and two reactions expanded over them by the build of 10 November 2026: `Mutate` once per position, `Spread` for the positions whose neighbour is in range. The build in Supplementary File 1 stops at line 5, `genome{1} = adenine`. Source: `LifeOS/Docs/LPP_Grammar/06-genome-templates.md`.

The brace body had no tokeniser or parser support of its own. It compiled because the preprocessor's SMILES shielding folds a body such as `n:1:3` into one token, so the bound variable had to be a valid SMILES atom: `n`, `c`, `N` and `Cl` worked, while `m`, `x` and `idx` stopped the compile (Table S1.10). A bare `genome{n}` in a reaction whose range could not be derived stayed a single species; Life Code's insertion-sequence model used it as a target that was always available, each firing of `IS1_Transposition` being one transposition event, and the simulator's genome-mutation hook knocked out one random gene per event.

##### S1.11.3 Genome structure and sequence positions

`genome`, `chromosome`, `plasmid`, `operon` and `gene` are object kinds, and today the four structural keywords are interchangeable. A membership declaration `operon LacOperon = LacZ ~ LacY` creates one count object, `LacOperon = 1`, with a list of its members in the object's metadata; it needs a name and at least two members, and it has no effect at run time, because genes pool and halve one by one at division. Four numeric properties may be set and read on an entity, including inside function bodies: `.distance` (bp from the origin under `.gene`, nt from the transcript start under `.mRNA`, a residue index on a protein), `.length` (the entity's own extent, such as a coding sequence in bp) and `.theta` and `.phi` (its orientation in its reference frame), as in `DnaA.gene.length = 1404` and `Insulin.mRNA.distance = -12.0`. They take bare numbers, since `bp`, `aa` and `nt` are not units, and a value that may be negative needs a decimal point. An identifier on the right of such an assignment copies that object's value, and these properties stay out of the default seeding of `.gene` and `.mRNA`.

#### S1.12 Lifecycle constructs: division, growth and fusion

##### S1.12.1 Division

A cell divides in one of two ways, and the two triggers combine by OR. The reaction form is the older one: a species named `self` with the value 1, a reaction `CellDivision(self -> 2 self)` and a `vc_function` that returns 1 while the division condition holds (Listing S1.13). `lpps` divides the compartment when `self` reaches 2; the name `self` is fixed, and without `self = 1` nothing divides. The declarative form is a `division` block with a condition in parentheses, as in `division D(length >= 2 um)`, evaluated every tick. The condition compares any declared object in scope, read in its declared unit, a compartment property such as `length`, or `time` or `clock`. Clauses combine with `&&` and `||`, from left to right, and `time % <period> == 0` fires once at each period boundary, in the first tick after it, so a coarse tick that skips past the boundary still fires and a fine tick near it fires only once; the right side of `%` must be a literal number, and a name the compiler cannot resolve stops the compile (Table S1.10). Neither `division` nor `fusion` takes `k`, `kr` or `v`. Division runs after a tick's reactions.

```
bacterium AsymDivisionLiteralPlane
{
   shape = round
   dimension = (2 um, 2 um, 2 um)

   A = 0
   Division_plane = 0.75

   reaction MakeA(-> A, v = 1 uM)

   self = 1
   reaction CellDivision(self -> 2 self)
   vc_function
   {
      if (A >= 10 uM)
      {
         return 1.0
      }
      return 0.0
   }
}
```

Listing S1.13. A cell that divides through `self` with an off-centre plane. After the first division the cell length is 2 um times $0.84375^{1/3}$, 1.8899 um. Source: `LifeCode/UnitTests/Crossing/AsymmetricDivisionLiteralPlane.lpp`.

At division the genome must double before the cell halves. `gene.*` in the products of the division reaction adds one copy to every gene in one firing. For each gene, `lpps` pools the free gene and every complex that holds it, draws one bounded half for the pooled total, and chooses the surviving copies at random without replacement among the pre-division copies of all its forms, so a single-copy gene stays at one copy per cell and a complex that survives keeps its partners, such as a bound RNA polymerase. Genes and their complexes are recognised from the per-object metadata `lppc` writes, `ObjectKind` and `GeneIndex`. A gene with several copies needs extra terms, as the *E. coli* whole-cell model writes for its ribosomal RNA and tRNA genes. The split is even: a coefficient other than 2 on `self` (`self -> 0.643 self + 0.357 self2`) does not produce an unequal split, which `UnitTests/Crossing/AsymmetricDivisionFixedRatio.lpp` records as an open gap. The geometry of the split can be asymmetric. `lpps` acts on the dividing compartment, which stays in place as one daughter; outside RCS spawning (Section S1.12.3), the other daughter exists only as the doubled instance count. The steps are:

- Population. Without RCS the instance count doubles, clamped so that the population fits in its container; when the dividing compartment is named `cytoplasm`, the count of its outer compartment, the cell, doubles.

- Division plane. The surviving compartment keeps the volume fraction f given by the plane p, the compartment variable `Division_plane` between 0 and 1: an object of that name, else the live formula `<FullName>_Division_plane`, else 0.5. For a round compartment $f = p^2 (3 - 2p)$, the spherical-cap fraction, and for every other shape $f = p$. The cut always runs across D0.

- Axial zones. Each inner compartment that declares `axial = (a, b)` is classified against p: entirely kept when $b <= p$, entirely removed when $a >= p$, and otherwise scaled by $(p - a) / (b - a)$. Only the zone's own species scale, and partitioning is done for round and rod parents only; for any other shape, the default box included, `lpps` prints an `ERROR:` line to standard error and leaves the zone unchanged. Content classified as removed is deleted.

- Geometry and contents. `length` is multiplied by $f^{1/3}$ for a round compartment and by f otherwise, and the volume is recomputed. Concentrations keep their values for any f, because the rescaling by volume (Section S1.21) is called with the pre-division volume. `self` is halved, and every other COUNT is halved by the bounded random draw of Section S1.17, whatever the plane. Volume-invariant objects and the built-ins are untouched.

##### S1.12.2 Growth

Growth lengthens a compartment, and with it the volume, which dilutes every species except those marked `volume_invariant` (Section S1.21). Three forms are in use. `growth Name(length, v = 0.001 cm)` adds v to the length each second. `reaction CellGrowth(-> length, v = 2 nm)` writes the same as a reaction that produces `length`. A `v_function` that produces `length` makes growth depend on the cell's state; the *E. coli* whole cell grows in proportion to its protein count, read as `count(protein)`, and stops when its cell wall is damaged. A `growth` block accepts `v` and `k`; only the `v` form appears in the tests and models cited here.

##### S1.12.3 Fusion, death and represented cell count

`fusion` is the inverse of division and takes the same condition forms. Same-type fusion, `fusion Consolidate(Widget >= 1)`, halves the live population by random rounding while the condition holds, never below 1, and does nothing for a population under 2; the survivor's count species (except `self`) and volume double, its length is multiplied by 2 (by $2^{1/3}$ for a round shape), and its concentration species keep their values. Cross-type fusion, `fusion Name(Dest + Partner -> Dest)`, lets `Dest` absorb `Partner`; the product must be one of the two reactants. Species present in both add up, species of the absorbed type only are added to the survivor at compile time with value 0 and then merged, and the survivor's own species stay. A `vc_function` gates absorption, and its value is applied as a whole number of events: N = round(vc) events fire per tick, at most the partner's live count, the partner's population slot loses N and the survivor gains N copies of the partner's per-instance content, with volume and length adjusted by shape. Sub-compartments of the partner become extra compartments of the survivor, and a new third type, as in `Sperm + Egg -> Zygote`, is rejected. A compartment that holds a `vital` object dies when the smallest `vital` value among itself and its inner compartments falls below 0.01: its instance count becomes 0, and `lpps` writes the time, the line `<name> has died.` and a life-expectancy estimate to standard error.

Representative cell simulation (RCS) follows a large population with a few simulated representatives, each carrying a represented cell count (RCC), the number of real cells it stands for, by which its exchange with the environment is multiplied. RCS is on when `--total-cell-count` is above 0 or `--rcs-spawn` is given; `--representative-n-max` and `--rcs-noise-pct` set the number of representatives and the noise on new ones. Fusion is skipped under RCS with a one-time warning.

#### S1.13 The main block and running a module alone

A `main { ... }` block runs only when its file is the one compiled; when another module refers to the file, its `main` block is skipped, and a `.+` reference leaves it out as well. A module can therefore carry the scaffolding that runs it alone: the transcription module of the *E. coli* models ends with a `main` block that brings in the pathway and supplies nucleotides. Running a module alone takes two commands: `lppc` compiles the file into a simulation module, by default under `lpp_out/sim_generated`, and `lpps` runs that directory (Listing S1.14). The most used `lpps` options are `-t` for the simulated time in seconds, `-i` for the output interval, `--tsv` for a tab-separated time series on standard output, `--seed` for the random seed, and `-r` (`--resolution-max-limit`) or `--fixed-resolution` for the time resolution (Table S1.13).

```
lppc Test/test_genome_index_transposition.lpp --lifecodedir <LifeCode>
lpps lpp_out/sim_generated -r 6 -i 1000 -t 200 --disable-depletion
```

Listing S1.14. Compiling and running one model, a test of the genome index templating of Section S1.11.2, which the build in Supplementary File 1 does not compile. Source: `LifeOS/Test/test_genome_index_transposition.lpp`.

A module compiled alone sees only what it refers to. Declarations made by the modules that normally include it are out of reach, and `lppc` reports the consequences: a block such as `ProteinD PanB { ... }` in `CoASynthesis.lpp`, compiled without `Transcription.lpp`, where `ProteinD` is declared, makes `PanB` a protein with a warning (Section S1.10 gives what the build in Supplementary File 1 makes of it), and a function that reads a name no compartment of the compiled model holds stops the compile (Section S1.14.3). A `main` block that brings in what the module needs, or inert copies of the names its functions read, avoids both. An `fba { ... }` block names the reactions that belong to the metabolic network for flux export. Its body is a plain list of reaction names, matched exactly, so a pathway or module name selects nothing; an empty body puts every reaction in scope, and without the block `lpps` writes no flux file. `lppc` records the list in the initial data, and `lpps` writes `fba_flux.json`, with the forward rate, the reverse rate and the net rate of each listed reaction, at the time given by `--export-flux-at` or at the end of the run. A `key = value` line inside the block, such as `maximize = ...`, is skipped.

#### S1.14 The `lppc` compiler

`lppc` is a C++20 program with a hand-written tokeniser and recursive-descent parser. It turns an entry `.lpp` file and the modules it refers to into a simulation module: a data file with the model's objects and reactions, a file with the world the simulator would build from them, and a shared library compiled from generated C++ that holds the model's function blocks. `lpps` loads these files and runs the model.

##### S1.14.1 Invocation and outputs

`lppc` is called as `lppc [options] file ...`. The first file is the entry module, and its name is its path relative to the project directory (`-p`, by default the file's own directory). A typical call is `lppc Model.lpp --lifecodedir <LifeCode>`, which writes into `./lpp_out`. `lppc` exits with 0 on success and with -1 (255 in a shell) on a compile error, an unknown option, an invalid `--toolchain` or a missing directory. `lppc --version` prints the version, the build type, the commit and the build time (`lppc (1.0.0 [Release, unknown, 2026-11-10T10:56:33])` for the build used here). A full build first deletes the whole output directory, because `--build-force` is on by default, so `-o` should name a directory that holds nothing else. `lppc` writes into `<out>/.tmp/sim_generated` first and copies each changed file into place. For `MainEcoli.lpp`, the whole-cell *E. coli*, the world file is 24.6 MB, which `lpps` loads in 1.7 to 3.3 s, and `lppc` compiles the model in 27 to 40 s at a peak of 2,145 MiB; a small model compiles in about 3 s, module build included. The build in Supplementary File 1 compiled each of the ten examples of Sections S1.27 to S1.36 in under 1 s on a Debian 12 aarch64 machine.

##### S1.14.2 The pipeline, stage by stage

`lppc` runs the stages of Table S1.9 in order; the files named there are written under `<out>/sim_generated/`. Several options stop the pipeline after a stage, which makes those stages usable as separate tools.

| Stage | What happens | Stops here |
| --- | --- | --- |
| 1. options and data | read the options; load the chemical compound database (LDC, `<LifeCode>/Data`) and the built-in object tree | `--version`, `--help`, `--preprocessor-only` |
| 2. tokenise | preprocess and tokenise the entry file (Section S1.1); with `--module-cache=<dir>`, a file whose content hash matches the cache loads its stored tokens | |
| 3. load imports | build the include directories and the module map (Section S1.8.1); tokenise every module the model refers to (`Processing <file>`) | `--emit-deps`, `--token-only`; `--reuse-unchanged` when nothing changed |
| 4. parse | one parser per module builds an AST and a scope tree; each block type decides which statements and parameters its block accepts | |
| 5. resolve | resolve every name in every scope (Section S1.8.3) | `--parse-only` |
| 6. prepare | delete the output directory, create `<out>/.tmp/sim_generated` | |
| 7. build the simulation | build the compartment tree (geometry, objects, values, time windows, reactions, functions), instantiate modules and derived instances, apply parameter overrides, expand genome index templates (not in the build in Supplementary File 1, Section S1.11.2); most warnings come from here | `--simulation-only` |
| 8. write the initial data | `lpp_simulation_init.dat` (compartments, objects, time windows, reaction rows, function bindings, the scope of `fba {}`) and `CMakeLists.txt`; the build in Supplementary File 1 writes `lpp_module_build.json`, the compiler command, in place of `CMakeLists.txt` | |
| 9. build the world | run the simulator's own world-build code on that data (instances, complexes, template expansion of Section S1.11.1, connectors, units): `lpp_simulation_world.json` holds every object and expanded reaction row, `lpp_simulation_spawn_prototypes.json` the layouts of compartment classes created during a run | |

| Stage | What happens | Stops here |
| --- | --- | --- |
| 10. write the generated code | `lpp_simulation.generated.cpp` holds the function blocks, live formulas and classic functions; each object a function reads resolves to an array index, and type names become type totals (Section S1.10); the build in Supplementary File 1 writes beside it `lpp_module.h`, the one header it includes | `--skip-buildsystem` |
| 11. build the module | CMake builds `liblpp_simulation.so` (a `.dll` on Windows), in `Release` or, with `--build-debug-module`, `Debug`; the build in Supplementary File 1 uses no CMake or Ninja and runs the compiler that `CXX` names, else `c++`, once, with `-O3` or, with `--build-debug-module`, `-g` | |
| 12. stamp and report | `.lppstamp` with `--reuse-unchanged`; timings with `--show-perf` | |

Table S1.9. The `lppc` pipeline.

##### S1.14.3 Diagnostics

`lppc` reports in four forms. A tokeniser or parser error reads `File: <module> Line: <n> Column: <c> <message>` and stops the compile; some errors found after parsing take the same form with an empty module and line 0, such as `Line: 0 Column: 0 TDP43 is not found.` for a `ki` entry that names a species no line declares. A build-stage error reads `ERROR: <message>` and stops it. A warning reads `WARNING: <message>`, and the compile continues. A note on a type read reads `note: type read: <file>:<line>: ...`. Table S1.10 lists the checks whose messages a model writer meets most.

| Check | Message | Effect |
| --- | --- | --- |
| operand missing between operators (`B <-> C`) | `Missing operand between '<' and '->'.` | stop |
| statement starting with `(` | `A statement cannot start with a parenthesized expression. ...` | stop |
| `++` or `--` outside a `for` header | `'++' is only supported as a for-loop's increment, ...` | stop |
| parameter outside its block's set | `Parameter <p> is not accepted in a <block>` | stop |
| unknown parameter name | `WARNING: Unsupported parameter <p> in module:<m>, Line: <n>, col: <c>` | parameter ignored |
| `.*` or `.+` reference that resolves to nothing | `WARNING: <reference> does not exist.`; in the build in Supplementary File 1, `Module '<path>' not found: ...` when no module file matches | nothing imported; stop for the missing module |
| statement without an equation | `WARNING: GeneralFunction is not supported.`, then `WARNING: Reaction type of protein <X> cannot be determined. ...` | statement skipped |
| base type that nothing declares | `WARNING: <module> line <n>: <T> is not a declared type; <X> is treated as a protein`; in the build in Supplementary File 1, `WARNING: <module> line <n>: <T> <X> makes <X> a member of <T>, and the model defines no <T>. ...` or `... makes <X> a compartment derived from <T> ...` | X is a protein; in the build in Supplementary File 1, a member of a new type or a compartment (Section S1.10) |

| Check | Message | Effect |
| --- | --- | --- |
| unknown name in a division or fusion condition | `division/fusion condition: '<name>' is not a declared object in this scope (and is not 'time' or 'clock').` | stop |
| function reads a name a running compartment lacks | `<X> is read by reaction <R> of <compartment> (...), but these compartments that run it lack it: ...` | stop |

Table S1.10. Compile checks of `lppc` 1.0.0.

`lppc` reads units by their spelling and folds constants (Section S1.3), and it checks no dimension; a spelling that is not a unit draws no message, so `Energy = 5 J` compiles and sets no amount. A type read gets its unit from the rules of Section S1.10. `lppc` has no check of elemental or charge balance, so an unbalanced equation compiles without a message. `lpps` checks amounts during a run and reports negative values as negative events (Section S1.19). Rate-type inference is the classification step of stage 7: a statement with no equation adds no reaction and draws the two warnings of Table S1.10, a statement with a `specification` function is a specification reaction, and every other statement with an equation is a standard reaction, whatever its parameters. `lppc` accepts any combination of parameters at this point, and `lpps` applies the rate law of Section S1.5.1 to whatever the reaction carries.

##### S1.14.4 Incremental builds and debugging aids

`lppc` has three tools for repeated builds. `--emit-deps[=<file>]` writes the module dependency graph as JSON (each module's file, FNV-1a content hash and imports) and stops after stage 3. `--module-cache=<dir>` stores each module's tokens with its content hash, so that an unchanged module skips tokenising; the initial data is byte-identical with and without the cache. `--reuse-unchanged` fingerprints the whole model and, when the fingerprint equals the one in `sim_generated/.lppstamp` and the outputs still exist, stops after stage 3 and keeps the previous outputs: an unchanged recompile of a human-cell model took 1.0 s against 11.1 s for a full build, a preliminary measurement on a model that is not released with the paper. Per-module caching of the build stage is not built. `--debug` and `-v` (repeatable) make `lppc` trace its stages, and `lppc` reads `LIFECODE_DIR` as the default for `--lifecodedir`.

##### S1.14.5 Options

Table S1.11 lists the options a user runs; `lppc --help` lists the rest.

| Option | Effect |
| --- | --- |
| `-h`, `--help`; `--version`; `-v`, `--verbose`; `--debug` | print the usage; the version, build type, commit and build time; more messages (repeat `-v`); debug output |
| `-i <dir>`, `--moduledir=<dir>`; `-p <dir>`, `--projectdir=<dir>`; `--lifecodedir=<dir>` | add an include directory (later directories win); the project directory, which names the entry module (by default the entry file's directory); the Life Code root and the location of `Data` |
| `-o <dir>`, `--outputdir=<dir>` | the output directory, `lpp_out` by default; deleted and rewritten by each full build |
| `--token-only[=<file>]`, `--parse-only[=<file>]`, `--simulation-only`, `--emit-deps[=<file>]` | print the tokens, the AST and the symbol tables, the compartment tree, or the dependency graph as JSON, and stop |
| `--module-cache=<dir>`; `--reuse-unchanged` | cache each module's tokens in `<dir>`; skip the build when the model fingerprint matches the last build |
| `--skip-buildsystem` | write every output except the compiled module |

| Option | Effect |
| --- | --- |
| `--build-debug-module`; `--build-single-thread`; `--toolchain=<name>` | build the module in Debug; without parallel jobs; with the `native` (default; in the build in Supplementary File 1, `CXX`, else `c++`) or `clang` (`clang++`) compiler |
| `--show-performance`, `--show-perf` | print the timing of each stage and of each world-build phase |

Table S1.11. Options of `lppc` 1.0.0.

`--no-resolve` and `--no-import` skip name resolution and module loading (for debugging the parser), and `--sim-module-src-dir`, `--ldc-prefix` and `--simulation-library-dir` point the build at the simulator source directory, the LDC installation and the simulator library; the build in Supplementary File 1 accepts `--sim-module-src-dir` and `--simulation-library-dir` and does not use them. `-L`, `-e`, `--run-with-omvisim` and `--build-pop-spec` are accepted and have no effect in the current `lppc`, `--preprocessor-only` prints `TBD` because the preprocessor dump is not implemented, and `--sim-module-project-dir` is listed in the help text and not registered, so `lppc` stops with `unrecognized option`.

#### S1.15 Grammar summary

Listing S1.15 summarises the grammar in EBNF. A rule is written `name = definition ;`, `|` separates choices, square brackets mark an optional part, braces a part repeated zero or more times, and quoted text is written literally. The summary follows the grammar reference and covers the forms that `lppc` 1.0.0 accepts. The grammar reference also lists `while`, `do ... while` and a conditional operator `?:`. In a function body, `lppc` 1.0.0 rejects `while` and the conditional operator, and it did not finish parsing a `do ... while` loop, so the summary leaves the three out, together with the `:circular` field of genome indices (Section S1.11.2). The build in Supplementary File 1 does not accept the `genome` form of `segment`.

```
(* files and statements *)
module          = { statement newline } ;
statement       = declaration | values | block-statement | reaction
                | process | module-reference | group | function-def | for-loop ;
(* objects *)
declaration     = base name { "," name } [ position ] [ "=" expression ] ;
base            = kind | type-name ;            (* kind keywords: Table S1.1 *)
block-statement = [ base ] [ name ] [ position ] block [ "=" expression ] ;
block           = "{" newline { statement newline } "}" ;
position        = "(" expression { "," expression } ")" ;
group           = name "=" "{" name { "," name } "}" ;
(* values and time *)
values          = value-line { "," value-line } ;
value-line      = target [ time-window ] assign-op expression
                | target "." "volume_invariant"
                | name "'" "=" expression ;        (* constant rate of change *)
target          = species ;                     (* also a path to a reaction parameter *)
assign-op       = "=" | "+=" | "-=" | "*=" | "/=" ;
time-window     = "[" [ time ] [ ":" [ time ] [ ":" time ] ] "]" ;
time            = number [ unit ] ;
(* species names *)
species         = part { association part } { ":" tag } ;
part            = [ "out" "." ] dotted-name [ "_{" integer "}" ] ;   (* _{N} after ~ only *)
association     = "~" | "~-" | "~@" | "~|" ;
dotted-name     = segment { "." segment } ;
segment         = identifier | chemical-name | "genome" "{" index "}" ;
index           = integer | variable [ ( "+" | "-" ) integer ] [ ":" integer ":" integer ] ;
(* reactions and processes *)
reaction        = "reaction" name "(" equation { "," parameter } ")" { parameter-function } ;
```

```
process         = "channel" name "(" equation ")"
                | "growth" name "(" name { "," parameter } ")"
                | "division" name "(" condition ")" { parameter-function }
                | "fusion" name "(" ( condition | equation ) ")" { parameter-function }
                | ( "protein" | type-name ) name "(" equation { "," parameter } ")" ;
equation        = [ side ] "->" [ side ] ;
side            = term { "+" term } ;
term            = [ number ] species ;
parameter       = parameter-name "=" ( expression | kx-list ) ;
parameter-name  = "k" | "kr" | "km" | "ki" | "ks" | "g" | "kir" | "kd" | "v" | "vc" ;
kx-list         = kx-entry | "[" kx-entry { "," kx-entry } "]" ;
kx-entry        = "[" species "," expression [ "," expression ] "]" ;
condition       = comparison { ( "&&" | "||" ) comparison } ;
parameter-function = ( "k_function" | "kr_function" | "v_function" | "vc_function" ) body ;
(* functions and control flow *)
function-def    = "function" name "(" ")" body ;
body            = "{" newline { body-statement newline } "}" ;
body-statement  = name "=" expression | "return" expression | if-chain | for-loop ;
if-chain        = "if" "(" expression ")" body
                  { "else" "if" "(" expression ")" body } [ "else" body ] ;
for-loop        = "for" "(" name "=" expression ";" expression ";"
                  name ( "++" | "--" ) ")" body ;
(* modules *)
module-reference = dotted-name [ ".*" | ".+" ] [ name ] ;
(* expressions: numbers with units, names, calls and the operators of
   Listing S1.7; built-in functions in Table S1.6 *)
expression      = operand { binary-operator operand } ;
operand         = [ "-" ] ( number [ unit ] | string | species | call | "(" expression ")" ) ;
call            = name "(" [ expression { "," expression } ] ")" ;
(* special forms of block-statement *)
main-block      = "main" block ;
fba-block       = "fba" "{" newline { name newline } "}" ;
reference-block = "reference" [ name ] "{" newline { name "=" string newline } "}" ;
```

Listing S1.15. The L++ grammar in EBNF, as built. Sources: `LifeOS/Docs/LPP_Grammar/01-pipeline.md` to `06-genome-templates.md`, `LifeOS/Docs/LPP_Scope_Namespace_Import.md` and `LifeOS/Source/LPP/Compiler/Parser.cpp`.

#### S1.16 The simulator `lpps`: how a run advances

##### S1.16.1 Inputs and start-up

`lpps` takes one positional argument, the `sim_generated` folder that `lppc` writes; when it is missing, `lpps` prints `Please specify simulation base directory` and falls back to `../Test/lpp_out/sim_generated`. It loads the module, reads the initial data and creates one compartment object per compartment class. It then obtains the world: it loads the world file that `lppc` wrote (only format 3 is accepted), or builds the world itself when the file is missing or `LPPS_IGNORE_BUILT_WORLD` is set. Next it loads the spawn prototypes, against which it checks every compartment the model creates during the run, and chooses each compartment's starting resolution. The chemical compound database (LDC) is read from `<LifeCode>/Data`, where the LifeCode folder is the `--lifecodedir` value, else `$LIFECODE_DIR`, else the nearest ancestor of the working directory named `LifeCode`. Module and simulator must come from one build: a module built against a LifeOS tree other than the simulator's makes `lpps` crash on load. `lpps` runs standalone by default: it builds one framework, runs it to the end time and exits. `--connected` selects command mode, in which `lpps` reads length-prefixed binary requests on standard input and writes replies to standard output; a connected run sets no end time.

##### S1.16.2 Simulated time and resolution levels

Simulated time is a fixed-point value of 64-bit whole seconds plus a 50-bit binary fraction, so the smallest interval is $2^{-50}$ s. Every compartment carries a resolution level L, an integer from -50 to 50, and steps with a tick of $2^{-\mathrm{L}}$ s. Level 7, a tick of $2^{-7}$ s (7.8125 ms), is the default of `--resolution-max-limit` and of `--fixed-resolution`; level 6, $2^{-6}$ s (15.625 ms), is the cap used for whole-cell models; level 0, 1 s, is the probe tick that measures a compartment's required level; and level -6, 64 s, is the level detected for a first-order reaction with k = 1e-4 per second.

##### S1.16.3 The tick loop

The outer loop of `run()` repeats while the simulated time is at most the end time. Each step takes from the scheduler every compartment whose next time is at or before the current time. Each compartment runs one tick of its own length, limited to the gap when its time lags the clock, and returns to the queue at its new time. The clock then advances to the earliest next time, the hop rounded to the nearest power of two seconds; when that rounding would carry the clock past `-t` and the unrounded hop would not, the hop is cut to land on `-t`. A compartment's tick is its level's period, shortened so that it lands on the end time and on the next time-window checkpoint, so compartments at different levels step at different rates within one run. Within one tick a compartment writes its output block when one is due, counts or uncounts low-count proteins (Section S1.17), copies outer values into the `out.X` mirrors (Section S1.21) and runs the reactions: it converts every value to molar, relaxes fast species by the quasi-steady-state approximation (QSSA, only with `--qssa`), runs each reaction model (parameter functions, rates times dt, rounding and caps, step re-run, depletion guard), changes the resolution, routes fast species to their Hidden values (only when a switch of Section S1.18 is set), applies the compartment throttle, converts COUNT deltas to whole molecules and commits, stopping on a non-finite value and zeroing negatives. It then runs division, fusion and the vital check (Section S1.12), writes the changes of the mirrors to the outer compartments and updates the volume (Section S1.21). The time-window values (Section S1.4) are applied after the tick, at t + dt.

##### S1.16.4 Choosing the step

By default each compartment measures its starting level: `lpps` saves the state, sets level 0, runs one probe tick of 1 s with output, division and fusion suppressed, and restores the state. During the probe every reaction model reports the level change it needs, and the compartment applies the largest. The criterion of Listing S1.16 keeps the largest fractional change that any reaction makes to one of its reactants or products in one tick at or below 1%.

```
ratio  = max over rows r and operands X of  |coeff(X) * rate_r * dt / [X]|
         forward rates against reactants, reverse rates against products,
         operands with [X] > 1e-40 M; QSSA rows and sleeping rows skipped
         when the model holds a row with a single reactant (or a single product)
         and no km entry, ratio = the largest k (or kr) of such rows, and the
         other rows are not examined

change = +n, the smallest n with ratio / 2^n <= 0.01      when ratio > 0.01
change =  0                                               when 0.005 < ratio <= 0.01
change = -n, the largest n with  ratio * 2^n <= 0.01      when ratio <= 0.005
```

Listing S1.16. The required-level rule. A first-order reaction with k = 1e-4 per second gives change -6 from the 1 s probe tick, so the compartment runs at level -6 with 64 s ticks.

A level above `--resolution-max-limit` (`-r`, default 7) is cut to the cap, and `lpps` prints a warning that names the cap and the required level. Whole-cell models ask for far more than the cap (a request for level 25 is recorded for `MainAbaumannii.lpp`) and run at `-r 6`, mainly for speed. `--fixed-resolution[=n]` runs every compartment at level n (default 7) and turns off detection and dynamic resolution. Dynamic resolution, which measures the change again in every tick and moves the compartment to the new level for its next tick, is off by default and is turned on with `--dynamic-resolution=1`; no case in the regression suite turns it on (Section S1.24).

##### S1.16.5 End time and output

`-t` sets the end time, 10 s by default. Every compartment shortens the tick that would pass it, so the last state is the state at `-t` even when `-t` lies off the tick grid or off the output interval; a snapshot or data-dump time later than `-t` extends the run to that time. The log goes to standard output, warnings and the other diagnostics to standard error. A compartment writes its output at the start of a tick, before integrating it, so a block labelled t holds the state at t. With `-i <s>` a block is due at the first tick that starts at or after each multiple of s seconds; the end time is written once whether or not it falls on the interval, and without `-i` only the end time is written. The text log has one block per compartment, with every object whose current or starting value is non-zero. `--tsv` replaces it with one tab-separated time series (Listing S1.17), which only the root compartment writes: a `DisplayType` row gives each column's type (0 COUNT, 1 CONCENTRATION, 2 NUMBER), and each data row holds the time and every value in its declared unit, with 10 significant digits. At the end of every run `lpps` writes `[lpps] sim-loop <s>s, <n> steps`, the wall time of the loop without model loading, and `[lpps] total negative events: <N>` to standard error.

```
Time    <object>        <compartment>.<object>  ...
DisplayType     <0|1|2> <0|1|2> ...
<t0>    <value> <value> ...
<t1>    <value> <value> ...
```

Listing S1.17. Layout of `--tsv` output. Objects of the root compartment `global` are unqualified; an object of `global.petridish.Ecoli` is written `petridish.Ecoli.<object>`.

#### S1.17 Species representation and rounding

Each compartment stores its objects in one array of doubles with a runtime type per object: COUNT (0), CONCENTRATION (1) or NUMBER (2). A COUNT holds molecules, a CONCENTRATION holds molarity and a NUMBER holds a raw quantity such as `length`, `height`, `depth` or the vital flag. An object declared with an integer value is a COUNT; an object declared with a decimal point or a concentration unit is a CONCENTRATION. At the start of every tick, values are converted to molar: a COUNT becomes count / (N_A V) with N_A = 6.022e23 and V the compartment volume in litres. Reactions add their changes, in molar, to a delta buffer. Before the commit, the net delta of every COUNT object is converted back to molecules and truncated toward zero, after adding 1e-8 to a positive value or subtracting it from a negative one, so a COUNT object changes by whole molecules only and a rate below one molecule per tick reaches it through the random rounding of COUNT rows. An object declared without a unit takes one at load: it inherits the unit of its parent type, a complex (a name containing `~`) becomes a COUNT when at least as many of its typed components are COUNTs as are concentrations, and any other untyped object takes the majority unit of the other operands in the reactions it appears in, with ties going to CONCENTRATION. Each reaction row then takes a value type from its operands, COUNT before CONCENTRATION before NUMBER, so one counted species makes the row move whole molecules.

A protein declared as a concentration is stored as a COUNT while it holds 10 molecules or fewer, 0 included, and as a CONCENTRATION above that. The switch to a count rounds the amount at random without bias, the switch back is exact, and every row with that protein as reactant or product is retyped. Outside the reaction step the protein appears in its declared unit: function bodies read it as a concentration and a value they write becomes whole molecules again, and division and fusion conditions, time-window values, the text log and `--tsv` all show it in molar.

Whole-molecule decisions use unbiased random rounding: a value x becomes floor(x) + 1 with probability x - floor(x) and floor(x) otherwise, sign kept; above 1e15 it is truncated with no draw. The uniform draw comes from the run's Mersenne Twister (Section S1.22). Rounding is applied to the firings of every COUNT row and every `vc` row in each tick, to rows scaled by the depletion guard while they move fewer than 100 molecules, to a protein entering the counted state and to values written into a counted protein. Halving a COUNT at division uses a bounded variant that picks between floor(N/2) and floor((N + 1)/2), so the half never exceeds the deterministic ceiling and its expectation is N/2 for integer N.

#### S1.18 Fast species: visible and hidden values

A reaction that is fast relative to the tick, acting on a small pool, can ask for more than the pool holds in one tick; the compartment throttle of Section S1.19 then scales back the whole compartment's step. An opt-in scheme, controlled only by environment switches, gives such species two values. The Visible value is the state that reactions read; it is held fixed between relaxations and is never negative. The Hidden value accumulates the deltas the reactions asked for: in every tick, before the throttle runs, each fast species' entry of the delta buffer moves into its Hidden value, so the throttle never sees a draw on it. Every K ticks (`LPPS_HIDDEN_K`, default 100) the Hidden values relax into the Visible ones with gain alpha (`LPPS_HIDDEN_ALPHA`, default 0.3): an unpaired species gets Visible += (alpha / K) Hidden, and for a free species `X` and its complex partner `X~...`, both fast, the slow net change goes in full to the free form while only the fast imbalance is damped by alpha / K and capped at what the losing partner holds.

The species are chosen in one of two ways. `LPPS_FAST_SPECIES=<names>` lists them by exact name. `LPPS_AUTO_FAST=<theta>`, accepted only for 0 < theta < 1, detects them every K ticks from the live rates: a CONCENTRATION species outside the `out.` boundary is fast when one reaction would move at least theta of its pool in one tick. A species enters after 2 consecutive detections and leaves after 10 consecutive detections below theta/2, its Hidden value flushed into Visible on the way out; a species that the throttle clamped is marked at once and never leaves. COUNT species are never routed. With no switch set, nothing is routed or relaxed and the run is unchanged. In the whole-cell *E. coli* model at level 6, `LPPS_AUTO_FAST=0.2` removed all 1,599 negative events of a 10,000 s run, kept the population at 256 cells with the same division times and ran in 1,558 s against 1,580 s; level 7 removed them at 3,033 s. A transient shorter than K ticks is smoothed (1.6 s at level 6).

#### S1.19 Depletion guard and step re-runs

Explicit stepping with random rounding can take more of a species than exists. `lpps` handles this in five layers, applied in order within each tick. The first layer is the COUNT-row cap: a COUNT row cannot fire more than its scarcest reactant holds, in whole molecules (an `out.` mirror counting what the outer compartment holds), and the capped rate is rounded at random and capped again, so rounding up cannot overdraw. The second layer is the step re-run: when the rows of one reaction model, rounded independently, take a COUNT species more than half a molecule below zero, the model draws the whole rounding again from its saved pre-rounding rates, up to 5 times (`LPPS_STEP_RERUN=N` sets the limit, 0 disables it). The third layer is the iterative depletion guard: for every COUNT species still negative, every row consuming it is scaled by available / total consumption, up to 5 passes run, and a species still negative after that has every row touching it set to zero for the tick. By default the guard checks COUNT species only; `--disable-depletion` extends it to every species.

The fourth layer is the compartment throttle. After all reaction models have run, any species whose value plus delta is negative sets a scale factor |value / delta|, and the smallest factor scales the whole compartment's delta buffer for that tick; the clock still advances by the full tick, and a division firing in that tick is kept whole or dropped (Section S1.12.1). The commit then sets any remaining negative value to 0, `out.` mirrors excepted. The fifth layer is bookkeeping: after t = 0, a negative found by the throttle is counted when it lowers that tick's scale factor, and the total is printed at the end of the run; `--depletion-terminate` exits with status 1 at the first counted event. Species clamped for all time by a `[:]` window still feed the throttle, which keeps whole-cell runs stable, but are left out of the count, the log and `--depletion-terminate`; `LPPS_SHOW_CLAMP_NEG=1` puts them back. A non-finite value stops the run with exit status 1.

#### S1.20 Multi-rate, lumping and target-driven reduction

`lpps` contains a set of options that change the network or the scheduling of its rows (Table S1.12). They are compiled into the binary and listed by `--help`, and each is off unless its option is given. The CHANGELOG has no entry that introduces or validates them, and no case of the regression suite passes any of them (Section S1.24).

| Option | What it does |
| --- | --- |
| `--multi-res` (with `--multi-res-cd=<L>`, `--multi-res-type=<s>`, `--multi-res-keep=<s>`) | gives each row its own stride inside one compartment: a row that the rule of Listing S1.16 lets run n levels coarser gets stride $2^n$ (at most $2^{16}$), fires in one tick of every $2^n$ and applies $2^n$ times its rate; `--multi-res-cd` forces rows named for a central-dogma step (`ClosedComplex`, `OpenComplex`, `Elongation`, ...) to level L or coarser |
| `--qssa` (with `--qssa-k=<k>`) | rows whose non-zero rate constants all reach the threshold (default 10 per second) are fast; the species they change are relaxed in each tick by Newton iteration on their net rates when there are at most 400 such species |
| `--lump` (with `--lump-k=<k>`, default 10), `--lump-module` | removes a fast pass-through intermediate made by one reaction and consumed by one fast reaction (the producer keeps its rate law and takes the consumer's net transformation); `--lump-module` folds module-internal intermediates |
| `--reduce-to=<species,...>` (with `--clamp`) | keeps the backward reachable set of the targets over the rate-dependency graph and drops every other row; the walk stops at boundary species held constant: a built-in list of 73 names (nucleotides, redox cofactors, water and inorganic ions, amino acids, `Ribosome`, `RNAP`, `RpoD`, `RpoS`) and the `--clamp` names |
| `--dynamic-sleep` | at a checkpoint (every 100 passes by default) wakes every row, then puts to sleep each row whose net flux has stayed within `--sleep-eps` (default 1e-3) of its value at the last checkpoint; a sleeping row applies its frozen net rate |
| `--steady-state` (with `--revalidate=<s>`) | freezes objects whose values have settled and skips the reactions of a compartment whose objects have all settled; `--revalidate` wakes a frozen compartment every s seconds |

Table S1.12. Options that change the network or the scheduling of rows. No case of the regression suite passes any of them.

#### S1.21 Compartments, volume and growth dilution

A run is a tree of compartments rooted at `global`. Each compartment holds its own objects, reaction models, resolution and clock. A compartment class with several identical instances is simulated once, and its instance count is the object of the same name in the outer compartment. An inner compartment reads an outer species through a mirror named `out.<species>`. At the start of a tick the mirror takes the outer value, converted between count and concentration when the two sides differ. At the end of the tick the mirror's change goes back to the outer compartment: a count crosses 1:1, and a concentration crosses as moles, change times inner volume times instance count, divided by the outer volume, so that N identical cells draw on a shared medium N times as fast as one. The outer volume here is the outer compartment's own volume less the volume of its parts, each part counted as many times as it has instances (Section S1.2.1): in E05 the blood is the patient's 5 L less the 1.6 L liver, and in E10 the patient's 5 L less the 1 L lung.

Growth is any change to `length`. After each tick the volume is recomputed (Section S1.2.1), and when it has changed, the contents are rescaled. A concentration is divided by new volume / old volume, which conserves its amount; a COUNT keeps its count, so its concentration falls by itself; a NUMBER is unchanged. The built-in objects `self`, `vital`, `phi`, `speed`, `shape`, `length`, `height` and `depth`, and `Division_plane` and `Division_spawn`, are skipped by this rescaling, and so is an object marked by a line `X.volume_invariant`, whose value growth, division and fusion leave as it is while reactions still change it; when the flagged object is an outer species, the concentration changes that inner compartments write to it through their `out.` mirrors are discarded.

#### S1.22 Seeds and reproducibility

Every random decision of a run draws from one Mersenne Twister (`boost::random::mt19937`) owned by the framework and seeded with `--seed`, default 1: rounding (Section S1.17), the halving and gene sampling at division, RCS noise, and the `rand`, `random` and `normal` functions of model code. `lpps` is single-threaded, the scheduler breaks ties by compartment ID, and simulated time is exact fixed point, so the same binary, compiled module, options and seed repeat a run exactly; the division draws and the RCS noise go through `std::uniform_real_distribution` and `std::normal_distribution`, whose algorithms the C++ standard leaves to each library, so the same standard library is part of that condition. The harness relies on this: `Test/run_differential.sh` expects deterministic models to match with a worst relative difference of 0. One open defect is recorded: the run of a human-cell model, which is not released with the paper, from its world file changes from compile to compile. A run changes with the seed, for any model with stochastic rows (the test runner checks such models with `validate-mean`, the mean over seeds 1 to N, default 20); with the resolution options and with `-t`, since each tick is an explicit step with its own rounding and the last tick is shortened to land on `-t`; with `--event`, `--knockout`, the options of Table S1.12 and the environment switches of Table S1.14; and with the engine build, since the CHANGELOG records changes that reorder random draws. Output options (`-i`, `--tsv`, `-v`) change only what is printed, except under `--steady-state`, where a coasting compartment jumps to the next output boundary.

#### S1.23 Snapshots and state data files

A snapshot is the full machine state of a run: the simulated time, every compartment, the random generator's state and the scheduler queue. `--take-snapshot=<t1,t2,...>` records one at the first loop pass at or after each listed time (`-1` or `LAST` records one after the last step), and all snapshots are written at the end of the run to `--snapshot-filename`, default `sim.`

`ss`. `--load-snapshot=<file>` restores the file's last snapshot over the freshly built model and continues, with `-t` still an absolute time; because the generator state is restored, a resumed run continues the same random stream. A snapshot is bound to the compiled model it came from, and the `.ss` reference files of the regression suite are `lpps` snapshots. An L++ Data file is a state seed that stays valid after the model's L++ code changes: `--dump-data[=<t,...>]` writes one to `--data-filename`, default `state.lppd`, and `--load-data=<file>` applies it to the freshly built model, matching rows by compartment full name and species name; a matched species takes the stored value and runtime type, and species absent from the file keep the values from the L++ code. The simulated time and the generator state are not stored, so a seeded run starts at t = 0 with the generator at its seed.

#### S1.24 Test suite and baselines

`Test/LPPTest.py` builds `lppc` and `lpps` from the checkout and runs the cases listed in `Test/Testcases.txt`: 21 `LifeCode/UnitTests/` folders, `LifeCode/Reactions`, `LifeCode/Experiments/Microbiology`, `Life.lpp`, `Human.lpp` and the *E. coli* model folder; a full run takes 15 to 20 minutes. Each case compiles with `lppc`, simulates with `lpps` in standalone mode with `--tsv`, by default `-t 1000 -i 1.0`, and applies the case's checks: `validate-result` (each value within 1% at the logged row nearest the time), `validate-mean` (the mean over seeds 1 to N, default 20, within a band), `validate-log`, `validate-absent`, the expected-error directives, a Python reference beside the case (1% relative tolerance) and a snapshot round trip that writes a snapshot at t, resumes from it with `--load-snapshot` and compares the resumed trajectory with the continuous one. It then compares snapshots with the case's `.ss` reference: species are matched by name, and a missing species or a relative difference above 1e-3 fails, while absolute differences up to 1e-9 always pass. Cases listed in `Test/known_failures.json`, five at this revision, run without failing the run; the last full run in the CHANGELOG reports 304 cases passed, the two listed autodetect cases failing, six without a reference and two skipped. An exact `.ss` comparison of a whole-cell model fails on every legitimate model change, so such models are judged by their documented biological targets through `validate-result`, and exact references are kept for small engine and language cases; a `.ss` over 5 MB is never committed, and each machine generates it locally with the last known-good engine.

#### S1.25 Options and environment switches

Table S1.13 lists the options of `lpps` that change results or are needed to run a model, with their defaults; the options of Table S1.12, RCS (Section S1.12.3), snapshots (Section S1.23) and `--connected` (Section S1.16.1) are described where they apply. A flag written `=<flag>` changes only when the value 0 or 1 is given: the parser leaves the default for the bare flag. An unknown option, or a level outside -50 to 50, prints the usage and exits with status 255.

| Option | Default | Effect in `lpps` |
| --- | --- | --- |
| positional `sim_generated` folder | `../Test/lpp_out/sim_generated` | the compiled model to run |
| `-t` | 10 | end time, seconds |
| `-i`, `--output-interval` | -1 (off) | output at each multiple of the interval, seconds; the end time is always written |
| `--tsv` | off | tab-separated time series on standard output |
| `--seed` | 1 | seed of the run's Mersenne Twister |
| `-r`, `--resolution-max-limit` | 7 | highest level a compartment may use, -50 to 50 |
| `--fixed-resolution[=n]` | 7 | run every compartment at level n; detection and dynamic resolution off |

| **Option** | **Default** | **Effect in `lpps`** |
| --- | --- | --- |
| `--auto-detect-resolution=<flag>`; `--force-auto-detect-resolution` | 1; off | measure each compartment's starting level with the probe tick; detect even with `--fixed-resolution` |
| `--dynamic-resolution=<flag>`; `--allow-multilevel-change=<flag>` | 0; 1 | measure the level again in every tick; with dynamic resolution, 0 limits each change to one level |
| `--disable-depletion`; `--depletion-terminate` | off; off | extend the per-model depletion guard to every species; exit with status 1 at the first counted negative event |
| `--event=<spec>` | none | `t=<s>;reaction=<sub>;reactant=<sub>;k=<v>` or `kr=<v>`: at time t, set k or kr on rows whose name and one reactant contain the substrings; repeatable |
| `--knockout=<genes>`; `--knockout-at=<s>` | none; 0 | set k = 0 on `ClosedComplex` rows with reactant `<gene>.gene`; the time of the knockouts |

Table S1.13. Options of `lpps` that change results or are needed to run a model.

The options `-s`, `-f` / `--output-file`, `--level-up-batch-mode` and `--representative-n` are parsed and read by no code, and the options of the trainer `lppt`, which shares the parser, are read only by `lppt`. Switches that only print leave the run unchanged: `-v`, `--debug`, `--model-info`, `--dump-world=<file>`, `--trace-flux`, `--resolution-histogram` and the `LPPS_*` variables that print censuses, traces and profiles; `--export-flux-at=<T>` writes `fba_flux.json` when the model has an `fba` block (default: the end of the run). Table S1.14 lists the environment variables that change a run; a switch tested for presence is on for any value, 0 included.

| **Variable** | **Default** | **Effect** |
| --- | --- | --- |
| `LPPS_STEP_RERUN` | 5 | re-draws of a model's rounding when a COUNT species is over-consumed; 0 disables |
| `LPPS_VC_KM` | unset | presence: `km` entries saturate `v` and `vc` rows |
| `LPPS_AUTO_FAST`; `LPPS_FAST_SPECIES`; `LPPS_HIDDEN_K`; `LPPS_HIDDEN_ALPHA` | off; off; 100; 0.3 | detection threshold theta, 0 < theta < 1; manual list of names; relaxation and detection cadence, ticks; relaxation gain, applied as alpha/K |
| `LPPS_QSSA_SPECIES`; `LPPS_QSSA_CONSERVE`; `LPPS_QSSA_INTERVAL` | off; off; 1 | with `--qssa`: relax only these species; rescale the group to its first total after each relaxation; relax every N ticks |
| `LPPS_RATE_CLAMP`; `LPPS_RATE_CAP`; `LPPS_RATE_GUARD` | off | `name:lo:hi,...` clamps the concentration the rate laws read into [lo, hi] M; `names:factor` (1.05 when omitted) caps each touching row's rate at factor times its first non-zero magnitude; `names:band` (0.10 when omitted) zeroes for one tick the rows pushing a named species further than the band outside its initial value |
| `LPPS_GENE_EXCLUSIVE` | off | non-zero is on: within a model, fire one row per gene locus per tick in rotation, scaled by the group size |
| `LPPS_IGNORE_BUILT_WORLD`; `LPPS_SHOW_CLAMP_NEG` | unset; off | build the world in `lpps` when the world file exists; count and log negatives of `[:]`-clamped species (first character `1`) |

Table S1.14. Environment variables of `lpps` that change a run. `LPPS_FAST_RNG` is read only by `InitRandom`, which the trainer `lppt` calls, so it has no effect on `lpps`.

#### S1.26 Ten examples across the scales of Figure 2

Figure 2 of the main paper places the scales at which life is organised on one axis, from epidemiology, the level of populations (level 0), to a molecule (level 6). Most notations for biological models cover one or two of these levels, and they describe chemistry: SBML, Antimony, BioNetGen, Kappa and PySB write molecular species and reactions, or rules that generate them (Hucka et al. 2003; Smith et al. 2009; Faeder et al. 2009; Danos et al. 2007; Lopez et al. 2013; all cited in the main paper), so a cell, an organ or a population enters such a model as one more species. L++ has an object for each level (Supplementary Note 1, Table S1.1): `compartment`, `pathway`, `cell` and `bacterium`, `tissue`, `organ`, `organism`, `city` and `building`, and `planet`, each nested in the one that holds it and reading it through `out.`.

The ten programs below take one level each, and the last runs four levels in one program (Table S1.15). Each was compiled with `lppc` and run with `lpps` (1.0.0, the build of 13 November 2026) on a Linux (aarch64) machine with the command under its listing, which is the command of `run_examples.sh` in Supplementary File 1, and each table is read from the run's log. The commands set no option of Table S1.12 and no environment switch of Table S1.14. `lpps` chose each compartment's tick at the start of the run (Supplementary Note 1, Section S1.16.4), and the finest tick of a run was 8 s (E01), 1/128 s (E02, E10), 1/32 s (E03), 1/8 s (E04, E09), 1/64 s (E05, E08), 1/2 s (E06) or 256 s (E07). For E02, E07 and E10 `lpps` warned that the run required a finer level than its cap (levels 10, 55 and 8); rerun at levels 10 and 8, E02 printed the same values at 60 s and E10 the same cell counts and the same lengths of the susceptible cells. The constants are illustrative: they are chosen so that each level's behaviour shows in a short run, they are not measurements, and none of the programs is a validated model. A count is written as an integer (`Ecoli = 1`, `S = 99990`) and a concentration with a unit or a decimal point (Supplementary Note 1, Section S1.3).

| Section | Level of Figure 2 | Program | What it uses | Question |
| --- | --- | --- | --- | --- |
| S1.27 | 6, a molecular reaction | `E01_Carbapenemase.lpp` | a `protein` with its reaction in a `compartment` | How long does the carbapenemase OXA-23 take to hydrolyse half of 100 uM imipenem? |
| S1.28 | 5, a pathway | `E02_Glycolysis.lpp` | a `pathway` placed in two `cell`s; inhibition (`ki`) and activation (`ks`) | How does a cell's energy state set the flux through upper glycolysis? |
| S1.29 | 4, a cell | `E03_ReporterCell.lpp` | a `bacterium` with a gene, `growth` and `division`, in a `petridish` | What reporter level does a growing, dividing cell settle at? |
| S1.30 | 3, a tissue | `E04_Villus.lpp` | 100 and 10,000 instances of one `cell` type in two `tissue`s; uptake from the tissue through `out.` | How fast does a villus empty its lumen of glucose, and how does that depend on the number of cells? |
| S1.31 | 2, an organ | `E05_Liver.lpp` | a `cell` type inside an `organ` inside an `organism`; perfusion through `out.` | How fast does the liver clear a drug from the blood? |
| S1.32 | 1, an organism | `E06_OralDose.lpp` | three `organ`s in an `organism`; a dose as a periodic time window; sibling organs through `out.GI` and `out.Blood` | How does a daily oral dose accumulate in the blood? |
| S1.33 | 0, epidemiology | `E07_Outbreak.lpp` | people as counts in a `city` and a `building`; an SIR rate in a `vc_function` | How many hospital beds does the peak of an outbreak need? |
| S1.34 | 0, a microbiome | `E08_GutMicrobiome.lpp` | two `bacterium` populations in an `organ`; metabolites exchanged through `out.`; `ki` and `ks` on growth | How does an antibiotic course change a gut community and what it makes? |

| Section | Level of Figure 2 | Program | What it uses | Question |
| --- | --- | --- | --- | --- |
| S1.35 | 0, an ecosystem | `E09_Lake.lpp` | algae in a `compartment` on a `planet`; growth activated by phosphate; single-time settings | How does an algal bloom follow weekly phosphate runoff? |
| S1.36 | 6 to 1 | `E10_Therapy.lpp` | drug binding in two `bacterium` strains, in an `organ`, in an `organism`; one shared `pathway` | Does the carbapenemase OXA-23 let *A. baumannii* grow through meropenem therapy? |

Table S1.15. The ten examples, with the level of Figure 2 each one writes.

#### S1.27 Level 6, a molecular reaction: an enzyme in a tube

The smallest unit of Figure 2 is one reaction catalysed by one enzyme. `protein OXA23(...)` declares the enzyme and its reaction in one statement, with `k` the turnover number and `km` the Michaelis constant of the rate law (Supplementary Note 1, Section S1.5.1); the tube is a `compartment` of 1 mL.

```
// Level 6, a molecular reaction. The carbapenemase OXA-23 hydrolyses imipenem in a 1 mL tube.
// k is the turnover number (per second) and km the Michaelis constant; the enzyme is not
    consumed.
// How long until half of 100 uM imipenem is gone? The constants are illustrative.
compartment Tube
{
   dimension = (1 cm, 1 cm, 1 cm)

   protein OXA23(Imipenem -> HydrolysedImipenem, k = 5, km = [Imipenem, 50 uM])
   OXA23 = 10 nM
   Imipenem = 100 uM
}

Tube
```

Listing S1.18. `E01_Carbapenemase.lpp`, run with `lppc E01_Carbapenemase.lpp` and `lpps lpp_out/sim_generated -t 3600 -i 60`.

| | 0 s | 600 s | 1200 s | 1800 s | 2400 s | 3000 s | 3600 s |
| --- | --- | --- | --- | --- | --- | --- | --- |
| imipenem | 100.00 uM | 80.70 uM | 63.04 uM | 47.33 uM | 33.94 uM | 23.11 uM | 14.92 uM |
| hydrolysed | 0 | 19.30 uM | 36.96 uM | 52.67 uM | 66.06 uM | 76.89 uM | 85.08 uM |

Table S1.16. What the run of Listing S1.18 printed.

Half of the drug is gone after about 1,700 s, the time the integrated Michaelis-Menten equation gives for these constants (1,693 s).

#### S1.28 Level 5, a pathway: upper glycolysis in two energy states

A pathway is written once and placed by name in each cell that runs it (Supplementary Note 1, Section S1.8.2). Phosphofructokinase is inhibited by ATP and activated by AMP through the `ki` and `ks` entries of its rate law, and the two cells hold different adenylate pools.

```
// Level 5, a pathway. Upper glycolysis is written once as a pathway and used by two cells
    that differ
// only in their energy state. Phosphofructokinase (PFK) is inhibited by ATP (ki) and
    activated by AMP (ks),
// so the cell low in ATP runs the pathway faster. Glucose and the adenylates are held.
    Illustrative constants.
```

```
pathway UpperGlycolysis
{
   protein HK(Glucose + ATP -> G6P + ADP, k = 100, km = [[Glucose, 0.1 mM], [ATP, 0.5 mM]])
   protein PGI(G6P -> F6P, k = 500, kr = 400, km = [[G6P, 0.5 mM], [F6P, 0.2 mM]])
   protein PFK(F6P + ATP -> FBP + ADP, k = 200, km = [[F6P, 0.2 mM], [ATP, 0.1 mM]],
               ki = [ATP, 1 mM, 4], ks = [AMP, 0.1 mM, 2])
   protein Aldolase(FBP -> DHAP + GAP, k = 50, km = [FBP, 0.05 mM])
   HK = 1 uM, PGI = 1 uM, PFK = 1 uM, Aldolase = 1 uM
}

cell Resting
{
   shape = round
   dimension = (10 um, 10 um, 10 um)
   UpperGlycolysis
   Glucose[:] = 5 mM, ATP[:] = 3 mM, ADP[:] = 0.3 mM, AMP[:] = 0.02 mM
}

cell Working
{
   shape = round
   dimension = (10 um, 10 um, 10 um)
   UpperGlycolysis
   Glucose[:] = 5 mM, ATP[:] = 1.5 mM, ADP[:] = 1 mM, AMP[:] = 0.3 mM
}

Resting
Working
```

Listing S1.19. `E02_Glycolysis.lpp`, run with `lppc E02_Glycolysis.lpp` and `lpps lpp_out/sim_generated -t 60 -i 1`.

| | **60 s** |
| --- | --- |
| Resting G6P | 3.43 mM |
| Resting F6P | 1.51 mM |
| Resting FBP | 2.26 uM |
| Resting DHAP | 0.10 mM |
| Working G6P | 0.26 mM |
| Working F6P | 62.38 uM |
| Working FBP | 1.50 mM |
| Working DHAP | 2.59 mM |

Table S1.17. What the run of Listing S1.19 printed.

In 60 s the working cell, with less ATP and more AMP, makes 25 times as much DHAP as the resting cell, whose sugar phosphates pile up in front of the inhibited phosphofructokinase.

#### S1.29 Level 4, a cell: a reporter in a dividing bacterium

The cell is an object with a shape and a size. It grows in length, divides at twice its birth length, and carries one copy of a reporter gene that is transcribed and translated. The division reaction copies every gene first (`gene.*`), so each daughter keeps one copy, and transcripts and proteins are counts that division shares (Supplementary Note 1, Section S1.12.1).

```
// Level 4, a cell. A rod-shaped E. coli expresses a fluorescent reporter from one gene copy
    while it
// grows 2 nm per second and divides at 4 um. The division reaction copies every gene first (
    gene.*), so
// each daughter keeps one copy; transcript and protein are counts that division shares, so
    the reporter
// per cell settles where synthesis balances the halving. Illustrative rates.
```

```
bacterium Ecoli
{
   shape = rod
   dimension = (2 um, 1 um, 1 um)

   GFP.gene = 1
   reaction Transcription(GFP.gene -> GFP.gene + GFP.mRNA, k = 0.05)
   reaction Translation(GFP.mRNA -> GFP.mRNA + GFP, k = 0.2)
   reaction mRNADecay(GFP.mRNA ->, k = 0.006)

   growth Elongation(length, v = 2 nm)
   self = 1
   reaction CellDivision(self -> 2 self + gene.*)
   vc_function
   {
      if (length >= 4 um)
      {
         return 1
      }
      return 0
   }
}

petridish
{
   dimension = (1 cm, 1 cm, 1 cm)
   Ecoli = 1
}
```

Listing S1.20. `E03_ReporterCell.lpp`, run with `lppc E03_ReporterCell.lpp` and `lpps lpp_out/sim_generated -t 5000 -i 50`.

| | 0 s | 500 s | 1000 s | 1500 s | 2000 s | 3000 s | 4000 s | 5000 s |
|---|---|---|---|---|---|---|---|---|
| cells in the dish | 1 | 1 | 1 | 2 | 2 | 4 | 8 | 16 |
| length (m) | 2e-06 | 3e-06 | 4e-06 | 2.9999375e-06 | 3.9999375e-06 | 3.99934375e-06 | 3.999109375e-06 | 3.998867188e-06 |
| GFP mRNA per cell | 0 | 10 | 12 | 11 | 9 | 9 | 10 | 3 |
| GFP per cell | 0 | 538 | 1554 | 1516 | 2658 | 3197 | 2769 | 2684 |

Table S1.18. What the run of Listing S1.20 printed.

The cell divides every 1,000 s after the first division, so the dish holds 16 cells at 5,000 s; the gene stays at one copy per cell, and from the second division on the reporter per cell cycles between about 1,300 and 3,200 copies, halving at each division and rising between divisions. The 16 cells are one simulated cell with an instance count of 16 (Section S1.21).

#### S1.30 Level 3, a tissue: glucose uptake by an intestinal villus

A tissue is a compartment that holds many cells of a type. The enterocyte is written once; each tissue places a number of them, and each cell takes glucose up from the tissue's lumen through `out.Glucose`. lpps simulates one cell of a type and applies its exchange once per instance (Supplementary Note 1, Section S1.21).

```
// Level 3, a tissue. Enterocytes of an intestinal villus take glucose up from the lumen they
    share.
// lpps simulates one enterocyte and applies its exchange once per cell, so 10,000 cells empty
     the
// lumen 100 times faster than 100 cells. Illustrative constants.
cell Enterocyte
{
   shape = box
```

```
   dimension = (20 um, 10 um, 10 um)
   reaction SGLT1(out.Glucose -> Glucose, k = 0.05)
   reaction Use(Glucose ->, k = 0.05)
}

tissue SparseVillus
{
   dimension = (1 mm, 0.2 mm, 0.2 mm)
   Glucose = 10 mM
   Enterocyte = 100
}

tissue DenseVillus
{
   dimension = (1 mm, 0.2 mm, 0.2 mm)
   Glucose = 10 mM
   Enterocyte = 10000
}

SparseVillus
DenseVillus
```

Listing S1.21. `E04_Villus.lpp`, run with `lppc E04_Villus.lpp` and `lpps lpp_out/sim_generated -t 600 -i 5`.

| | 0 s | 60 s | 120 s | 240 s | 360 s | 600 s |
|---|---|---|---|---|---|---|
| lumen glucose, 100 cells | 10.00 mM | 9.85 mM | 9.70 mM | 9.42 mM | 9.14 mM | 8.61 mM |
| lumen glucose, 10,000 cells | 10.00 mM | 2.23 mM | 0.50 mM | 24.56 uM | 1.22 uM | 2.99 nM |

Table S1.19. What the run of Listing S1.21 printed.

With 100 times the cells, the dense villus empties the lumen 100 times faster: a half-life of 28 s against 46 min for the sparse one.

#### S1.31 Level 2, an organ: hepatic clearance of a drug

An organ is a compartment with its own volume and cells. Blood perfuses the liver at 90 L/h, written as two first-order exchanges with the body's blood; hepatocytes take the drug up from the liver's blood space and oxidise it by CYP3A4 with Michaelis-Menten kinetics. The patient is a box of 5 L, and `lpps` takes the liver's 1.6 L out of it (Supplementary Note 1, Section S1.2.1), so the drug in the patient is dissolved in 3.4 L of blood; the hepatocytes, which are cells, leave the liver's volume whole.

```
// Level 2, an organ. Blood perfuses the liver at 90 L/h; hepatocytes take a drug up from the
    liver's
// blood space and CYP3A4 oxidises it. How fast does the liver clear the drug from the blood?
    lpps takes
// the 1.6 L liver out of the 5 L patient, which leaves 3.4 L of blood. Illustrative constants
    .
cell Hepatocyte
{
   shape = box
   dimension = (25 um, 25 um, 25 um)
   reaction Uptake(out.Drug -> Drug, k = 0.01)
   protein CYP3A4(Drug -> Metabolite, k = 2, km = [Drug, 5 uM])
   CYP3A4 = 1 uM
}

organ Liver
{
   dimension = (11.7 cm, 11.7 cm, 11.7 cm)      // 1.6 L
```

```
   reaction Inflow(out.Drug -> Drug, k = 0.0156)    // 90 L/h through 1.6 L
   reaction Outflow(Drug -> out.Drug, k = 0.0156)
   Hepatocyte = 1000000000
}

organism Patient
{
   dimension = (17.1 cm, 17.1 cm, 17.1 cm)      // 5 L; less the liver, 3.4 L of blood
   Drug = 1 uM
   Liver
}

Patient
```

Listing S1.22. `E05_Liver.lpp`, run with `lppc E05_Liver.lpp` and `lpps lpp_out/sim_generated -t 14400 -i 240`.

| | 0 h | 0.4 h | 1 h | 2 h | 3 h | 4 h |
|---|---|---|---|---|---|---|
| blood | 1.00 uM | 0.65 uM | 0.61 uM | 0.54 uM | 0.49 uM | 0.44 uM |
| liver | 0 | 0.65 uM | 0.61 uM | 0.54 uM | 0.48 uM | 0.43 uM |
| hepatocyte | 0 | 16.28 nM | 15.21 nM | 13.59 nM | 12.15 nM | 10.86 nM |
| metabolite in hepatocytes | 0 | 9.25 uM | 22.80 uM | 43.46 uM | 61.93 uM | 78.44 uM |

Table S1.20. What the run of Listing S1.22 printed.

In the first hour the drug distributes into the liver, after which blood and liver hold the same concentration; from then on the liver removes it with a half-life of about 6.2 h, limited by uptake into the hepatocytes, whose drug stays near 2.5% of the blood's.

#### S1.32 Level 1, an organism: a daily tablet

A body is a compartment of organs. The gut receives one tablet each morning through a periodic time window (Supplementary Note 1, Section S1.4); the blood absorbs the drug from the gut through `out.GI.Drug`, the liver exchanges it with the blood through `out.Blood.Drug` and metabolises it, and the kidneys clear it from the blood.

```
// Level 1, an organism. A daily oral dose in a human: the drug is absorbed from the gut into
    the blood,
// passes through the liver, which metabolises it, and leaves through the kidneys. Five days
    show the
// morning trough rising to a steady state. Illustrative constants.
organ GI
{
   dimension = (20 cm, 20 cm, 20 cm)             // 8 L
   Drug[8 h::24 h] = 20 umol                     // one tablet each morning at 08:00
}

organ Blood
{
   dimension = (17.1 cm, 17.1 cm, 17.1 cm)       // 5 L
   reaction Absorption(out.GI.Drug -> Drug, k = 1e-4)
   reaction RenalClearance(Drug ->, k = 5e-6)
}

organ Liver
{
   dimension = (11.7 cm, 11.7 cm, 11.7 cm)       // 1.6 L
   reaction Inflow(out.Blood.Drug -> Drug, k = 0.0156)
   reaction Outflow(Drug -> out.Blood.Drug, k = 0.0156)
   protein CYP3A4(Drug -> Metabolite, k = 1, km = [Drug, 10 uM])
   CYP3A4 = 0.2 nM
```

```
}

organism Human
{
   dimension = (43 cm, 43 cm, 43 cm)             // 80 L
   GI, Blood, Liver
}

Human
```

Listing S1.23. `E06_OralDose.lpp`, run with `lppc E06_OralDose.lpp` and `lpps lpp_out/sim_generated -t 432000 -i 1800`.

| | day 1, 8.0 h | day 1, 10 h | day 2, 8.0 h | day 2, 10 h | day 3, 8.0 h | day 3, 10 h | day 4, 8.0 h | day 4, 10 h | day 5, 8.0 h | day 5, 10 h |
|---|---|---|---|---|---|---|---|---|---|---|
| blood | 0 | 1.07 uM | 1.75 uM | 2.72 uM | 2.71 uM | 3.64 uM | 3.26 uM | 4.16 uM | 3.58 uM | 4.47 uM |
| gut | 2.50 uM | 1.59 uM | 2.50 uM | 1.59 uM | 2.50 uM | 1.59 uM | 2.50 uM | 1.59 uM | 2.50 uM | 1.59 uM |
| liver | 0 | 1.06 uM | 1.74 uM | 2.71 uM | 2.71 uM | 3.63 uM | 3.26 uM | 4.16 uM | 3.58 uM | 4.46 uM |

Table S1.21. What the run of Listing S1.23 printed. Each morning's tablet is applied at 8.0 h, before the state at 8.0 h is printed, so the 8.0-h columns show it in the gut while the blood still holds the trough before it.

The trough before each morning's dose rises by smaller steps each day toward a steady state, as it does when a drug's half-life is close to the dosing interval (about a day with these constants).

#### S1.33 Level 0, epidemiology: an outbreak and its hospital load

A population is a set of counts in a place. The city holds susceptible, infected and recovered people as counts, and infection runs at the SIR rate beta*S*I/N, written in a `vc_function` as people per second (Supplementary Note 1, Section S1.5.2). A hospital is a `building` in the city that admits a share of the infected and discharges them recovered. Days-long rates allow a coarse tick: the run caps the level at -8 with `-r -8`, so no compartment steps more often than every 256 s; the city stepped every 256 s and the hospital every 4,096 s (Supplementary Note 1, Sections S1.16.2 and S1.16.4).

```
// Level 0, epidemiology. An influenza-like outbreak in a city of 100,000 with a hospital that
     admits a
// share of the infected and discharges them recovered. People are counts, and infection
    follows the SIR
// rate beta*S*I/N. Rates are per second: beta 0.4 per day, recovery in 5 days, 2% of the
    infected
// admitted per day, 7 days in hospital. How many beds does the peak need? Illustrative rates.
city Metropolis
{
   S = 99990
   I = 10
   R = 0

   reaction Infection(S -> I)
   vc_function
   {
      return 4.6e-6 * S * I / (S + I + R)
   }
   reaction Recovery(I -> R, k = 2.3e-6)

   building Hospital
   {
      I = 0
      reaction Admission(out.I -> I, k = 2.3e-7)
```

```
      reaction Discharge(I -> out.R, k = 1.65e-6)
   } = 1
}

Metropolis
```

Listing S1.24. `E07_Outbreak.lpp`, run with `lppc E07_Outbreak.lpp` and `lpps lpp_out/sim_generated -t 12960000 -i 86400 -r -8`.

| | day 0 | day 20 | day 30 | day 40 | day 50 | day 55 | day 60 | day 80 | day 100 | day 150 |
|---|---|---|---|---|---|---|---|---|---|---|
| susceptible | 99990 | 99379 | 96691 | 84364 | 56847 | 44543 | 36342 | 26441 | 25532 | 25465 |
| infected in the city | 10 | 257 | 1433 | 6308 | 12326 | 11411 | 8605 | 1142 | 92 | 0 |
| recovered | 0 | 346 | 1785 | 8875 | 29599 | 42587 | 53631 | 72001 | 74314 | 74535 |
| in hospital | 0 | 18 | 91 | 453 | 1228 | 1459 | 1422 | 416 | 62 | 0 |

Table S1.22. What the run of Listing S1.24 printed.

Printed daily (Figure 6G of the main paper), with seed 1 the city's infections peak at about 12,400 on day 51 and the hospital's census at about 1,470 on day 57 (over seeds 1 to 10 the heights vary by about 1% and the days by about nine days); a quarter of the city escapes infection.

#### S1.34 Level 0, a microbiome: cross-feeding and an antibiotic course

A community is a set of populations sharing one place. *Bacteroides* ferments fibre into the colon's acetate, and a butyrate producer converts that acetate into butyrate; each population's flux into the colon grows with its number and size. The butyrate producer grows faster with acetate (`ks`), and an antibiotic given from 48 h to 96 h enters *Bacteroides* and slows its fermentation and growth (`ki`).

```
// Level 0, a microbiome. Two gut bacteria cross-feed in the colon: Bacteroides ferments fibre
     to acetate,
// and a butyrate producer turns acetate into butyrate; the gut wall absorbs both. Cells grow
    in length and
// divide at twice their birth length. The butyrate producer grows faster with acetate (ks);
    an antibiotic
// from 48 h to 96 h enters Bacteroides and slows its fermentation and growth (ki).
    Illustrative constants.
bacterium Bacteroides
{
   shape = rod
   dimension = (2 um, 1 um, 1 um)
   reaction Entry(out.Antibiotic -> Antibiotic, k = 0.01)
   reaction Exit(Antibiotic -> out.Antibiotic, k = 0.01)
   reaction Ferment(out.Fiber -> out.Acetate, k = 0.05, ki = [Antibiotic, 1 uM, 2])
   reaction CellGrowth(-> length, v = 0.07 nm, ki = [Antibiotic, 1 uM, 2])
   division Divide(length >= 4 um)
}

bacterium ButyrateProducer
{
   shape = rod
   dimension = (2 um, 1 um, 1 um)
   reaction Entry(out.Acetate -> Acetate, k = 0.1)
   reaction Exit(Acetate -> out.Acetate, k = 0.1)
   reaction Convert(out.Acetate -> out.Butyrate, k = 0.5)
   reaction CellGrowth(-> length, v = 0.01 nm, ks = [Acetate, 0.5 mM, 2])
   division Divide(length >= 4 um)
}
```

```
organ Colon
{
   dimension = (10 cm, 10 cm, 10 cm)             // 1 L
   Fiber[:] = 20 mM
   reaction AcetateAbsorption(Acetate ->, k = 1e-4)
   reaction ButyrateAbsorption(Butyrate ->, k = 1e-4)
   Antibiotic[48 h:96 h] = 10 uM
   Antibiotic[96 h] = 0 uM
   Bacteroides = 1000000000
   ButyrateProducer = 1000000000
}

Colon
```

Listing S1.25. `E08_GutMicrobiome.lpp`, run with `lppc E08_GutMicrobiome.lpp` and `lpps lpp_out/sim_generated -t 518400 -i 3600`.

| | 0 h | 24 h | 48 h | 60 h | 72 h | 96 h | 108 h | 120 h | 144 h |
|---|---|---|---|---|---|---|---|---|---|
| *Bacteroides* cells | 1e+09 | 8e+09 | 6.4e+10 | 6.4e+10 | 6.4e+10 | 6.4e+10 | 1.28e+11 | 5.12e+11 | 4.1e+12 |
| butyrate producers | 1e+09 | 1e+09 | 2e+09 | 2e+09 | 2e+09 | 4e+09 | 1.6e+10 | 5.12e+11 | 4.1e+12 |
| acetate | 0 | 0.10 mM | 0.85 mM | 20.52 uM | 10.56 uM | 10.65 uM | 2.40 mM | 1.60 mM | 1.26 mM |
| butyrate | 0 | 0.94 uM | 11.49 uM | 1.35 uM | 0.29 uM | 0.35 uM | 0.19 mM | 5.65 mM | 57.69 mM |
| antibiotic | 0 | 0 | 10.00 uM | 10.00 uM | 10.00 uM | 0 | 1.11 nM | 1.11 nM | 1.11 nM |

Table S1.23. What the run of Listing S1.25 printed.

The antibiotic holds *Bacteroides* for two days, acetate falls 81-fold and butyrate 40-fold, because the butyrate producer lives on *Bacteroides*' acetate. After the course *Bacteroides* regrows, acetate returns, and the butyrate producer, which had stalled, multiplies on it and catches up with *Bacteroides* by 120 h. With these constants butyrate then climbs to 58 mM, more than a colon holds; a model meant to predict would take its rates from measurements.

#### S1.35 Level 0, an ecosystem: algae and weekly runoff

An ecosystem joins organisms and their surroundings. A 1 $m^3$ mesocosm of lake water on the planet gets phosphate back to 0.5 uM after each week; algae take it up, grow faster the more they hold, and divide when their volume has doubled, so the mesocosm's phosphate falls faster the more algae there are.

```
// Level 0, an ecosystem. A 1 m3 mesocosm of lake water on a planet: once a week, runoff
    restores its
// phosphate to 0.5 uM. Algae take phosphate up and grow faster the more they hold (ks),
    dividing when their
// volume has doubled. Their uptake grows with their number and size, so the bloom exhausts
    the phosphate,
// stalls, and resumes after the next runoff. Illustrative constants.
cell Alga
{
   shape = round
   dimension = (5 um, 5 um, 5 um)
   reaction Uptake(out.Phosphate -> P, k = 0.05)
   reaction Assimilation(P ->, k = 0.05)
   reaction CellGrowth(-> length, v = 0.0002 nm, ks = [P, 0.05 uM, 2])
   division Divide(length >= 6.3 um)
}

planet Earth
{
```

```
   compartment Mesocosm
   {
      dimension = (1 m, 1 m, 1 m)                // 1,000 L of lake water
      Phosphate = 0.5 uM
      Phosphate[168 h] = 0.5 uM                  // runoff after each week
      Phosphate[336 h] = 0.5 uM
      Phosphate[504 h] = 0.5 uM
      Phosphate[672 h] = 0.5 uM
      Alga = 1000000000
   } = 1
}

Earth
```

Listing S1.26. `E09_Lake.lpp`, run with `lppc E09_Lake.lpp` and `lpps lpp_out/sim_generated -t 2592000 -i 21600`.

| | **phosphate** | **algal cells** |
|---|---|---|
| day 0 | 0.50 uM | 1e+09 |
| day 6 | 0.46 uM | 1.28e+11 |
| day 9 | 0.27 uM | 1.02e+12 |
| day 11 | 91.99 nM | 2.05e+12 |
| day 13 | 27.22 nM | 2.05e+12 |
| day 14.5 | 0.34 uM | 2.05e+12 |
| day 16 | 72.78 nM | 2.05e+12 |
| day 18 | 7.95 nM | 2.05e+12 |
| day 21.5 | 0.25 uM | 4.1e+12 |
| day 24 | 4.17 nM | 4.1e+12 |
| day 28.5 | 0.19 uM | 4.1e+12 |
| day 30 | 6.97 nM | 4.1e+12 |

Table S1.24. What the run of Listing S1.26 printed.

Each runoff is used up faster than the one before, as the population that takes it up has grown: the phosphate first falls below 0.1 uM 11 days into the run, and 1.75, 1.25 and 1 day after the runoffs of days 14, 21 and 28.

#### S1.36 Levels 6 to 1: meropenem therapy from molecule to patient

Four levels run together. The patient receives meropenem every 8 h and clears it by the kidneys; the lung exchanges it with the blood, which holds 4 L, the patient's 5 L less the 1 L lung (Supplementary Note 1, Section S1.2.1); the drug crosses into each bacterium and binds penicillin-binding protein (PBP), and a bacterium divides only while at least half of its PBP is free. Both strains share the drug-target pathway; the resistant one also carries OXA-23.

```
// Levels 6 to 1 in one program. Meropenem therapy for an A. baumannii lung infection. The
    drug is dosed
// into the blood every 8 h and cleared by the kidneys (organism), perfuses the lung (organ),
    crosses
// into each bacterium (cell) and binds penicillin-binding protein, PBP (molecular). A
    bacterium divides
// only while at least half of its PBP is free; PBP and OXA-23 are made as fast as growth
    dilutes them
// (volume_invariant). The resistant strain also carries the carbapenemase OXA-23, which
    hydrolyses the
// drug inside the cell. Illustrative constants.
pathway DrugTarget
{
   reaction Entry(out.Meropenem -> Meropenem, k = 0.005)
   reaction Exit(Meropenem -> out.Meropenem, k = 0.005)
   reaction Binding(PBP + Meropenem -> PBP~Meropenem, k = 1e4, kr = 5e-3)
```

```
}

bacterium Susceptible
{
   shape = rod
   dimension = (1.5 um, 1 um, 1 um)
   DrugTarget
   PBP = 1 uM
   PBP.volume_invariant
   PBP~Meropenem.volume_invariant
   growth Elongation(length, v = 0.25 nm)
   division Divide(length >= 3 um && PBP >= 0.5 uM)
}

bacterium Resistant
{
   shape = rod
   dimension = (1.5 um, 1 um, 1 um)
   DrugTarget
   PBP = 1 uM
   PBP.volume_invariant
   PBP~Meropenem.volume_invariant
   protein OXA23(Meropenem -> HydrolysedMeropenem, k = 50, km = [Meropenem, 20 uM])
   OXA23 = 1 uM
   OXA23.volume_invariant
   growth Elongation(length, v = 0.25 nm)
   division Divide(length >= 3 um && PBP >= 0.5 uM)
}

organ Lung
{
   dimension = (10 cm, 10 cm, 10 cm)             // 1 L
   reaction Perfusion(out.Meropenem -> Meropenem, k = 0.05)
   reaction Return(Meropenem -> out.Meropenem, k = 0.05)
   Susceptible = 10000
   Resistant = 10000
}

organism Patient
{
   dimension = (17.1 cm, 17.1 cm, 17.1 cm)       // 5 L; less the lung, 4 L of blood
   Meropenem = 0 uM
   Meropenem[0::8 h] = 100 uM                    // a dose every 8 h
   reaction RenalClearance(Meropenem ->, k = 1.9e-4)   // half-life about 1 h
   Lung
}

Patient
```

Listing S1.27. `E10_Therapy.lpp`, run with `lppc E10_Therapy.lpp` and `lpps lpp_out/sim_generated -t 86400 -i 900`.

| | 0 h | 1 h | 4 h | 8 h | 9 h | 12 h | 16 h | 20 h | 24 h |
|---|---|---|---|---|---|---|---|---|---|
| blood meropenem | 100.00 uM | 46.24 uM | 8.96 uM | 99.99 uM | 46.36 uM | 8.99 uM | 99.99 uM | 8.99 uM | 99.99 uM |
| inside susceptible | 0 | 46.81 uM | 9.18 uM | 1.04 uM | 47.70 uM | 9.26 uM | 1.05 uM | 9.27 uM | 1.05 uM |
| inside resistant | 0 | 93.03 nM | 17.97 nM | 1.57 nM | 93.26 nM | 18.01 nM | 1.76 nM | 18.01 nM | 4.03 nM |
| free PBP, susceptible | 1.00 uM | 10.53 nM | 51.42 nM | 0.32 uM | 10.34 nM | 51.00 nM | 0.32 uM | 50.93 nM | 0.32 uM |
| free PBP, resistant | 1.00 uM | 0.84 uM | 0.96 uM | 1.00 uM | 0.84 uM | 0.97 uM | 1.00 uM | 0.96 uM | 1.00 uM |

| | 0 h | 1 h | 4 h | 8 h | 9 h | 12 h | 16 h | 20 h | 24 h |
|---|---|---|---|---|---|---|---|---|---|
| susceptible cells | 10000 | 10000 | 10000 | 10000 | 10000 | 10000 | 10000 | 10000 | 10000 |
| resistant cells | 10000 | 10000 | 40000 | 160000 | 320000 | 1280000 | 5120000 | 20480000 | 163840000 |
| susceptible length (m) | 1.5e-06 | 2.4e-06 | 5.1e-06 | 8.7e-06 | 9.6e-06 | 1.23e-05 | 1.59e-05 | 1.95e-05 | 2.31e-05 |

Table S1.25. What the run of Listing S1.27 printed. Each dose is applied at 0, 8, 16 and 24 h, before the state at that time is printed, so those columns show it in the blood.

OXA-23 keeps the drug inside the resistant cell about 500 times below the drug inside the susceptible cell, so its PBP stays free and it divides about every 100 min, growing 16,000-fold in a day. The susceptible strain does not divide at all; it lengthens to about 23 um, forming the filaments that beta-lactams cause.
