## Supplementary File 1 for "L++: A Language for Programming Life": README.md

# Supplementary File 1: the ten example programs of the L++ paper, with the L++ compiler and simulator

L++: A Language for Programming Life. Donghoon M. Lee, Chanhee Park, Ronnin Padilla and Daehwan Kim.

- `programs/`: the ten L++ programs of Table 4, E01 (an enzyme in a tube) to E10 (meropenem therapy from molecule
  to patient). Each is a single file with no import from the model library; the constants are illustrative.
- `run_examples.sh`: compiles each program with `lppc` and runs it with `lpps` for the simulated time and output
  interval used in the paper (E07 with `-r -8`, which caps its resolution level at -8: the city steps every 256 s and
  the hospital every 4,096 s).
- `logs/`: what `lpps` printed for each run of the paper, with `lppc` and `lpps` 1.0.0, the build of 13 November
  2026 (`VERSION`), on Linux (aarch64). All ten runs ended with 0 negative events. For E02, E07 and E10, `lpps` also
  printed to standard error that the run required a finer resolution level than its cap (levels 10, 55 and 8); rerun
  at levels 10 and 8, E02 printed the same values at 60 s and E10 the same cell counts and the same lengths of the
  susceptible cells.
- `scripts/make_fig7.py`: reads the logs with `scripts/lppslog.py`, draws Figure 6 of the paper (numbered 7, 8 or 9
  in earlier drafts) and prints the numbers it computes for Table 4: the half-times of E01, of the dense villus of E04
  and of E05, the E02 ratio, the E03 cell count, the E06 troughs, the E07 peaks, the E08 antibiotic window and acetate
  fall, and the E10 growth and cell length. It does not print the E03 reporter range, the sparse villus of E04, the
  E08 butyrate fall, the E10 drug ratio or a number for E09. Needs Python 3 and Matplotlib:
  `python3 scripts/make_fig7.py logs fig6.png`.
- `package/lpp-1.0.0-linux-arm64.tar.xz`: `lppc` and `lpps` 1.0.0 for Linux on 64-bit ARM (aarch64), the build of
  23 November 2026, with the ten programs. `package/README.md` is the package's README (requirements, installation,
  a first run), and `package/SHA256SUMS` holds the archive's checksum. Supplementary Note 1 lists where this build
  differs from the build that the note documents. The package's copies of E05 and E10 keep an older comment that
  calls the patient's 5 L box blood; `programs/` gives the blood volume, and the comments do not change the runs.

## Reproducing the runs

On Linux (aarch64) with glibc 2.34 or newer, the C++ runtime of GCC 12 or newer and a C++20 compiler:

```bash
tar -xJf package/lpp-1.0.0-linux-arm64.tar.xz
export PATH="$PWD/lpp-1.0.0-linux-arm64/bin:$PATH"
./run_examples.sh
python3 scripts/make_fig7.py logs_new fig6.png
```

The ten runs take about two minutes. On a Debian 12 machine with no other L++ software, the package gave logs
identical byte for byte to those in `logs/`, compiling the models with g++ 12.2 and again with clang 16, so
`make_fig7.py` prints the same numbers from both folders.

The compound-database notice that `lpps` prints when no Life Code folder is given (PubChem files not found) does not
affect these programs, which use no compound data.
