## Supplementary File 1 for "L++: A Language for Programming Life": lppslog.py

```
"""Read the text log that lpps writes: one block per compartment and output time."""
import re


def parse(path):
    """Return {(compartment, time): {"values": {name: text}, "instances": int or None}}."""
    blocks, comp, key = {}, None, None
    for line in open(path, encoding="utf-8"):
        line = line.rstrip("\n")
        if not line:
            continue
        if line.startswith("Time:"):
            key = (comp, float(line.split()[1]))
            blocks.setdefault(key, {"values": {}, "instances": None})
            continue
        if line.startswith("Number of instances:"):
            if key:
                blocks[key]["instances"] = int(float(line.split(":")[1].split()[0]))
            continue
        parts = line.split("\t")
        if len(parts) >= 3 and parts[0].strip().isdigit() and key:
            blocks[key]["values"][parts[1]] = parts[2].split(" (")[0]
            continue
        if not line.startswith("\t") and "\t" not in line:
            comp = line.strip()
    return blocks


def value(blocks, comp, t, name):
    """The printed value of name at time t, the count alone for a count species, '0' when absent."""
    b = blocks.get((comp, t))
    if b is None:
        raise KeyError((comp, t))
    v = b["values"].get(name)
    if v is None:
        return "0"
    return v.split(",")[0] if "," in v else v
```
