## Supplementary File 1 for "L++: A Language for Programming Life": make_fig7.py

```
#!/usr/bin/env python3
# Figure 7 of the L++ paper: the ten example programs of the Supplementary Information, one panel each, drawn from
# what lpps printed when each was compiled with lppc and run with lpps 1.0.0 (the build of 13 November 2026; the runs
# of examples10/run_fine.sh, logs in examples10/out_fine/). It also prints the numbers Table 1 quotes, read from the
# same logs, so the table and the figure can be checked against each other.
# Usage: python3 make_fig7.py <logs folder> <out.png> [<out.pdf>]
import os
import re
import sys

import matplotlib
matplotlib.use("Agg")
import matplotlib.pyplot as plt  # noqa: E402

sys.path.insert(0, os.path.dirname(os.path.abspath(__file__)))
import lppslog  # noqa: E402

logs, out_png = sys.argv[1], sys.argv[2]
out_pdf = sys.argv[3] if len(sys.argv) > 3 else None

# reference palette (dataviz skill, light mode): categorical slots 1 and 2, ink and recessive greys
BLUE, ORANGE = "#2a78d6", "#eb6834"
INK, INK2, MUTED, GRID, BAND = "#0b0b0b", "#52514e", "#898781", "#e7e6e1", "#f1efe8"
UNIT = {"M": 1.0, "mM": 1e-3, "uM": 1e-6, "nM": 1e-9, "pM": 1e-12, "fM": 1e-15}
H, D = 3600.0, 86400.0


def num(text, unit=None):
    """A printed value as a number: a count, or a concentration in the given unit ('1, 0.0 nM' is the count 1)."""
    text = text.split(",")[0].strip() if "," in text else text.strip()
    m = re.match(r"^([-+0-9.eE]+)\s*([a-zA-Z]*)$", text)
    if not m:
        raise ValueError(text)
    v, u = float(m.group(1)), m.group(2)
    if unit is None or not u:
        return v
    return v * UNIT[u] / UNIT[unit]


def series(b, comp, name, unit=None):
    ts = sorted(t for (c, t) in b if c == comp)
    xs, ys = [], []
    for t in ts:
        if name == "#":
            n = b[(comp, t)]["instances"]
            if n is None:
                continue
            xs.append(t); ys.append(float(n))
        else:
            v = b[(comp, t)]["values"].get(name)
            xs.append(t); ys.append(0.0 if v is None else num(v, unit))
    return xs, ys


def cross(xs, ys, level):
    """First time a falling series reaches level, by linear interpolation."""
    for i in range(1, len(xs)):
        if ys[i - 1] >= level > ys[i] or ys[i - 1] > level >= ys[i]:
            f = (ys[i - 1] - level) / (ys[i - 1] - ys[i])
            return xs[i - 1] + f * (xs[i] - xs[i - 1])
    return None


B = {n: lppslog.parse(os.path.join(logs, n + ".log")) for n in (
    "E01_Carbapenemase", "E02_Glycolysis", "E03_ReporterCell", "E04_Villus", "E05_Liver", "E06_OralDose",
    "E07_Outbreak", "E08_GutMicrobiome", "E09_Lake", "E10_Therapy")}

plt.rcParams.update({
    "font.family": "DejaVu Sans", "font.size": 7, "axes.titlesize": 7.5, "axes.labelsize": 7,
    "xtick.labelsize": 6.5, "ytick.labelsize": 6.5, "axes.edgecolor": MUTED, "axes.labelcolor": INK2,
    "xtick.color": INK2, "ytick.color": INK2, "axes.linewidth": 0.6, "xtick.major.width": 0.6,
    "ytick.major.width": 0.6, "xtick.major.size": 2.5, "ytick.major.size": 2.5, "legend.fontsize": 6.5,
    "legend.frameon": False, "lines.linewidth": 1.4, "svg.fonttype": "none", "pdf.fonttype": 42})

fig, axes = plt.subplots(5, 2, figsize=(6.9, 8.6))
axes = axes.ravel()
check = []


def style(ax, letter, title, xlabel, ylabel, logy=False):
    ax.set_title(title, loc="left", color=INK, pad=4)
    ax.text(-0.16, 1.06, letter, transform=ax.transAxes, fontsize=9, fontweight="bold", color=INK, va="bottom")
    ax.set_xlabel(xlabel); ax.set_ylabel(ylabel)
    if logy:
        ax.set_yscale("log")
    ax.grid(axis="y", color=GRID, linewidth=0.5); ax.set_axisbelow(True)
    for s in ("top", "right"):
        ax.spines[s].set_visible(False)


def two(ax, a, b, la, lb, where="best"):
    ax.plot(*a, color=BLUE, label=la); ax.plot(*b, color=ORANGE, label=lb)
    ax.legend(loc=where, handlelength=1.4, borderaxespad=0.2, labelcolor=INK2)


# A  E01: an enzyme in a tube
b = B["E01_Carbapenemase"]
x, y = series(b, "global.Tube", "Imipenem", "uM"); x2, y2 = series(b, "global.Tube", "HydrolysedImipenem", "uM")
ax = axes[0]
two(ax, ([t / 60 for t in x], y), ([t / 60 for t in x2], y2), "imipenem", "hydrolysed", "center right")
th = cross(x, y, y[0] / 2)
ax.axvline(th / 60, color=MUTED, linewidth=0.6, linestyle=(0, (2, 2)))
ax.text(th / 60 + 1, 92, "half gone at {:,.0f} s".format(th), color=INK2, fontsize=6.5)
style(ax, "A", "Enzyme in a tube (level 6, molecule)", "time (min)", "concentration (µM)")
check.append(("E01 imipenem half-time (s)", round(th)))

# B  E02: upper glycolysis in two cells
b = B["E02_Glycolysis"]
ax = axes[1]
two(ax, series(b, "global.Working", "DHAP", "mM"), series(b, "global.Resting", "DHAP", "mM"),
    "working cell", "resting cell", "upper left")
style(ax, "B", "Upper glycolysis, two cells (level 5, pathway)", "time (s)", "DHAP (mM)")
w = series(b, "global.Working", "DHAP", "mM")[1][-1]; r = series(b, "global.Resting", "DHAP", "mM")[1][-1]
check.append(("E02 DHAP working/resting at 60 s", round(w / r, 1)))

# C  E03: a reporter cell that grows and divides
b = B["E03_ReporterCell"]
x, y = series(b, "global.petridish", "Ecoli")
ax = axes[2]
ax.step([t / 60 for t in x], y, where="post", color=BLUE)
ax.set_yscale("log", base=2); ax.set_yticks([1, 2, 4, 8, 16]); ax.set_yticklabels(["1", "2", "4", "8", "16"])
style(ax, "C", "Reporter cell that grows and divides (level 4, cell)", "time (min)", "cells in the dish")
check.append(("E03 cells at 5,000 s", int(y[-1])))

# D  E04: glucose uptake by a villus, 100 or 10,000 cells
b = B["E04_Villus"]
ax = axes[3]
xs, ys = series(b, "global.SparseVillus", "Glucose", "mM"); xd, yd = series(b, "global.DenseVillus", "Glucose", "mM")
two(ax, (xs, ys), (xd, yd), "100 cells", "10,000 cells", "center right")
style(ax, "D", "Glucose uptake by a villus (level 3, tissue)", "time (s)", "lumen glucose (mM)")
check.append(("E04 dense half-time (s)", round(cross(xd, yd, yd[0] / 2))))

# E  E05: hepatic clearance
b = B["E05_Liver"]
x, y = series(b, "global.Patient", "Drug", "uM")
ax = axes[4]
ax.plot([t / H for t in x], y, color=BLUE)
style(ax, "E", "Hepatic clearance of a drug (level 2, organ)", "time (h)", "drug in blood (µM)")
ax.set_ylim(0, 1.05)
# half-life after the first hour, from the slope of log concentration between 1 and 4 h
import math  # noqa: E402
i1 = min(range(len(x)), key=lambda i: abs(x[i] - H)); i4 = len(x) - 1
k = (math.log(y[i1]) - math.log(y[i4])) / (x[i4] - x[i1])
check.append(("E05 half-life after 1 h (h)", round(math.log(2) / k / H, 1)))

# F  E06: a daily tablet
b = B["E06_OralDose"]
x, y = series(b, "global.Human.Blood", "Drug", "uM")
ax = axes[5]
ax.plot([t / D for t in x], y, color=BLUE, linewidth=1.1)
style(ax, "F", "A daily tablet (level 1, organism)", "time (days)", "drug in blood (µM)")
troughs = []
for d in range(1, 5):
    t = d * D + 7.9 * H
    i = min(range(len(x)), key=lambda j: abs(x[j] - t)); troughs.append(round(y[i], 2))
check.append(("E06 morning troughs, days 2-5 (uM)", troughs))

# G  E07: an outbreak in a city with a hospital
b = B["E07_Outbreak"]
xi, yi = series(b, "global.Metropolis", "I"); xh, yh = series(b, "global.Metropolis.Hospital", "I")
ax = axes[6]
two(ax, ([t / D for t in xi], yi), ([t / D for t in xh], yh), "infected in the city", "in hospital", "upper right")
style(ax, "G", "An outbreak in a city (level 0, epidemiology)", "time (days)", "people")
ax.yaxis.set_major_formatter(matplotlib.ticker.FuncFormatter(lambda v, p: "{:,.0f}".format(v)))
pi = max(range(len(yi)), key=lambda i: yi[i]); ph = max(range(len(yh)), key=lambda i: yh[i])
check.append(("E07 infection peak (day, people)", (round(xi[pi] / D), int(yi[pi]))))
check.append(("E07 hospital peak (day, people)", (round(xh[ph] / D), int(yh[ph]))))

# H  E08: gut microbiome and an antibiotic course
b = B["E08_GutMicrobiome"]
xa, ya = series(b, "global.Colon", "Antibiotic", "uM")
on = [t for t, v in zip(xa, ya) if v > 1.0]
ax = axes[7]
if on:
    ax.axvspan(on[0] / H, on[-1] / H, color=BAND, linewidth=0)
    ax.text((on[0] + on[-1]) / 2 / H, 3e12, "antibiotic", color=INK2, fontsize=6.5, ha="center")
xb, yb = series(b, "global.Colon.Bacteroides", "#"); xp, yp = series(b, "global.Colon.ButyrateProducer", "#")
two(ax, ([t / H for t in xb], yb), ([t / H for t in xp], yp), "Bacteroides", "butyrate producer", "upper left")
ax.get_legend().get_texts()[0].set_fontstyle("italic")
style(ax, "H", "Gut microbiome and an antibiotic course (level 0)", "time (h)", "cells", logy=True)
ax.set_ylim(5e8, 2e13)
check.append(("E08 antibiotic window (h)", (round(on[0] / H), round(on[-1] / H)) if on else None))
xac, yac = series(b, "global.Colon", "Acetate", "uM")
pre = max(v for t, v in zip(xac, yac) if t <= on[0]); low = min(v for t, v in zip(xac, yac) if on[0] <= t <= on[-1])
check.append(("E08 acetate fall during the course (fold)", round(pre / low)))

# I  E09: algae in a lake mesocosm with weekly phosphate runoff
b = B["E09_Lake"]
x, y = series(b, "global.Earth.Mesocosm", "Phosphate", "uM")
ax = axes[8]
ax.plot([t / D for t in x], y, color=BLUE, linewidth=1.1)
style(ax, "I", "A lake mesocosm with weekly runoff (level 0)", "time (days)", "phosphate (µM)")

# J  E10: meropenem therapy, resistant and susceptible strains
b = B["E10_Therapy"]
xr, yr = series(b, "global.Patient.Lung", "Resistant"); xs_, ys_ = series(b, "global.Patient.Lung", "Susceptible")
ax = axes[9]
two(ax, ([t / H for t in xr], yr), ([t / H for t in xs_], ys_), "OXA-23 strain", "susceptible strain", "upper left")
style(ax, "J", "Meropenem therapy (levels 6 to 1)", "time (h)", "cells", logy=True)
check.append(("E10 resistant fold growth in 24 h", round(yr[-1] / yr[0])))
xl, yl = series(b, "global.Patient.Lung.Susceptible", "length")
check.append(("E10 susceptible length at 24 h (um)", round(yl[-1] * 1e6, 1)))

fig.tight_layout(h_pad=1.6, w_pad=2.2)
fig.savefig(out_png, dpi=300, facecolor="white")
if out_pdf:
    fig.savefig(out_pdf, facecolor="white")
for k, v in check:
    print("%-44s %s" % (k, v))
print("written", out_png)
```
